# Complete mitogenomes provide new clues about the origin of massive mitochondrial replacement in Scandinavian house mice

**DOI:** 10.64898/2026.12.23.776361

**Authors:** Jamie C Winternitz, Carole M Smadja, Pierre Boursot, Kristian K Ullrich, Emilie Hardouin, Guila Ganem

## Abstract

The expansion of house mice across Eurasia brought divergent subspecies into secondary contact, creating opportunities for genetic exchange and the replacement of entire mitochondrial lineages. Yet the timing of maternal lineage diversification and the evolutionary processes underlying mitochondrial replacement remain poorly understood. We analyzed 127 complete mitogenomes (88 *Mus musculus domesticus*, Mmd, and 39 *M. m. musculus*, Mmm) from across Eurasia and partial mitochondrial sequences from 43 mice from the Jutland hybrid zone, combining phylogenetic, demographic and selection analyses with nuclear ancestry estimates and ancient DNA comparisons. We resolved 11 Mmd maternal haplogroups and found that lineage diversification often preceded demographic expansion by several thousand years. Comparisons between ancient British and contemporary sequences provided modest but consistent support for a mitochondrial substitution rate of 0.23 over 0.11 substitutions/site/Myr. Under the faster rate, demographic expansions of individual haplogroups coincided with distinct historical periods, from the Neolithic to the early Middle Ages. All 43 Jutland mice carried Mmd mitochondria, comprising three maternal sublineages with contrasting demographic histories and associations with nuclear ancestry. The Jutland D1 lineage, predominantly associated with Mmm nuclear ancestry, coalesced during the Iron Age and showed evidence of demographic expansion during the Viking Age and early Middle Ages. These findings favor historical mitochondrial introgression followed by regional expansion and are consistent with the colonization of Scandinavia by admixed founding females. Furthermore, we identified an amino acid substitution characteristic of D1 in ND4, a core subunit of mitochondrial respiratory complex I, as a candidate for episodic positive selection. Our findings refine house mouse phylogeography and provide a foundation for future investigations into the evolutionary processes underlying mitochondrial replacement in wild populations.

## Introduction

The geographic distribution of genetic diversity is shaped by population divergence, range expansion and secondary contact. The European house mouse provides a well-studied system for investigating these processes. The house mouse hybrid zone extends from the Black Sea to the Baltic Sea and forms a narrow region of secondary contact, approximately 20-40 km wide, between two subspecies, *Mus musculus musculus* (hereafter Mmm) and *M. m. domesticus* (hereafter Mmd) (Baird & Macholán 2012). These subspecies diverged from a common ancestor in the Himalayan foothills approximately 500,000 years ago (Geraldes *et al*. 2008) and colonized Europe along different routes, with Mmm expanding north of the Black Sea and Mmd along the Mediterranean basin (Baird & Macholán 2012; Phifer-Rixey & Nachman 2015). Archaeological evidence places the arrival of Mmm in southeastern Europe approximately 6,500 years ago and that of Mmd in the Aegean approximately 4,000 years ago (Cucchi *et al*. 2020). The subsequent northward expansion of both subspecies suggests that secondary contact occurred more recently in northern than in southern Europe (Baird & Macholán 2012).

The maternal inheritance, high substitution rate and lack of recombination of mitochondrial DNA make it particularly useful for tracing lineages across geographic regions. Its smaller effective population size relative to the nuclear genome also makes it sensitive to founder events and genetic drift during range expansion. Much of what we know about the colonization history of European house mice comes from studies of mitochondrial DNA, particularly those investigating the association between Mmd dispersal and human settlement and migration (Bonhomme *et al*. 2011; García-Rodríguez *et al*. 2018; Jones *et al*. 2013; Jones *et al*. 2012; Searle *et al*. 2009). These studies have identified geographically structured maternal haplogroups and linked some to specific historical population movements. Most haplogroups were originally defined using relatively short sequences of the mitochondrial control region (D-loop) or cytochome B (CytB), leaving several aspects of their evolutionary history unresolved. When did these maternal lineages diversify, when did they undergo demographic expansion, and how did secondary contact between subspecies alter their geographic distributions?

The complete replacement of Mmm mitochondria by those of Mmd in northern Europe is a particularly striking outcome of secondary contact. Mice from Denmark and Sweden carry Mmd mitochondria despite having predominantly Mmm nuclear ancestry (Ferris *et al*. 1983; Gyllensten & Wilson 1987; Vanlerberghe *et al*. 1988). Several hypotheses have been proposed to explain this pattern. One suggests that Scandinavia was colonized by a small number of admixed females carrying Mmd mitochondria during the spread of farming from northern Germany into Sweden approximately 4,000 years ago (Gyllensten & Wilson 1987; Prager *et al*. 1993). A second hypothesis proposes that Mmd arrived aboard Viking ships approximately 1,000-1,200 years ago and subsequently replaced native Mmm mitochondrial lineages through introgression (Jones *et al*. 2012; Jones *et al*. 2010; Searle *et al*. 2009). A third hypothesis proposes that Mmd colonized northern Europe approximately 4,000 years ago, shortly before the onset of the Nordic Bronze Age. Expanding Mmm populations later displaced Mmd, but Mmd mitochondria persisted through demographic swamping and female philopatry (Macholán *et al*. 2024).

Whether mitochondrial replacement was driven primarily by genetic drift during population bottlenecks, demographic swamping, or adaptive sweeps remains unclear. The role of mitochondria in energy metabolism and thermoregulation raises the possibility that particular mitochondrial variants confer a selective advantage under colder climatic conditions (Balloux *et al*. 2009; Camus *et al*. 2017; Farrand *et al*. 2025; Mishmar *et al*. 2003; Silva *et al*. 2014). Resolving the ancestry, demographic history and protein-coding variation of these maternal lineages may help explain the establishment and persistence of Mmd mitochondria in northern Mmm populations.

The increasing availability of whole-genome (WGS) and whole-exome sequencing (WES) data offers an opportunity to revisit these questions. Although generated primarily to investigate nuclear genetic variation, these datasets can also be mined for mitochondrial reads to reconstruct complete or partial mitogenomes. The greater sequence information provided by complete mitogenomes improves phylogenetic resolution and molecular dating and allows more comprehensive tests of selection across mitochondrial protein-coding genes. Complete mitogenomes also provide a common reference for integrating previously published control-region sequences, ancient DNA and partial mitochondrial sequences that differ in their genomic coverage. Importantly, the accompanying nuclear sequence data allow mitochondrial ancestry to be examined in the context of nuclear ancestry, providing a means of identifying introgression and investigating discordance between the two genomes (Malukiewicz *et al*. 2021).

Here, we use mitochondrial sequences recovered from WGS and WES data, together with previously published mitochondrial sequences, to investigate how range expansion and secondary contact shaped the mitochondrial phylogeography of European house mice. First, we resolve the phylogenetic relationships among Mmd and Mmm maternal lineages and reconstruct their histories of diversification and demographic expansion, using ancient mitochondrial sequences to evaluate alternative substitution rates. Second, we integrate mitochondrial sequences with nuclear ancestry estimates from mice sampled along the Jutland hybrid zone to investigate the historical origins and demographic histories of Mmd maternal lineages in northern Mmm populations. Finally, we examine signatures of selection across mitochondrial protein-coding genes to identify candidate variants that may have contributed to the spread or persistence of introgressed maternal lineages.

## Methods

### Samples

We analyzed 132 publicly available whole-genome sequencing (WGS) datasets from wild house mice and one newly sequenced individual from Cyprus to investigate mitochondrial diversity and phylogeographic relationships across Europe and surrounding regions (Agwamba *et al*. 2025; Davies 2015; Fujiwara *et al*. 2022; Harr *et al*. 2016). Sample accession numbers, geographic sampling locations, and subspecies assignments are provided in Supplementary Table S1. Paired-end sequencing reads were downloaded from the European Nucleotide Archive (ENA) using aria2c (https://github.com/aria2/aria2). Read quality was assessed using FastQC (Andrews 2010) and summarized using MultiQC (Ewels *et al*. 2016).

Previously published house mouse mitochondrial sequences, including 25 complete mitogenomes representing Eurasian mitochondrial diversity (Li *et al*. 2021), were downloaded from NCBI GenBank (García-Rodríguez *et al*. 2021; Jones *et al*. 2011; Jones *et al*. 2012; Jones *et al*. 2010; Li *et al*. 2021; Prager *et al*. 1993; Prager *et al*. 1996; Searle *et al*. 2009) or obtained from supplementary materials (Bonhomme *et al*. 2011). We also obtained eight ancient British house mouse mitochondrial control-region sequences from Bronze and Iron Age archaeological sites (García-Rodríguez *et al*. 2021); GenBank accessions MW459973-MW459980). Accession numbers and associated metadata can be found in Supplementary Materials Table S2. The mitochondrial genome of *Mus spretus* (GenBank accession OW971698.1) was included as an outgroup for phylogenetic analyses.

In addition, we analyzed 100 wild house mice collected from the house mouse hybrid zone in Jutland, Denmark, in 1998 and 2010-2011, as previously described (Ganem *et al*. 2008; Latour *et al*. 2014; Smadja *et al*. 2004). For the 1998 samples, subspecies ancestry was characterized using eight diagnostic allozyme loci, genotyped by protein electrophoresis following standard protocols (Raufaste *et al*. 2005). For the 2010-2011 samples, individuals were genotyped at 21 ancestry-informative transposable-element insertion/deletion markers (18 autosomal, two X-linked, and one Y-linked) with contrasting allele frequencies between the subspecies. Multilocus hybrid indices (HI) were estimated by maximum likelihood using parental allele frequencies from allopatric populations located more than 200 km from the hybrid zone (Latour *et al*. 2014). Hybrid indices ranged from 0 (pure *M. m. domesticus* ancestry) to 1 (pure *M. m. musculus* ancestry). Metadata are provided in Supplementary Materials Table S3. Genomic DNA was extracted using standard proteinase K/phenol-chloroform methods, and whole-exome sequencing (WES) was performed by Azenta/GENEWIZ using the Twist Mouse Exome Panel (37.7 Mb), based on the mm10 mouse reference genome. Sequencing read quality was assessed using FastQC and MultiQC.

### Mitogenome assembly from whole genome sequencing

Mitochondrial genomes were assembled from paired-end WGS reads using GetOrganelle v1.7.7.1 (Jin *et al*. 2020) with the animal_mt database. GetOrganelle recruits organelle-associated reads iteratively before de novo assembly, allowing mitochondrial haplotypes to be recovered without first restricting reads to those mapping to a single subspecies reference. Assemblies were generated using a maximum of 5,000,000 reads (--max-reads 5000000), 10 extension rounds (-R 10), k-mer sizes of 21, 45, 65, 85 and 105 bp, and eight threads. These k-mer sizes and extension settings correspond to those recommended for animal mitochondrial assembly by GetOrganelle.

Because the starting coordinate of a circular assembly is arbitrary, complete mitogenomes were first aligned to the mm10 mitochondrial reference (chrM, 16,299 bp, assembly GCA_000001635.2) using minimap2 (Li 2018). Each assembly was circularly rotated to place its sequence origin at the corresponding mm10 coordinate origin and was subsequently aligned with MAFFT (Katoh *et al*. 2002; Katoh & Standley 2013).

### Mitochondrial sequence reconstruction from whole-exome sequencing

Mitochondrial sequences were reconstructed from whole-exome sequencing (WES) data, which included 13 mitochondrial genes, ND1, ND2, COX1, COX2, ATP8, ATP6, COX3, ND3, ND4L, ND4, ND5, ND6, CYTB, represented in the exome capture panel. Reads were aligned to the mm10 reference genome using BWA-MEM2 (Vasimuddin *et al*. 2019) and deduplicated with sambamba (Tarasov *et al*. 2015), and variants were called using DeepVariant v1.9.0 (Poplin *et al*. 2018) with the WES model. Individual mitochondrial consensus sequences were reconstructed from DeepVariant gVCFs using the mm10 mitochondrial reference sequence (16,299 bp). Reference-confidence blocks required a minimum read depth of 2x, while variant calls required a PASS filter, read depth ≥2x, and genotype quality ≥20. Heterozygous calls, indels, and positions failing these criteria were masked as missing data (N).

For population genetic analyses, we selected the two most complete continuous mitochondrial regions (chrM:2,651-5,890 and chrM:11,109-15,388), totaling 7,520 bp and encompassing portions of multiple mitochondrial protein-coding genes. Following preliminary filtering for sequence completeness, individuals with ≥90% called bases across the combined regions were retained, resulting in a final dataset of 43 Jutland mice.

### Phylogenetic analysis of major lineages

Newly reconstructed and previously published mitochondrial sequences were aligned using MAFFT, with WGS-derived mitogenomes serving as alignment backbones. Sequences shorter than 500 bp were excluded. Three alignments were generated: (i) an expanded alignment containing all retained mitochondrial sequences (N = 355), (ii) a control-region (D-loop) alignment retaining nucleotide positions with sequence data available for at least 90% of samples (848 bp; N = 335), and (iii) an alignment of complete mitogenomes (N = 128).

Maximum-likelihood phylogenies were reconstructed separately for each alignment using IQTREE (Hoang *et al*. 2018; Nguyen *et al*. 2015), with substitution models selected using ModelFinder (-m MFP), 1,000 ultrafast bootstrap (UFboot) replicates (-B 1000) and a maximum of 5,000 iterations (-nm 5000). Trees were rooted using *M. spretus*. Major mitochondrial lineages were identified by visual inspection of strongly supported (>=80% UFboot) monophyletic clades containing sequences with previously defined and named haplogroups of Jones *et al*. (2011). WGS mitogenomes not assigned to these lineages were further evaluated against the numeric haplogroups described by Bonhomme *et al*. (2011), with assignments restricted to phylogenetically supported groupings. Phylogenies were visualized in R using *ape* (Paradis *et al*. 2004), *ggtree* (Yu *et al*. 2017), and ggplot2 (Wickham 2016) with lineage colors following (Jones *et al*. 2011).

### Mitochondrial genetic diversity and neutrality tests

Mitochondrial genetic diversity and departures from neutral demographic expectations were assessed separately for Mmd and Mmm and their assigned mitochondrial lineages to account for potentially distinct demographic histories. Analyses were conducted in R using the packages ape, pegas (Paradis 2010), and strataG (Archer *et al*. 2017). For each group, alignment positions containing missing or ambiguous nucleotides in any individual were excluded. We calculated the number of individuals (N), alignment length (L), number of haplotypes (H), haplotype diversity (Hd), number of segregating sites (S), nucleotide diversity (π), and Watterson’s θ (θW).

Departures from the standard neutral coalescent model were evaluated using Tajima’s D (Tajima 1989), the R2 statistic of (Ramos-Onsins & Rozas 2002), and Fu’s Fs (Fu 1997). R2 and Fu’s Fs were selected because simulation studies have demonstrated their comparatively high power to detect historical population growth under different combinations of sample size and mutation rate (Ramos-Onsins & Rozas 2002). Tajima’s D was included as a widely used complementary neutrality statistic.

Statistical significance for Tajima’s D, Fu’s Fs, and R2 was assessed using 10,000 simulations under a constant-size neutral coalescent model (ape::rcoal), with each simulation matching the observed sample size (N) of the corresponding mitochondrial lineage. Mutations were simulated under an infinite-sites model using a Poisson process parameterized by group-specific Watterson’s θ divided by two (θW/2), because the expected total tree length generated by ape::rcoal is twice the harmonic sum used to estimate θW. All three statistics were recalculated for each simulated dataset. One-sided empirical P-values were calculated as P = (b + 1)/(B + 1), where *b* is the number of simulated values equal to or smaller than the observed statistic and *B* is the total number of simulations (10,000).

### Bayesian mitochondrial phylogenetic dating

We estimated mitochondrial divergence times within *M. m. domesticus* (Mmd, n = 88) and M. m. musculus (Mmm, n = 39) using complete mitochondrial genome sequences (ca. 16,000 bp). Sequences were aligned separately for each subspecies using MAFFT, and Bayesian phylogenetic inference was performed using BEAST v.2.7.7 (Bouckaert *et al*. 2014). For both subspecies, we implemented a GTR+Γ substitution model with four discrete gamma rate categories, a strict molecular clock, and a constant-size coalescent tree prior. To account for uncertainty in short-term mitochondrial substitution rates and assess the sensitivity of divergence time estimates, we conducted separate analyses using fixed molecular clock rates of 0.23 and 0.11 substitutions/site/million years (Myr), following Hardouin and Tautz (2013) and Li *et al*. (2021), respectively. Both rates have been used to estimate recent mitochondrial divergence times in house mice. A lognormal prior was assigned to the coalescent population-size parameter.

For each subspecies and substitution rate, two independent Markov chain Monte Carlo (MCMC) analyses were run for 100 million iterations, sampling parameters and trees every 10,000 iterations. Convergence between independent runs and effective sample sizes (ESS) were assessed in Tracer v.2.7.7 (Rambaut *et al*. 2018). Posterior parameter and tree samples were combined using LogCombiner v.2.7.7 after discarding the first 10% of each chain as burn-in. Maximum clade credibility (MCC) trees were summarized using TreeAnnotator v.2.7.7, applying common ancestor node heights and calculating 95% highest posterior density (HPD) intervals (Bouckaert *et al*. 2019). We estimated the time to the most recent common ancestor (TMRCA) of the sampled mitochondrial lineages within each subspecies and within individual haplogroups, as well as divergence times between singleton lineages and their closest sampled relatives. Node ages were converted to thousands of years ago (kya) and visualized alongside major archaeological and historical periods to contextualize mitochondrial lineage diversification.

### Ancient mitochondrial sequences and clock-rate comparison

To assess which mitochondrial substitution rate is more appropriate for dating maternal lineage diversification and demographic expansion over the past several thousand years, we compared the ancient British mitochondrial control-region sequences with contemporary Mmd sequences. For each ancient specimen, we identified the minimum number of nucleotide differences and exact matches to contemporary sequences across shared callable positions. One specimen (MW459980) was excluded from subsequent analyses due to its short sequence length (74 bp).

To account for potential variation in substitution rates across the mitochondrial genome, we regressed whole-mitogenome pairwise p-distances against control-region p-distances across 88 Mmd mitogenomes, following Li *et al*. (2021), but constrained the regression through the origin because both regions are expected to exhibit zero divergence at zero evolutionary time. We adjusted the two mitochondrial clock rates (0.23 and 0.11 substitutions/site/Myr) using the inverse of the regression slope.

Assuming direct maternal descent between each ancient specimen and its closest contemporary haplotype, we calculated the expected number of substitutions under each clock rate by multiplying the control-region-specific rate by the number of shared callable positions and the age of the ancient specimen. Using the Poisson distribution (dpois in R), we calculated the probability of an exact match to a contemporary haplotype (zero nucleotide differences) and the probability of observing the minimum number of nucleotide differences identified for each ancient specimen. To account for uncertainty in specimen age, we compared relative likelihoods under both clock rates using the midpoint and both limits of the contextual archaeological dating ranges (Potterne: 1200-600 BCE; Battlesbury Bowl: 420-100 BCE).

### Mitochondrial demographic history

Historical changes in mitochondrial effective population size were reconstructed for major mitochondrial lineages of Mmd and Mmm using Bayesian skyline plots (Drummond *et al*. 2005) implemented in BEAST v2.7.7. Analyses were conducted separately for each lineage using mitochondrial sequence alignments and a coalescent Bayesian skyline prior with five population-size groups. Nucleotide substitution was modeled using HKY with gamma-distributed among-site rate heterogeneity (four categories), with nucleotide frequencies, transition/transversion ratio, and gamma shape estimated from the data. A strict molecular clock was applied using a fixed rate of 0.23 substitutions/site/million years, with sensitivity analyses conducted at 0.11 substitutions/site/million years. For each lineage and clock rate, two independent Markov chain Monte Carlo (MCMC) analyses were run for 100 million generations, sampling parameters and trees every 10,000 generations. Convergence and mixing were assessed by comparing independent chains and examining effective sample sizes (ESS > 200) in Tracer. Following removal of 10% burn-in, posterior estimates of mitochondrial effective population size through time were reconstructed with 95% highest posterior density intervals. Skyline reconstructions were interpreted as changes in mitochondrial coalescent effective population size rather than direct estimates of census population size.

### Jutland phylogenetic analyses

To better understand the diversity and relationships among mtDNA found in northern Mmm populations, we created an alignment of 43 Jutland mtDNA sequences of 7,520 bp with the 128 complete WGS mitogenomes and *M. spretus* outgroup (total N = 172) to assign them to haplogroups.

Maximum-likelihood phylogenies were reconstructed using IQ-TREE, with substitution models selected using ModelFinder (-m MFP), 1,000 UFboot replicates (-B 1000) and a maximum of 5,000 iterations (-nm 5000). Trees were rooted using *M. spretus*. Mitochondrial lineages were identified by visual inspection of monophyletic clades containing previously assigned WGS reference sequences. Phylogenies were visualized in R using ape and ggtree. We additionally visualized how the samples’ assigned mtDNA haplogroups and genomic hybrid indexes corresponded to their geographic sampling locations using ggplot2, sf (Pebesma 2018), rnaturalearth (Massicotte & South 2026), and rnaturalearthdata (South *et al*. 2026).

### Jutland coalescent dating and demographic analyses

To estimate the age of the Jutland mitochondrial lineages, we analyzed partial mitochondrial sequences (7,520 bp) from the 43 Jutland individuals together with complete mitogenomes belonging to the same haplogroups. Bayesian coalescent analyses were performed in BEAST 2.7.8 using an HKY substitution model with gamma-distributed rate variation, a strict molecular clock, and a constant-size coalescent prior. We selected a mitochondrial substitution rate of 0.23 substitutions/site/Myr because it was estimated specifically for wild house mice over recent evolutionary timescales (Hardouin & Tautz 2013) and received greater support than the slower rate in our comparisons of ancient and contemporary mitochondrial sequences (see *Ancient mitochondrial sequences and clock-rate comparison*). The MCMC was run for 100 million generations, sampling every 1,000 generations. Convergence and effective sample sizes (ESS) were assessed in Tracer, with the first 10% of samples discarded as burn-in. A maximum clade credibility (MCC) tree was summarized using TreeAnnotator, with median node heights and 95% highest posterior density (HPD) intervals. Divergence times were converted to thousands of years ago (kya). To assess sensitivity to the assumed substitution rate, we repeated the analysis using a slower rate of 0.11 substitutions/site/Myr.

Because neutrality statistics indicated demographic expansion within the Jutland D1 lineage, we additionally fitted an exponential-growth coalescent model to the 28 D1 sequences. The analysis used the same HKY+Γ substitution model, strict molecular clock, and fixed substitution rate of 0.23 substitutions/site/Myr as the constant-size analysis. The MCMC was run for 100 million generations, sampling parameters and trees every 10,000 generations and discarding the first 10% as burn-in. Effective sample sizes exceeded 2,500 for all parameters. Support for expansion was assessed from the posterior distribution of the exponential growth-rate parameter, and the TMRCA of the D1 lineage was estimated from the posterior distribution of tree height. Median estimates and 95% HPD intervals were calculated from the post-burn-in posterior samples.

### Detection of selection in mitochondrial protein-coding genes

To investigate signatures of selection in mitochondrial protein-coding genes, we extracted all 13 protein-coding sequences (CDS) from reference-aligned mitogenomes using the mm10 reference genome and corresponding gene annotations. Sequences were oriented according to their coding strand, and incomplete codons or codons containing ambiguous nucleotides were masked as missing data. Reading frames and the absence of internal stop codons were verified using the vertebrate mitochondrial genetic code (NCBI translation table 2).

We constructed two datasets: a 13-gene alignment comprising 88 Mmd mitochondrial sequences and a five-gene alignment (ND1, ND2, ND5, ND6, and CYTB) comprising 131 sequences, including 43 whole-exome sequencing (WES) samples from the Jutland hybrid zone. The five-gene alignment contained 5,469 nucleotide positions (1,823 codons). Phylogenetic relationships were inferred using IQ-TREE 2, with gene-specific substitution models selected using ModelFinder and branch support assessed using 1,000 ultrafast bootstrap replicates.

Selection was tested separately for each gene using BUSTED, MEME, FEL, and FUBAR implemented in HyPhy (version 2.5.8) (Kosakovsky Pond & Frost 2005; Murrell *et al*. 2013; Murrell *et al*. 2015; Murrell *et al*. 2012; Pond *et al*. 2005). BUSTED tested for gene-wide evidence of episodic diversifying selection, MEME identified individual codons experiencing episodic diversifying selection, and FEL and FUBAR tested for pervasive diversifying or purifying selection at individual codons. Analyses used default model settings, the vertebrate mitochondrial genetic code, and all phylogenetic branches. Gene-wide significance was assessed at P ≤ 0.05 (BUSTED), while candidate codons were identified using recommended P ≤ 0.10 (MEME and FEL) or posterior probability ≥ 0.90 (FUBAR).

Because the initial ND4 analysis showed sensitivity to the inclusion of sample ESP10 which was missing 240 bp, we repeated the analysis after excluding this sequence. A new phylogeny was inferred from the remaining 87 mitochondrial sequences, and all four selection tests were repeated for ND4. Results from this reduced dataset were retained for the final ND4 analysis. Selection results were interpreted cautiously given multiple testing and the shared evolutionary history of mitochondrial genes.

## Results

GetOrganelle recovered complete circular mitochondrial genomes from 103 of 133 WGS individuals (77.4%), comprising 84 *M. m. domesticus* (Mmd), 18 *M. m. musculus* (Mmm), and one individual from Portugal (PRT01) with *M. spretus* mtDNA but Mmd nuclear ancestry. Complete mitogenomes ranged from 16,099 to 16,411 bp. The remaining 30 individuals yielded partial or unresolved assemblies and were excluded from subsequent analyses. Combined with previously published mitogenomes from (Li *et al*. 2021), our dataset comprised 88 Mmd mitogenomes and 39 Mmm mitogenomes (Table S3).

We successfully reconstructed partial mitochondrial sequences from 43 of 100 Jutland WES individuals, including 15 Mmm (hybrid index, HI > 0.8), 18 hybrids (0.2 ≤ HI ≤ 0.8), and 10 Mmd (HI < 0.2) (Table S3). All 43 individuals carried Mmd mitochondrial lineages, regardless of nuclear ancestry. Reconstructed individual sequences ranged from 6,770 to 7,338 bp and covered ND1, ND2, portions of COX1 and ND4, ND5, ND6, and CYTB. Successfully reconstructed samples had an average of 4,651 mitochondrial reads (range: 727-55,235), compared with 456 reads (range: 60-1,084) in the 57 unsuccessful samples. Although read counts overlapped between the two groups, reconstruction success depended not only on the number of mitochondrial reads but also on their distribution across the mitochondrial genome. Unsuccessful samples had greater proportions of missing sequence data despite some having higher read counts than successfully reconstructed samples.

### Mitochondrial lineage diversity and phylogenetic relationships in western Europe

Phylogenetic analysis recovered 11 major *M. m. domesticus* (Mmd) mitochondrial haplogroups, corresponding to those previously described by (Jones *et al*. 2011) and (Bonhomme *et al*. 2011): A, B, C, C1, D, D1, E, F, 5, 7, and 9 (Fig. 1a). Haplogroup identities were established by incorporating previously published mitochondrial sequences of known haplogroup identity into the phylogenetic analyses. To assess the effect of missing sequence data on haplogroup assignments and phylogenetic relationships, we compared trees reconstructed from the full alignment (N = 314) and a reduced alignment retaining only nucleotide positions with sequence data available for at least 90% of samples (848 bp; N = 294; Fig. S1). Haplogroup assignments were broadly consistent across analyses, but the complete mitogenomes provided greater resolution of relationships among haplogroups.

**Figure 1.**
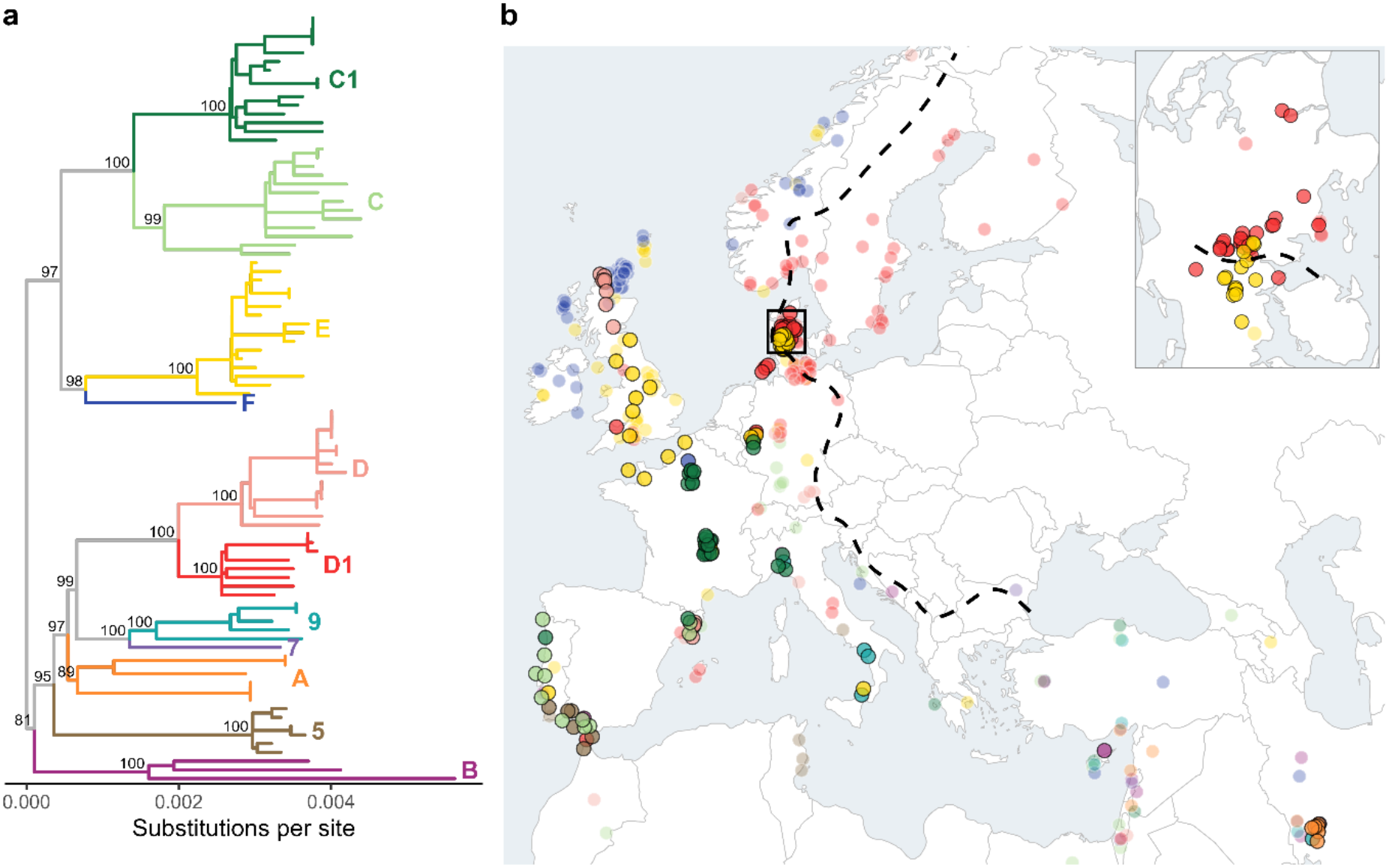
Mitochondrial phylogenetic relationships and geographic distribution of *Mus musculus domesticus* haplogroups across Europe. (a) Maximum-likelihood phylogeny of mitochondrial sequences obtained from whole-genome sequencing (WGS), with branches colored according to mitochondrial haplogroup. Haplogroups are labelled according to previously described mitochondrial lineages, including the major haplogroups A, B, C, C1, D, D1, E and F, and the numerically designated haplogroups 5, 7, and 9. Numbers at selected nodes indicate ultrafast bootstrap support (≥90%). Branch lengths represent substitutions per site. (b) Geographic distribution of mitochondrial haplogroups across Europe, incorporating WGS samples from this study and previously published partial mitochondrial sequences. Solid circles with black outlines represent WGS samples, while semi-transparent circles represent previously published sequences. Colors correspond to the haplogroups shown in panel (a). The inset shows the distribution of haplogroups D1 and E within the Jutland house mouse hybrid zone in Denmark, including additional samples obtained through whole-exome sequencing (WES). Black dashed lines indicate the estimated hybrid zone center (HI = 0.5), inferred from spatial modelling of published and newly generated hybrid indices, with separate models fitted for Europe and Jutland (Table S6). In Scandinavia, *M. m. domesticus* mtDNA haplotypes invaded deeply into *M. m. musculus* territory.

All haplogroups represented by multiple complete mitogenomes were reciprocally monophyletic and strongly supported (ultrafast bootstrap, UFBoot >95%), except A (89%); F and 7 were each represented by a single mitogenome. We retained the previously established nomenclature, with C1 and D1 representing distinct, more diverse sublineages within the broader C and D lineages, respectively. Two principal groups were recovered: one comprising C, C1, E, and F (97% UFBoot), and another comprising A, 5, 7, 9, D, and D1 (95% UFBoot). Within the first group, C and C1 clustered together (100% UFBoot), as did E and F (95%). Within the second, D and D1 formed a strongly supported group (100%), as did haplogroups 7 and 9 (100%). The relationship of haplogroup B to the second group was less strongly supported (81% UFBoot).

The 11 Mmd mitochondrial haplogroups showed distinct but overlapping geographic distributions across Europe and surrounding regions (Fig. 1b). Previously reported haplotypes, their geographic origins and associated references are compiled in Supplementary Table S2. Within the first phylogenetic group, haplogroup B was identified in Cyprus, Spain, and Russia, consistent with previous records from the Mediterranean Basin, Eastern Europe, the Near East, Fertile Crescent, and Asia Minor (Li *et al*. 2021; Prager *et al*. 1993), where it was classified as HG3 (Bonhomme *et al*. 2011). Haplogroup 5 occurred primarily in southern Europe, with additional published records from western Europe and North Africa. Haplogroups A and 7 were recovered from Iran, consistent with their previously reported distributions in the Near East and Fertile Crescent, with haplogroup 7 also documented in Eastern Europe. Haplogroup 9 was found in Iran and southern Italy, extending previous records from the Fertile Crescent, Black Sea coast, and Cyprus.

In contrast, haplogroups D and D1 were particularly widespread in northern and western Europe. D1 was recovered from Wales, western Germany, Helgoland, and Denmark, but also southern Spain, consistent with previous records from the British Isles, central Europe, Scandinavia, and the Near East. Haplogroup D was identified in northern Britain and northeastern Spain, with additional published records from the Mediterranean, northwestern Europe, and Norway.

Within the second major phylogenetic group, haplogroups C and C1 were broadly distributed across southern and western Europe. Haplogroup C occurred in Spain and Portugal, with previous records extending into northwestern Europe, the Mediterranean, Cyprus, Asia Minor, and the Fertile Crescent. Haplogroup C1 was recovered from Spain, Portugal, France, western Germany, and northern Italy, with additional published records from the Near East, Fertile Crescent, Asia Minor, Cyprus, and Greece. Haplogroup E was widespread across Europe, including France, Britain, Portugal, southern Italy, western Germany, and Jutland, consistent with previous records throughout northern, central, and southern Europe. Haplogroup F was recovered from northern France, with previous records from the British Isles, Scandinavia, the Mediterranean, and Asia Minor.

Notably, the mitochondrial haplogroups prevalent in northern Europe do not form a single monophyletic group. Instead, D and D1 cluster separately from E and F, indicating that northern European maternal lineages represent distinct evolutionary branches. Their overlapping distributions across northern and southern Europe, together with records from the Near East, are consistent with a complex phylogeographic history involving multiple maternal lineages rather than a single northern European mitochondrial radiation.

For *M. m. musculus* (Mmm), phylogenetic analysis of 39 complete mitogenomes recovered three previously defined mitochondrial haplogroups (MUS-1a, MUS-1b, and MUS-2; Li et al. 2021) and one unassigned lineage (AFG1; Fig. 2a). MUS-1a was the most common haplogroup (N = 26), forming a well-supported cluster (93% UFBoot) comprising samples from Czechia and Kazakhstan, together with previously published sequences from northern Eurasia (Fig. 2b, Fig. S2). MUS-1b was represented by a single published sequence (LC552923) from Sakhalin Island in the Russian Far East. MUS-2 formed a strongly supported cluster (100% UFBoot), including newly analyzed samples from Kazakhstan and published sequences from Kazakhstan, Russia, and western China.

**Figure 2.**
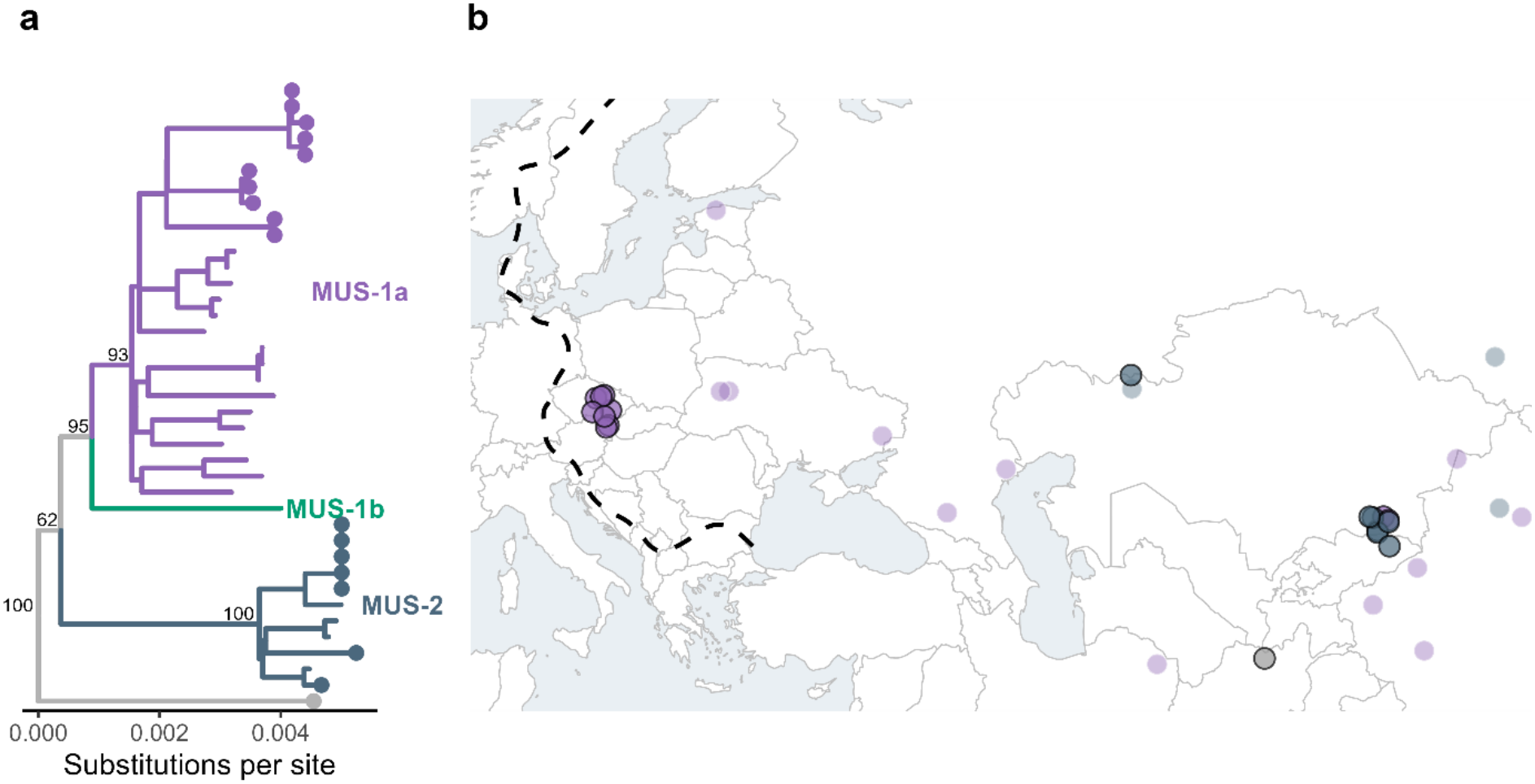
Mitochondrial phylogenetic relationships and geographic distribution of *Mus musculus musculus* haplogroups. (a) Maximum-likelihood phylogeny of mitochondrial sequences from Mmm, showing the two major mitochondrial lineages, MUS-1 (purple) and MUS-2 (blue-grey). MUS-1 includes the previously described M1a and M1b sublineages (Li et al. 2021). Numbers at selected nodes indicate ultrafast bootstrap support (≥90%). The mitochondrial sequence from Afghanistan (AFG1), which could not be assigned to either lineage, is shown in grey. (b) Geographic distribution of mitochondrial lineages across Eurasia. Solid circles with black outlines represent whole-genome sequencing (WGS) samples from this study, while semi-transparent circles represent previously published mitochondrial genome sequences. Geographic points are colored according to their corresponding mitochondrial lineage, matching the phylogeny in panel (a). The black dashed line indicates the approximate hybrid zone center between *M. m. musculus* and *M. m. domesticus* (HI = 0.5), inferred from spatial modelling of published and newly generated hybrid indices (Table S6).

The remaining sequence, AFG1 from Afghanistan, was genetically distinct from all three recognized haplogroups, with mean pairwise genetic distances of 0.71%, 0.77%, and 0.83% from MUS-1a, MUS-1b, and MUS-2, respectively. This divergence suggests that AFG1 may represent an additional, previously unrecognized mitochondrial lineage. All sampled *musculus* haplotypes were only found in samples with musculus nuclear ancestry and to the east of the presumed European house mouse hybrid zone (Fig. 2b).

Having established the phylogenetic relationships and geographic distributions of the major mitochondrial lineages, we next estimated their coalescent times to investigate when these lineages diversified.

### Mitochondrial coalescent times

Bayesian phylogenetic dating was performed using two alternative mitochondrial substitution rates (0.23 and 0.11 substitutions/site/Myr), with estimates based on the higher rate presented in the figures. Analysis of 88 complete *M. m. domesticus* mitochondrial genomes estimated the time to the most recent common ancestor (TMRCA) of the sampled lineages at 17.4 thousand years ago (kya; 95% highest posterior density [HPD]: 15.5-19.5 kya), shortly after the Last Glacial Maximum (Fig. 3).

**Figure 3.**
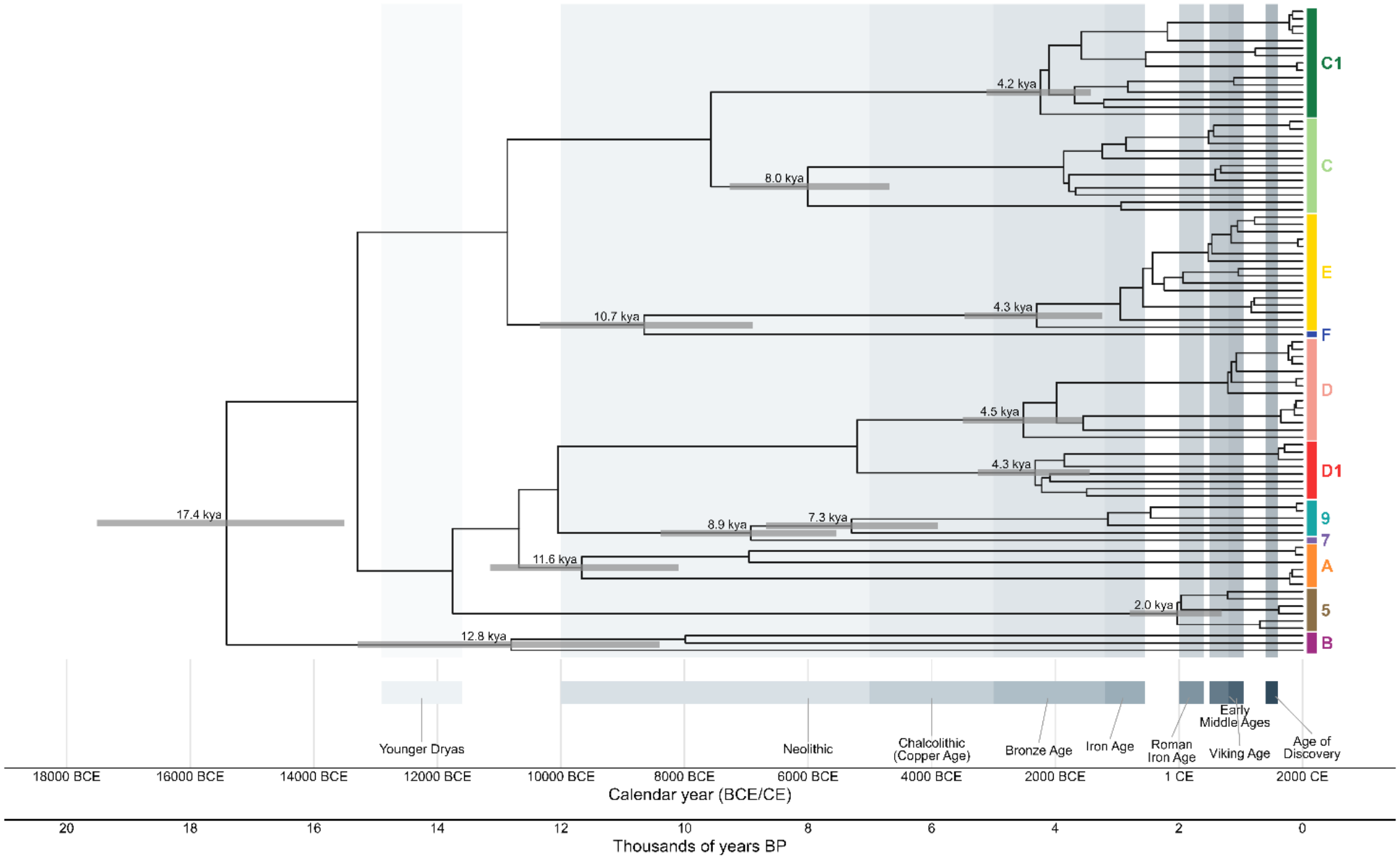
Bayesian mitochondrial phylogeny and historical timeline of *Mus musculus domesticus*. Maximum clade credibility (MCC) tree reconstructed from 88 complete mitochondrial genomes under a strict molecular clock and constant-size coalescent model. Colored bars identify major mitochondrial haplogroups. Node labels indicate median time to the most recent common ancestor (TMRCA, kya), with horizontal grey bars showing 95% highest posterior density (HPD) intervals. Shaded vertical bands indicate major climatic and historical periods. Dates are expressed in calendar years (BCE/CE) and thousands of years before present (BP, with 2000 CE as the reference year). Estimates assume a mitochondrial substitution rate of 0.23 substitutions/site/Myr.

Within individual haplogroups, B had the oldest estimated TMRCA (12.8 kya, 95% HPD: 10.4-15.3 kya), followed by A (11.6 kya, 10.1-13.2 kya). Intermediate estimates were obtained for C (8.0 kya, 6.7-9.3 kya) and 9 (7.3 kya, 5.9-8.7 kya), while D (4.5 kya, 3.6-5.5 kya), D1 (4.3 kya, 3.5-5.3 kya), E (4.3 kya, 3.2-5.5 kya), and C1 (4.2 kya, 3.4-5.1 kya) had more recent coalescent times. Haplogroup 5 exhibited the youngest within-group TMRCA (2.0 kya, 1.3-2.8 kya; Fig. 3).

Haplogroups F and 7 were each represented by a single individual, preventing estimation of within-group TMRCAs. Instead, their respective common ancestors with the closest sampled sister lineages were dated to 10.6 kya (95% HPD: 8.9-12.3 kya) for F and E, and 8.9 kya (7.5-10.4 kya) for 7 and 9. Together, these estimates reveal substantial variation in the depth of mitochondrial ancestry, from late-glacial coalescence to more recent diversification during the Holocene.

Analysis of 39 *M. m. musculus* mitochondrial genomes yielded a slightly older overall TMRCA of 18.4 kya (95% HPD: 15.9-20.9 kya), with within-haplogroup TMRCAs of 8.9 kya (7.8-10.1 kya) for MUS-1a and 5.4 kya (4.3-6.6 kya) for MUS-2. The singleton lineage MUS-1b diverged from MUS-1a approximately 12.8 kya (10.9-14.8 kya; Fig. S3a). Despite limited overlap between sample sets, applying the lower substitution rate of 0.11 substitutions/site/Myr yielded a TMRCA for MUS-1a (18.6 kya; Fig. S3b) nearly identical to that reported by Li *et al*. (2021) using the same rate (18.3 kya).

### Ancient mitochondrial haplotypes persist in contemporary populations

Four of the seven informative ancient British house mouse sequences matched contemporary haplotypes across their shared callable control-region positions, while the remaining three differed by only one or two nucleotides from their closest contemporary sequences (Supplementary Table S4).

Three ancient specimens (OG04, OG07 and OG08), dating from the Late Bronze Age to the Middle Iron Age, matched contemporary haplogroup E sequences from England (ENG04, ENG05) and Scotland (SCT08). A fourth specimen (OG09), dating from the Early to Middle Iron Age, matched haplogroup D1 sequences from Spain (ESP13) and Wales (WAL01). These matches provide independent historical evidence for the persistence of mitochondrial haplotypes present in Britain during the Bronze and Iron Ages.

Within *M. m. domesticus*, the control region accumulated sequence divergence 1.63 times faster than the whole mitogenome (regression slope = 0.613, p < 2 × 10^-16^, R^2^ = 0.937). After accounting for this difference, we compared the observed sequence differences between the seven ancient specimens and their closest contemporary haplotypes with those expected under each clock rate. Four ancient specimens matched contemporary haplotypes exactly across shared callable positions, and the total minimum number of nucleotide differences across all seven specimens was four. The faster clock rate (0.23 substitutions/site/Myr) predicted 3.61 exact matches and 4.75 nucleotide differences, closer to the observed values (4 exact matches and 4 nucleotide differences) than the 5.08 exact matches and 2.27 nucleotide differences predicted by the slower rate (0.11 substitutions/site/Myr). Across the archaeological dating ranges, the observed mismatch counts were 1.28-2.02 times more likely under the faster clock rate (Supplementary Table S4). Although this provides modest support for the faster rate based on calculations assuming that sequence differences accumulated only during the time separating the ancient and contemporary samples, we emphasize dating estimates obtained using the faster clock while retaining the slower clock to assess sensitivity to substitution rate assumptions.

### Mitochondrial diversity and signatures of demographic expansion

Both *M. m. domesticus* (Mmd) and *M. m. musculus* (Mmm) exhibited high mitochondrial haplotype diversity (Hd = 0.99 and 0.98, respectively) and comparable nucleotide diversity (π = 0.56% and 0.50%; Table 1). Both subspecies also showed negative Tajima’s D and relatively low R2 values, although only Mmd differed significantly from neutral expectations (Tajima’s D = −1.76, P = 0.012; R2 = 0.04, P = 0.008).

**Table 1.** Genetic diversity indices and neutrality test statistics applied to each mitogenome major lineage of the western house mouse *Mus musculus domesticus* (Mmd) and the eastern house mouse *M. m. musculus* (Mmm). Jutland samples were analyzed separately because they were considerably shorter than full mitogenomes.

| **Group** | **N** | **L** | **H** | **Hd** | **S** | **pi %** | **θW** | **Tajima's D** | **Fu's Fs** | **R2** |
|---|---|---|---|---|---|---|---|---|---|---|
| **Mmd** | **88** | **16036** | **73** | **0.99** | **922** | **0.56** | **182.62** | **-1.76\*** | **-5.95** | **0.04\*\*** |
| 5 | 6 | 16300 | 6 | 1.00 | 29 | 0.08 | 12.70 | -0.22 | -0.65 | 0.13 |
| 9 | 5 | 16298 | 4 | 0.90 | 78 | 0.21 | 37.44 | -0.70 | 3.71 | 0.22 |
| A | 6 | 16300 | 3 | 0.73 | 105 | 0.33 | 45.99 | 1.08 | 10.58 | 0.23 |
| B | 3 | 16058 | 3 | 1.00 | 126 | 0.52 | 84.00 | NA | 3.32 | 0.13 |
| **C** | **13** | **16273** | **13** | **1.00** | **158** | **0.22** | **50.92** | **-1.43** | **-1.86** | **0.07\*\*** |
| C1 | 15 | 16299 | 11 | 0.93 | 117 | 0.16 | 35.98 | -1.26 | 1.69 | 0.08 |
| D | 14 | 16300 | 8 | 0.89 | 76 | 0.14 | 23.90 | -0.33 | 4.44 | 0.13 |
| **D1** | **8** | **16272** | **8** | **1.00** | **87** | **0.17** | **33.55** | **-1.04** | **-0.46** | **0.09\*** |
| **E** | **16** | **16296** | **15** | **0.99** | **99** | **0.11** | **29.84** | **-1.78\*** | **-3.32\*** | **0.06\*\*** |
| **Jutland D1** | **28** | **4354** | **15** | **0.92** | **20** | **0.05** | **5.14** | **-1.89\*** | **-9.06\*\*** | **0.06\*\*** |
| Jutland E | 15 | 5077 | 8 | 0.90 | 16 | 0.10 | 4.92 | 0.29 | -0.03 | 0.15 |
| Mmm | 39 | 16116 | 31 | 0.98 | 511 | 0.50 | 120.86 | -1.27 | 1.04 | 0.07 |
| **MUS-1** | **27** | **16127** | **23** | **0.99** | **349** | **0.35** | **90.55** | **-1.50\*** | **-0.15** | **0.07\*** |
| MUS-2 | 11 | 16235 | 7 | 0.82 | 83 | 0.17 | 28.34 | -0.17 | 4.47 | 0.15 |

\*P<0.05.
\*\*P<0.01.
N, number of individuals; L, alignment length; H, number of haplotypes; Hd, haplotype diversity; S, number of segregating sites; π, nucleotide diversity (%); θW, Watterson's θ.

At the haplogroup level, several lineages showed signatures consistent with an excess of rare mitochondrial variants. Among Mmd lineages, haplogroups C, D1, and E exhibited significantly low R2 values (P = 0.005 for C, P = 0.001 for E, P = 0.032 for D1), although only E also showed significantly negative Tajima’s D and Fu’s Fs (P = 0.024 and P = 0.047, respectively). Similarly, MUS-1 was the only Mmm lineage showing significant departures from neutrality, with negative Tajima’s D (−1.50, P = 0.047) and low R2 (0.07, P = 0.032).

The Jutland D1 lineage showed particularly strong departures from neutral expectations, with significantly negative Tajima’s D (−1.89, P = 0.012), Fu’s Fs (−9.06, P = 0.001), and low R2 (0.06, P = 0.003). In contrast, Jutland E showed no significant departures from neutrality. Together, these results suggest heterogeneous demographic histories among mitochondrial lineages, with the strongest signatures consistent with recent expansion in haplogroup E and the Jutland D1 lineage.

### Mitochondrial demographic history

To further investigate historical demographic changes, we reconstructed mitochondrial effective population size trajectories for selected haplogroups using Bayesian skyline analyses.

The reconstructions suggested distinct demographic histories among mitochondrial lineages (Fig. 4, Fig. S4). Haplogroups C, E, Jutland D1, and MUS-1 showed increases in inferred mitochondrial effective population size (Nₑ), whereas the geographically widespread D1 haplogroup exhibited a relatively stable trajectory. Differences in sample size (see Table 1) and geographic sampling among haplogroups may influence these reconstructions. In particular, population structure among geographically dispersed samples may obscure signals of regional demographic expansion, potentially explaining the contrasting trajectories of the widespread D1 haplogroup and its Jutland sublineage.

**Figure 4.**
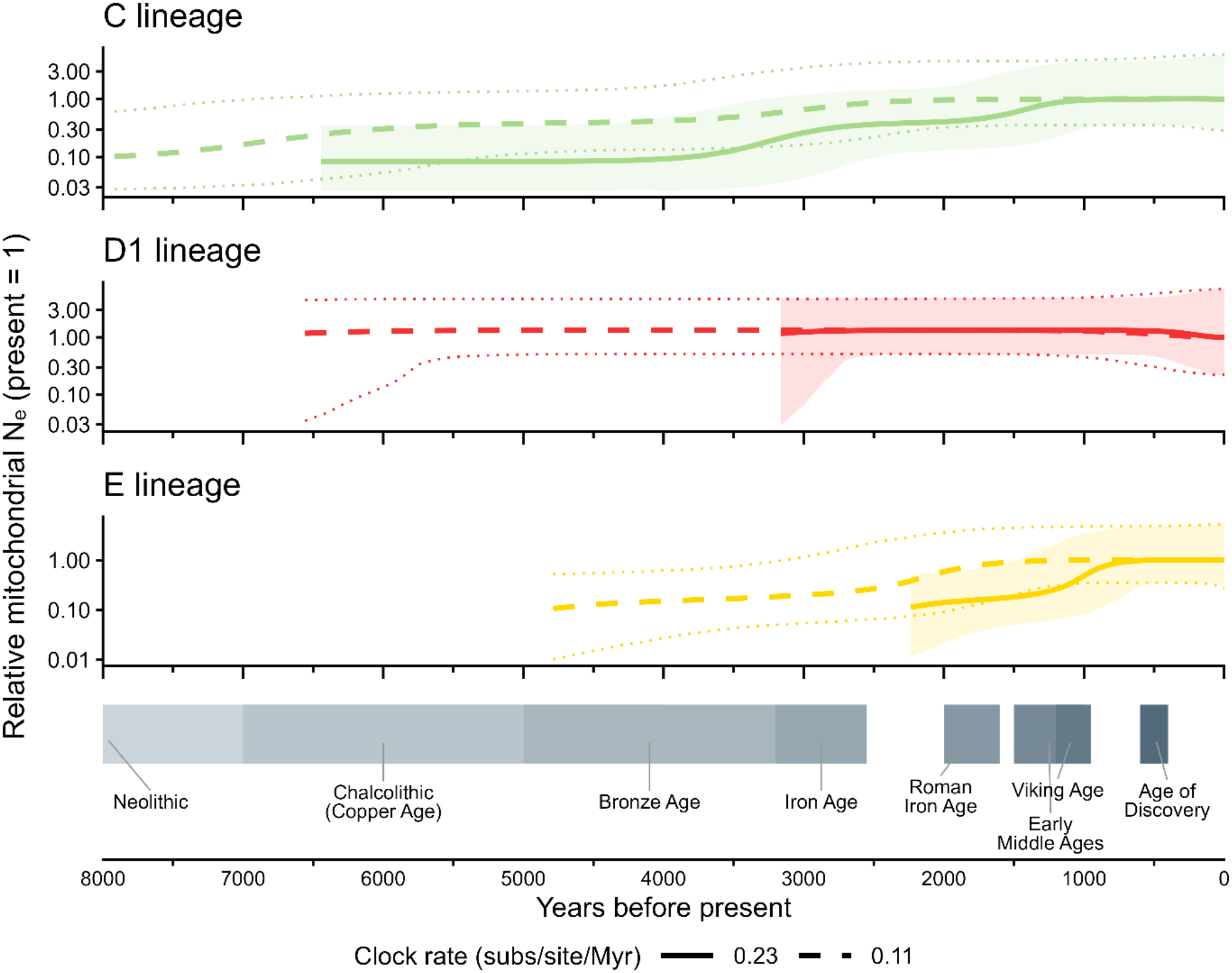
Bayesian skyline reconstructions of mitochondrial demographic histories in wild house mice. Changes in relative mitochondrial effective population size (Nₑ) inferred for haplogroups C, D1, and E. Solid and dashed lines represent posterior median trajectories under mitochondrial substitution rates of 0.23 and 0.11 substitutions/site/Myr, respectively. Shaded regions show 95% highest posterior density (HPD) intervals under the faster clock, while dotted lines indicate 95% HPD intervals under the slower clock. Effective population sizes are normalized to their present-day median estimates (Nₑ = 1). Additional reconstructions for Jutland D1 and MUS-1 are presented in Fig. S3.

The earliest inferred increase occurred in MUS-1, approximately 7,000 years before present (BP) under a mitochondrial substitution rate of 0.23 substitutions/site/Myr, shifting to approximately 15,000 BP under the slower rate of 0.11 substitutions/site/Myr (Fig. S4). These estimates are broadly consistent with those reported by (Li *et al*. 2021) for the northern Eurasian MUS-1a lineage (6,867 and 12,486 BP under rates of 0.20 and 0.11 substitutions/site/Myr, respectively).

Haplogroup C showed two periods of increasing mitochondrial Nₑ, beginning approximately 3,500 and again at 1,750 BP under the faster clock rate. Haplogroup E exhibited a more recent increase, beginning approximately 1,000 BP. These estimates broadly overlap with the Bronze Age, Roman period, and Viking Age, respectively, although their precise timing remains uncertain. Using the slower mitochondrial substitution rate (0.11 substitutions/site/Myr) shifted inferred demographic changes to approximately twice the age estimated under the faster rate.

### What explains the presence of Mmd maternal lineages in northern Mmm populations?

Maximum-likelihood phylogenetic analysis of 129 WGS mitogenomes and 43 mitochondrial sequences (7,520 bp) reconstructed from Jutland WES samples revealed pronounced discordance between mitochondrial and nuclear ancestry (Fig. 5). All 43 Jutland sequences clustered within *M. m. domesticus* (Mmd) mitochondrial haplogroups, despite many individuals having predominantly *M. m. musculus* (Mmm) nuclear ancestry. Two distinct Mmd mitochondrial haplogroups were identified: D1 (n = 28), found predominantly in mice with Mmm nuclear ancestry, and E (n = 15), found predominantly in mice with Mmd nuclear ancestry.

**Figure 5.**
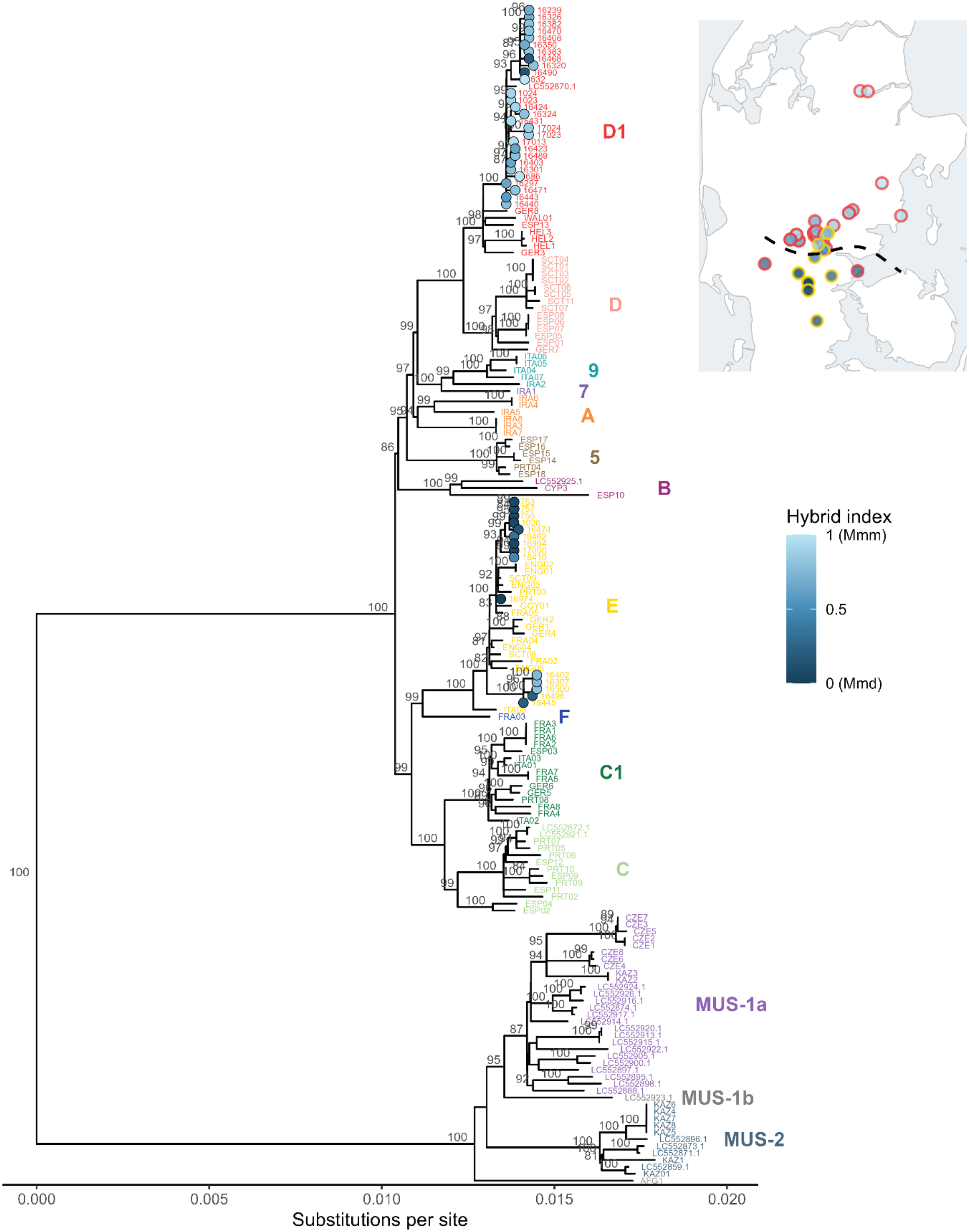
Mitochondrial phylogenetic relationships and nuclear ancestry of Jutland house mice. Maximum-likelihood phylogeny inferred using IQ-TREE (TPM2u+F+R3) from 129 whole-genome sequencing (WGS) mitogenomes and mitochondrial sequences (7,520 bp) reconstructed from 43 Jutland whole-exome sequencing (WES) samples (N = 172, including *Mus spretus* and PRT01 outgroups, not shown). Jutland mice carried mitochondrial haplogroups D1 (n = 28) and E (n = 15). Tip labels are colored by mitochondrial haplogroup, while circles identify Jutland samples and indicate their nuclear hybrid index (HI), ranging from 0 (*M. m. domesticus*, dark blue) to 1 (*M. m. musculus*, pale blue). Node labels indicate ultrafast bootstrap support values above 80. Branch lengths represent substitutions per site. The phylogeny was rooted using *Mus spretus* as an outgroup. The inset map shows the geographic distribution of Jutland samples, with circle outlines indicating mitochondrial haplogroup (D1, red; E, gold) and fills indicating HI. The black dashed line indicates the approximate hybrid zone center between *M. m. musculus* and *M. m. domesticus* (HI = 0.5), inferred from spatial modelling of published and newly generated hybrid indices (Table S6).

The Jutland D1 sequences formed a well-supported clade closely related to mitochondrial sequences from geographically widespread populations, including Germany, Helgoland, Wales, Spain, and Russia (Fig. 5). In contrast, Jutland E sequences were distributed across two distinct subclades. One comprised exclusively Jutland samples, whereas the other included Jutland mice alongside reference sequences from northern and western Europe, including England, Scotland, Guernsey, France, and Portugal. Together, these findings reveal three distinct Mmd maternal sublineages in Jutland (D1, E1, and E2). The predominance of different mitochondrial haplogroups on either side of the Jutland hybrid zone suggests that the presence of D1 in northern Mmm populations reflects mitochondrial introgression predating the formation of the present-day hybrid zone, rather than introgression across it (Vanlerberghe *et al*. 1988).

### Coalescent dating and demographic history of Jutland mitochondrial lineages

Bayesian coalescent analysis revealed distinct diversification histories for the mitochondrial lineages found in Jutland (Fig. 6). Under a constant-size coalescent model and a mitochondrial substitution rate of 0.23 substitutions/site/Myr, the Jutland D1 lineage had an estimated time to the most recent common ancestor (TMRCA) of 2.44 thousand years ago (kya; 95% highest posterior density [HPD]: 1.58-3.52 kya). The broader D1 lineage, including reference sequences from outside Jutland, coalesced earlier, at 4.69 kya (95% HPD: 3.60-5.77 kya).

**Figure 6.**
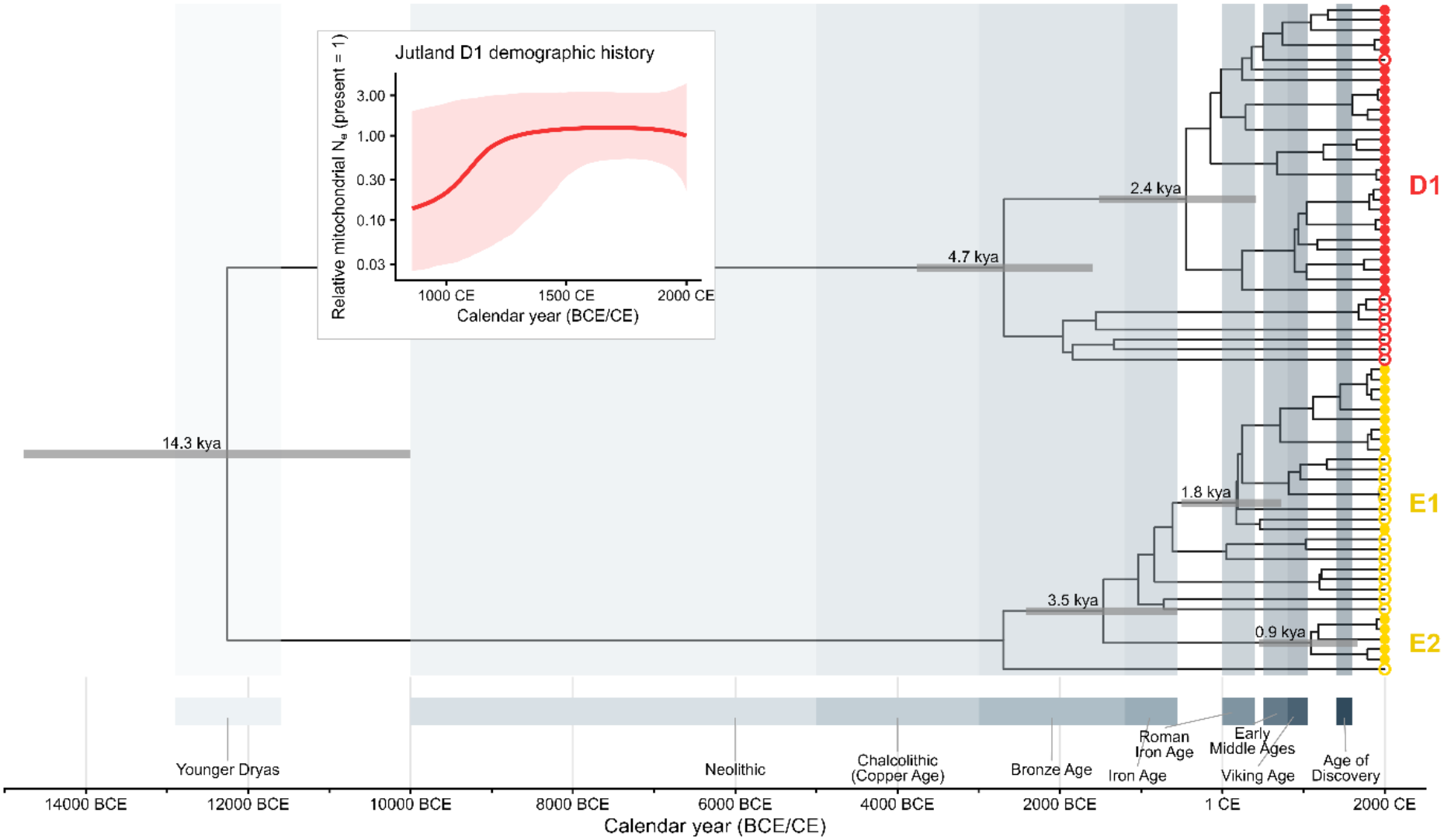
Mitochondrial coalescent and demographic history of Jutland house mice. Time-calibrated maximum clade credibility (MCC) phylogeny of mitochondrial haplogroups D1 (red) and E (yellow), comprising 43 Jutland mice (28 D1 and 15 E) and 24 mitogenome reference sequences. Filled circles represent Jutland samples, and open circles represent reference sequences. Node labels indicate median mitochondrial times to most recent common ancestor (TMRCA), with grey horizontal bars showing 95% highest posterior density (HPD) intervals. Divergence times were estimated in BEAST under a strict molecular clock of 0.23 substitutions/site/Myr and a constant-size coalescent prior. A separate exponential-growth analysis of the Jutland D1 lineage yielded a younger TMRCA of **1.91 kya (95% HPD: 1.11-2.81 kya)**. The inset shows the Bayesian skyline reconstruction of relative mitochondrial effective population size N_e_ for the 28 Jutland D1 sequences, with the median estimate (red line) and 95% HPD interval (shading), normalized to the present-day median N_e_. Both analyses use the same mitochondrial clock rate. Historical periods are provided for chronological context.

The Jutland E sequences had an estimated TMRCA of 3.46 kya (95% HPD: 2.56-4.42 kya) and comprised two distinct subclades, E1 and E2, with more recent coalescent times of 1.83 kya (95% HPD: 1.28-2.51 kya) and 0.91 kya (95% HPD: 0.34-1.55 kya), respectively. These estimates indicate that the sampled Jutland maternal lineages diversified over different periods, although their coalescent times do not necessarily correspond to their arrival in Jutland.

The Jutland D1 lineage also showed significant departures from neutral expectations, with negative Tajima’s D (−1.89, P = 0.037), low R2 (0.055, P = 0.001), and negative Fu’s Fs (−9.06, simulation P = 0.001), consistent with an excess of rare mitochondrial variants (Table 1). To investigate whether demographic expansion could explain these patterns, we fitted an exponential-growth coalescent model. This analysis estimated an annual mtDNA population growth rate of 0.23% (95% HPD: 0.078-0.453%) and a more recent Jutland D1 TMRCA of **1.91 kya (95% HPD: 1.11-2.81 kya).**

Consistent with these results, visual inspection of the Bayesian skyline reconstruction indicated an increase in mitochondrial effective population size approximately 1,200-800 years ago under the faster mitochondrial clock rate, broadly overlapping the Viking Age and early Middle Ages (Fig. 6). Together, the neutrality statistics and coalescent analyses support a history of demographic expansion in Jutland D1.

### Detection of selection in mitochondrial protein-coding genes

Beyond demographic processes, natural selection may also have shaped mitochondrial diversity and the evolutionary trajectories of individual haplogroups. Selection analyses revealed widespread evidence of purifying selection across mitochondrial protein-coding genes, alongside a smaller number of sites showing signatures of positive selection (Table 2). Both FUBAR and FEL identified numerous codons under negative selection, particularly in COX1, CYTB, and ND5 (candidate negatively selected codons are provided Supplementary Table S5). In contrast, BUSTED detected gene-wide episodic diversifying selection only in COX2 (P = 0.033), while MEME, FUBAR, and FEL identified candidate positively selected sites in ND1, ND2, ND4, ND5, and CYTB. Given the uncorrected significance thresholds, we prioritized sites supported by multiple methods or showing substitutions on internal branches or independently across lineages. Notably, ND5 codon 109 was supported by both FUBAR and FEL and exhibited recurrent amino acid substitutions from histidine (H) to either tyrosine (Y) or arginine (R) across divergent mitochondrial haplogroups.

**Table 2.** Signatures of selection in mitochondrial protein-coding genes of *Mus musculus domesticus*. Results from BUSTED, MEME, FUBAR, and FEL analyses of two datasets: 13-CDS, comprising all 13 mitochondrial protein-coding genes from published and newly assembled mitogenomes, and 5-CDS, comprising five genes (CYTB, ND1, ND2, ND5, and ND6) from an expanded dataset including Jutland and WGS samples. Positive (+) and negative (−) selection were evaluated using MEME and FEL (P ≤ 0.10) and FUBAR (posterior probability ≥ 0.90). BUSTED tested for gene-wide episodic diversifying selection (P < 0.05). Numbers indicate codon positions or counts of sites under purifying selection. Superscripts identify substitutions mapped to terminal (t) or internal (i) branches, or recurrent substitutions across independent lineages (r), based on ancestral-state reconstruction. These annotations describe substitution patterns and do not represent branch-specific selection tests. A dash indicates no significant sites. Sites in bold and underlined were detected by multiple methods.

| **Dataset** | **Gene** | **Codons** | **BUSTED p** | **MEME (+) sites** | **FUBAR (+) sites** | **FEL (+) sites** | **FUBAR (-) n** | **FEL (-) n** |
|---|---|---|---|---|---|---|---|---|
| 13-CDS | ATP6 | 226 | 0.5 | - | - | - | 9 | 18 |
| 13-CDS | ATP8 | 67 | 0.5 | - | - | - | 3 | 4 |
| 13-CDS | COX1 | 514 | 0.5 | - | - | - | 50 | 41 |
| 13-CDS | COX2 | 227 | 0.033 | - | - | - | 22 | 17 |
| 13-CDS | COX3 | 261 | 0.316 | - | - | - | 27 | 29 |
| 13-CDS | CYTB | 381 | 0.5 | - | - | - | 29 | 34 |
| 13-CDS | ND1 | 318 | 0.5 | 265<sup>t</sup> | 6<sup>i</sup> | - | 13 | 23 |
| 13-CDS | ND2 | 345 | 0.5 | 215<sup>t</sup> | 122<sup>t</sup> | - | 14 | 22 |
| 13-CDS | ND3 | 115 | 0.5 | - | - | - | 6 | 10 |
| 13-CDS | ND4 | 459 | 0.5 | 169<sup>i</sup> | 212<sup>r</sup> | - | 14 | 28 |
| 13-CDS | ND4L | 98 | 0.5 | - | - | - | 5 | 5 |
| 13-CDS | ND5 | 607 | 0.5 | - | 29<sup>r</sup>, 109<sup>r</sup>, 476<sup>r</sup> | - | 45 | 40 |
| 13-CDS | ND6 | 172 | 0.5 | - | - | - | 9 | 11 |
| 5-CDS | CYTB | 381 | 0.5 | - | 214<sup>r</sup> | - | 33 | 38 |
| 5-CDS | ND1 | 318 | 0.5 | 265<sup>t</sup> | 6<sup>i</sup> | - | 13 | 25 |
| 5-CDS | ND2 | 345 | 0.5 | 215<sup>t</sup> | 122<sup>t</sup> | - | 15 | 23 |
| 5-CDS | ND5 | 607 | 0.5 | 259<sup>i</sup>, 447<sup>i</sup> | 29<sup>r</sup>, **109<sup>r</sup>**, 476<sup>r</sup> | **109<sup>r</sup>** | 49 | 42 |
| 5-CDS | ND6 | 172 | 0.5 | - | - | - | 10 | 12 |

MEME also identified ND4 codon 169 as a candidate for episodic diversifying selection. An asparagine-to-threonine substitution (N169T) was fixed in the sampled D1 lineage and absent from other Mmd haplogroups. ND4 encodes a core subunit of mitochondrial respiratory complex I involved in proton translocation and oxidative phosphorylation. Although the functional consequences of N169T remain unknown, its association with D1 raises the possibility that mitochondrial metabolic variation contributed to the evolutionary history of this lineage.

## Discussion

### Maternal diversification and demographic history across the house mouse expansion range

While earlier studies based on the mitochondrial control region identified the major Mmd haplogroups, short sequences and recurrent mutations made it difficult to resolve their evolutionary relationships (Bonhomme *et al*. 2011; Jones *et al*. 2011). Complete mitogenomes revealed two major phylogenetic groups, both containing lineages found across the historical expansion range of Mmd. These include lineages with distributions extending into the Near East and Fertile Crescent (B, A, C, and C1), as well as those more common in northern and western Europe (D, D1, E, and F). Thus, northern European maternal diversity arose from multiple evolutionary branches rather than from a single lineage that diversified during northward expansion.

The mitochondrial ancestry of both subspecies dates back to the Last Glacial Period (17.4 kya for Mmd and 18.4 kya for Mmm), well before the emergence of agriculture. Among the previously defined Mmd haplogroups, B and A had the oldest common ancestors (12.8 and 11.6 kya), followed by C and 9 (8.0 and 7.3 kya) during the Neolithic. In contrast, haplogroups common in northern and western Europe, particularly D, D1, and E, had more recent common ancestors (4.3-4.5 kya), around the transition from the Neolithic to the Bronze Age. Although this pattern is consistent with the early diversification of maternal lineages in the ancestral range of Mmd and subsequent diversification during its expansion across Europe, these estimates depend on how haplogroups are defined and do not establish the timing or geographic origins of range expansion. More direct evidence of their historical geographic distributions comes from ancient mitochondrial sequences matching contemporary E and D1 haplotypes, which document the presence of these lineages in Britain during the Bronze and Iron Ages (García-Rodríguez *et al*. 2021).

Importantly, maternal lineage diversification and demographic expansion occurred at different times. Both neutrality tests and Bayesian skyline analyses supported population growth in Mmd haplogroups C and E and Mmm MUS-1. Using the mitochondrial substitution rate of 0.23 substitutions/site/Myr, we inferred that MUS-1 began expanding approximately 7 kya, during the Neolithic, consistent with previous estimates by (Li *et al*. 2021) based on a rate of 0.2 substitutions/site/Myr. Mmd haplogroup C, whose common ancestor dates to 8 kya, showed two much later periods of population growth, around 3.5 and 1.75 kya, coinciding with the Bronze Age and Roman period, respectively. Similarly, haplogroup E coalesced approximately 4.3 kya but showed population growth only around 1 kya, during the Viking Age and early Middle Ages.

These findings suggest that maternal lineages persisted for thousands of years before undergoing substantial demographic expansion. Rather than a single expansion across Eurasia, the dispersal of house mice may have involved multiple waves associated with major developments in human history, from the spread of agriculture during the Neolithic to the growth of settlements and the expansion of military and trade networks. This interpretation is consistent with both genetic (Bonhomme *et al*. 2011; Gabriel *et al*. 2024; Jones *et al*. 2011; Jones *et al*. 2012; Li *et al*. 2021) and bioarcheological evidence (Cucchi *et al*. 2020; Cucchi *et al*. 2005). Human movements may also have shaped the geographic distribution of individual maternal lineages, as previously proposed for the dispersal of haplogroup F by Norwegian Vikings (Jones *et al*. 2011; Jones *et al*. 2012; Jones *et al*. 2010; Searle *et al*. 2009).

### What explains the presence of Mmd maternal lineages in northern Mmm populations?

The presence of Mmd mitochondria in northern Mmm populations has been known for several decades (Ferris *et al*. 1983; Gyllensten & Wilson 1987; Jones *et al*. 2012; Prager *et al*. 1993; Vanlerberghe *et al*. 1988). Our mitochondrial sequence analyses provide new insights into the origin and demographic history of these lineages. All 43 Jutland mice carried Mmd mitochondria, but D1 occurred predominantly in mice with Mmm nuclear ancestry, whereas E was associated primarily with Mmd nuclear ancestry. Our analyses also refine the mitochondrial classification of (Vanlerberghe *et al*. 1988): the historical N type, distinguished by the gain of a HindII restriction site at position 8637 bp, corresponds to D1, whereas S1 encompasses two distinct E subclades, E1 and E2. The third type, S2, distinguished by the loss of a BamHI restriction site at position 4275 bp, was not recovered in our 43 samples.

The geographically widespread D1 haplogroup coalesced approximately 4.69 kya, during the Late Neolithic, whereas the Jutland D1 lineage coalesced during the Pre-Roman Iron Age (2.44 kya) or Roman Iron Age (1.91 kya under an exponential growth model). These estimates are based on the faster mitochondrial substitution rate of 0.23 substitutions/site/Myr, which received modest but consistent support over the slower rate of 0.11 from comparisons between ancient British and contemporary sequences. Neutrality tests and coalescent analyses supported demographic expansion within Jutland D1, with the skyline reconstruction indicating population growth approximately 1,200-800 years ago, during the Viking Age and early Middle Ages. No comparable increase was detected in the geographically widespread D1 haplogroup. In contrast, the two Jutland E subclades coalesced during the Roman Iron Age (E1, 1.83 kya) and early Middle Ages (E2, 0.91 kya) but showed no significant evidence of demographic expansion when analyzed together and had too few samples to be analyzed independently. The distinct origins, demographic histories and nuclear ancestry associations of these three maternal sublineages suggest that several episodes of population movement and hybridization shaped mitochondrial diversity in Jutland. In particular, our findings favor historical mitochondrial introgression followed by regional demographic expansion as an explanation for the prevalence of D1 in northern Mmm populations.

This interpretation is consistent with the founding-female hypothesis proposed by (Gyllensten & Wilson 1987) and later supported by (Prager *et al*. 1993), in which admixed females carrying Mmd mitochondria colonized Jutland and subsequently Scandinavia from northern Germany approximately 4,000 years ago, as agriculture spread northward. The coalescence of the widespread D1 haplogroup predates this proposed colonization, while the more recent coalescence of Jutland D1 could reflect limited sampling of maternal diversity or a subsequent loss of diversity through genetic drift or demographic bottlenecks. In a survey of 160 Mmm mice from 24 northern European localities, Prager and authors identified 11 closely related mitochondrial haplotypes carrying an 11-bp insertion characteristic of D1. The most frequent haplotype (type 27; 53%) was identical across shared control-region positions to the ancient British specimen OG09 from the Early to Middle Iron Age. The second most frequent haplotype (type 28; 18%) differed by a single deletion, while seven other haplotypes were restricted to individual localities. Although Prager proposed at least ten founding females carrying distinct Mmd haplotypes, this estimate assumed no subsequent diversification *in situ*. The authors estimated that local diversification over 4,000-5,000 years would require a substitution rate of approximately 0.20 substitutions/site/Myr, close to the rate favored by our ancient DNA comparisons. The observed mitochondrial diversity in northern Mmm populations could therefore have arisen from a small number of admixed founding females followed by local diversification.

Archaeological evidence provides a historical context for this scenario. Mmm reached southeastern Europe around 4500 BCE, dispersing along inland human transport and trade networks, whereas Mmd reached the Aegean around 2000 BCE, facilitated by Bronze Age maritime trade and urbanization (Cucchi *et al*. 2020). Mmm may therefore have occupied northern continental Europe before the northward expansion of Mmd during the Bronze and Iron Ages. Following secondary contact, D1 mitochondria may have introgressed into resident Mmm populations, with repeated backcrossing among the more abundant Mmm reducing Mmd nuclear ancestry while retaining Mmd mtDNA. Females carrying D1 mtDNA may subsequently have founded populations in Denmark from East Holstein and contributed to the colonization of Scandinavia.

What remains unclear is why D1 became established and remained prevalent in northern Mmm populations. Asymmetric mitochondrial introgression has also been documented elsewhere along the European house mouse hybrid zone, with Mmd mitochondria frequently found in Mmm populations but little evidence of introgression in the opposite direction (Božíková *et al*. 2005). Interestingly, this pattern contrasts with experimental findings in laboratory mice, where introducing Mmd mitochondria into an Mmm nuclear background reduced embryo survival (Ma *et al*. 2016). However, unlike inbred laboratory strains, wild populations contain genetic variation that may improve compatibility between introgressed mitochondria and the recipient nuclear genome. Alternatively, the co-introgression of Mmd mitochondria and interacting nuclear-encoded mitochondrial genes may preserve functional mitonuclear interactions (e.g., (Nikelski *et al*. 2023)). Both mechanisms could facilitate the establishment and subsequent spread of Mmd mitochondria in wild Mmm populations despite the incompatibilities observed in laboratory strains.

While these mechanisms could facilitate the establishment of Mmd mitochondria in Mmm populations, selection favoring particular mitochondrial variants may have promoted their subsequent spread. Our selection analyses identified a candidate mitochondrial variant that warrants further investigation. The N169T amino acid substitution in ND4, a core subunit of mitochondrial respiratory complex I, was fixed across the sampled D1 haplogroup and absent from other sampled Mmd haplogroups. This substitution therefore characterizes the broader D1 haplogroup rather than Jutland D1 specifically. Its identification as a candidate for episodic positive selection raises the possibility that differences in mitochondrial energy metabolism contributed to the spread or persistence of D1. Given the role of mitochondria in energy metabolism and thermoregulation, and evidence linking mitochondrial introgression or protein variation to climatic conditions in taxonomically diverse northern populations (Awadi *et al*. 2021; Boratyński *et al*. 2011; Doiron *et al*. 2002; Melo-Ferreira *et al*. 2014; Plötner *et al*. 2008), it would be particularly interesting to test whether this substitution confers an advantage under colder climates.

Taken together, our findings are consistent with three non-exclusive mechanisms of mitochondrial replacement: demographic swamping, adaptive sweeps and genetic drift during demographic bottlenecks. The expansion of Jutland D1 supports a role for demographic processes, while the candidate signal of positive selection in ND4 provides a basis for investigating adaptive replacement. Future analyses of nuclear genomic data will help distinguish these mechanisms. Shared historical Mmd nuclear ancestry among northern Mmm populations would support expansion from an admixed source population, whereas declining nuclear diversity and evidence of serial founder events from East Holstein through Denmark to Sweden and Finland would support demographic bottlenecks. Mitochondrial introgression exceeding neutral demographic expectations, particularly if accompanied by preferential introgression of interacting nuclear-encoded mitochondrial genes or an association between D1 frequency and colder climatic conditions, would support adaptive replacement. Spatially explicit simulations could then test whether demographic processes alone can explain complete mitochondrial replacement or whether selection is also required.

### Interpretation and limitations

Distinguishing the relative contributions of historical dispersal, demographic processes and selection requires reliable estimates of the timing of mitochondrial diversification and population expansion. Although comparisons with ancient DNA favored the faster mitochondrial substitution rate, evolutionary rates are known to be time-dependent (Ho *et al*. 2015). Short-term mitochondrial rates are generally higher than long-term rates because purifying selection gradually removes deleterious variants and repeated substitutions obscure older sequence changes. Applying a single fixed rate across evolutionary timescales may therefore bias molecular dating estimates. Ancient sequences spanning a wider range of historical and prehistoric periods, ideally including complete mitogenomes, would allow direct calibration of mitochondrial substitution rates and the application of time-dependent rate models (see (Düx *et al*. 2020)).

Furthermore, mitochondrial coalescent times estimate the ancestry of sampled lineages rather than the timing of colonization or introgression, and demographic reconstructions may be influenced by population structure and selection. Although our combined phylogenetic, demographic and ancient DNA evidence favors a historical origin of Mmd mitochondrial ancestry in northern Mmm populations, nuclear genomic analyses and functional studies are needed to establish the mechanisms underlying mitochondrial replacement.

## Conclusions

Complete mitogenomes resolve 11 Mmd maternal haplogroups and reveal distinct histories of lineage diversification and demographic expansion across the house mouse range. Integrating mitochondrial sequences with nuclear ancestry estimates and ancient DNA provides new support for historical mitochondrial introgression and the colonization of Scandinavia by admixed founding females. In particular, the demographic history of Jutland D1 and the identification of a candidate substitution under positive selection provide a basis for investigating the relative contributions of demographic and adaptive processes to mitochondrial replacement. More broadly, our study demonstrates how integrating phylogenetic, demographic, ancient DNA and selection analyses can refine our understanding of house mouse phylogeography and provides a framework for investigating the evolutionary processes underlying mitochondrial replacement in natural populations.

## Supplementary Information

Tables S1-S6 and Figures S1-S4 can be found in the accompanying Supplementary Materials.

## Acknowledgements

We gratefully acknowledge Prof. Dr. Diethard Tautz and the Max Planck Society for providing the institutional support necessary to conduct this work. We sincerely thank Pierre Caminade for preparing the Jutland DNA samples.

## Authors’ contributions

JW designed the study. GG, CMS, PB, KKU, and EH contributed samples and associated metadata. JW, GG, and CMS analyzed and interpreted the data. JW wrote the manuscript draft. GG, CMS, PB, KKU, and EH reviewed and edited the manuscript. All authors read and approved the final manuscript.

## Data Availability

Data and R code used in this paper can be found at the Figshare Repository: XXXX (to be made available upon journal acceptance). Sequences analyzed during the current study have been deposited to NCBI GenBank (http://www.ncbi.nlm.nih.gov/genbank) under the GenBank accession numbers: WES: QB493206-QB493248; WGS: QB493265

## Ethics approval

Permits to trap and transport mice in DK were obtained from the Ministry of Food, Agriculture and Fisheries (File numbers: 2010-V5-769-00032/LH & 2011-V5-769-00033/LONH. Handling of mice and tissue sampling were done under permits (7439 & 34.265) from the departmental direction of veterinary services of the la prefecture de l’Hérault, France (to GG).

## AI-use Declaration

During the preparation of this work, the authors used ChatGPT for AI-assisted copy-editing and coding. After using this tool, the authors reviewed and edited the content as needed and take full responsibility for the content of the publication.

