## Supplementary Materials for "Complete mitogenomes provide new clues about the origin of massive mitochondrial replacement in Scandinavian house mice"

✉ Author for correspondance: jamie.winternitz@uni-hamburg.de


#### Table of Contents


Table S1. Metadata for previously published whole genome sequencing data. ... 2

Table S2. Metadata for previously published mtDNA sequences. ... 6

Table S3. Metadata for mtDNA sequences newly assembled or newly characterized by haplogroup. ... 16

Table S4. Ancient mitochondrial sequence comparisons and evaluation of alternative clock rates. ... 19

Table S5. Gene-wide and site-specific tests of selection in mitochondrial protein-coding genes of *Mus musculus domesticus*. ... 20

Table S6. Data generating approximate European house mouse hybrid zone boundary. 23

References ... 32

Figure S1. Comparison of Mus musculus domesticus mitochondrial phylogenies inferred from full and reduced-coverage alignments. ... 33

Figure S2. Mus musculus musculus mitochondrial phylogeny inferred from full coverage alignment. ... 34

Figure S3. Bayesian mitochondrial phylogeny and historical timeline of Mus musculus musculus. ... 35

Figure S4. Bayesian skyline reconstructions of mtDNA demographic histories for Mmd and Mmm lineages. ... 36

**Table S1. Metadata for previously published whole genome sequencing data.**

Previously published WGS datasets (Agwamba *et al.* 2025; Davies 2015; Fujiwara *et al.* 2022; Harr *et al.* 2016).

| Sample code | Sample ID | Subspecies | Location | Country | Accession | Repository | Latitude | Longitude | Reference |
|---|---|---|---|---|---|---|---|---|---|
| ENG01 | MWN01Q_1316 | domesticus | Birmingham | England (South UK) | SAMN38747356 | ENA | 52.486 | -1.890 | Agwamba et al. 2025 |
| ENG02 | MWN01R_1317 | domesticus | Birmingham | England (South UK) | SAMN38747357 | ENA | 52.486 | -1.890 | Agwamba et al. 2025 |
| ENG03 | MWN03-I_670 | domesticus | Epworth, Lincolnshire | England (South UK) | SAMN38747392 | ENA | 53.533 | -0.821 | Agwamba et al. 2025 |
| ENG04 | MWN03-M_En | domesticus | Todmorden, Yorkshire | England (South UK) | SAMN38747395 | ENA | 53.714 | -2.098 | Agwamba et al. 2025 |
| ENG05 | MWN03-P_JBS10 | domesticus | Steeple Ashton, Wiltshire | England (South UK) | SAMN38747397 | ENA | 51.313 | -2.126 | Agwamba et al. 2025 |
| ESP01 | MWN01A_1285 | domesticus | Catalunya, 1.6 km N of Roca del Valles (Rabbit farm) | Northeast Spain | SAMN38747340 | ENA | 41.604 | 2.326 | Agwamba et al. 2025 |
| ESP02 | MWN01B_1287 | domesticus | Catalunya, 1.6 km N of Roca del Valles (Rabbit farm) | Northeast Spain | SAMN38747341 | ENA | 41.604 | 2.326 | Agwamba et al. 2025 |
| ESP03 | MWN01C_1288 | domesticus | Catalunya, 1.6 km N of Roca del Valles (Cow farm) | Northeast Spain | SAMN38747342 | ENA | 41.604 | 2.326 | Agwamba et al. 2025 |
| ESP04 | MWN01D_1289 | domesticus | Catalunya, 1.6 km N of Roca del Valles (Cow farm) | Northeast Spain | SAMN38747343 | ENA | 41.604 | 2.326 | Agwamba et al. 2025 |
| ESP05 | MWN01E_1290 | domesticus | Catalunya, 3.2 km NE of La Roca del Valles | Northeast Spain | SAMN38747344 | ENA | 41.610 | 2.353 | Agwamba et al. 2025 |
| ESP06 | MWN01F_1291 | domesticus | Catalunya, 3.2 km NE of La Roca del Valles | Northeast Spain | SAMN38747345 | ENA | 41.610 | 2.353 | Agwamba et al. 2025 |
| ESP07 | MWN01G_1292 | domesticus | Catalunya, 3.2 km NE of La Roca del Valles | Northeast Spain | SAMN38747346 | ENA | 41.610 | 2.353 | Agwamba et al. 2025 |
| ESP08 | MWN01H_1293 | domesticus | Catalunya, 3.2 km NE of La Roca del Valles | Northeast Spain | SAMN38747347 | ENA | 41.610 | 2.353 | Agwamba et al. 2025 |
| ESP09 | MWN02K_SP7 | domesticus | Villamartin | Southwest Spain | SAMN38747374 | ENA | 36.860 | -5.645 | Agwamba et al. 2025 |
| ESP10 | MWN02L_SP9 | domesticus | Jerez de la Frontera | Southwest Spain | SAMN38747375 | ENA | 36.686 | -6.137 | Agwamba et al. 2025 |
| ESP11 | MWN02M_SP21 | domesticus | Prado del Rey | Southwest Spain | SAMN38747376 | ENA | 36.789 | -5.555 | Agwamba et al. 2025 |
| ESP12 | MWN02N_SP48 | domesticus | Arcos de la Frontera | Southwest Spain | SAMN38747377 | ENA | 36.751 | -5.812 | Agwamba et al. 2025 |
| ESP13 | MWN02O_SP58 | domesticus | Vejer de la Frontera | Southwest Spain | SAMN38747378 | ENA | 36.252 | -5.967 | Agwamba et al. 2025 |
| ESP14 | MWN02P_SP67 | domesticus | Algeciras | Southwest Spain | SAMN38747379 | ENA | 36.132 | -5.453 | Agwamba et al. 2025 |
| ESP15 | MWN02Q_SP72 | domesticus | Tarifa | Southwest Spain | SAMN38747380 | ENA | 36.014 | -5.606 | Agwamba et al. 2025 |
| ESP16 | MWN02R_SP86 | domesticus | Palos de la Frontera | Southwest Spain | SAMN38747381 | ENA | 37.228 | -6.894 | Agwamba et al. 2025 |
| ESP17 | MWN02S_SP93 | domesticus | Aljaraque | Southwest Spain | SAMN38747382 | ENA | 37.271 | -7.023 | Agwamba et al. 2025 |
| ESP18 | MWN02T_SP104 | domesticus | El Rocio | Southwest Spain | SAMN38747383 | ENA | 37.137 | -6.487 | Agwamba et al. 2025 |
| FRA01 | MWN03-A_A7 | domesticus | Caen | North France | SAMN38747384 | ENA | 49.182 | -0.370 | Agwamba et al. 2025 |
| FRA02 | MWN03-B_B4 | domesticus | Fecamp, Normandy | North France | SAMN38747385 | ENA | 49.757 | 0.374 | Agwamba et al. 2025 |
| FRA03 | MWN03-C_C6 | domesticus | Abbeville, Somme | North France | SAMN38747386 | ENA | 50.105 | 1.833 | Agwamba et al. 2025 |
| FRA04 | MWN03-D_D2 | domesticus | Calais | North France | SAMN38747387 | ENA | 50.951 | 1.858 | Agwamba et al. 2025 |
| FRA05 | MWN03-E_E2 | domesticus | Mont St Michel | North France | SAMN38747388 | ENA | 48.636 | -1.511 | Agwamba et al. 2025 |
| GGY01 | MWN03-F_1060 | domesticus | Guernsey | Guernsey | SAMN38747389 | ENA | 49.450 | -2.580 | Agwamba et al. 2025 |
| ITA01 | MWN01I_1024 | domesticus | Gremiasco | Northern Italy | SAMN38747348 | ENA | 44.850 | 9.110 | Agwamba et al. 2025 |
| ITA02 | MWN01J_1029 | domesticus | Ronco | Northern Italy | SAMN38747349 | ENA | 44.605 | 8.955 | Agwamba et al. 2025 |
| ITA03 | MWN01K_1032 | domesticus | Menconico | Northern Italy | SAMN38747350 | ENA | 44.790 | 9.280 | Agwamba et al. 2025 |
| ITA04 | MWN01L_1036 | domesticus | Canova | Northern Italy | SAMN38747351 | ENA | 44.563 | 9.293 | Agwamba et al. 2025 |
| ITA05 | MWN01M_1204 | domesticus | Region Campania, Policastro | Southern Italy | SAMN38747352 | ENA | 40.073 | 15.486 | Agwamba et al. 2025 |
| ITA06 | MWN01N_1206 | domesticus | Region Campania, Policastro | Southern Italy | SAMN38747353 | ENA | 40.073 | 15.486 | Agwamba et al. 2025 |
| ITA07 | MWN01O_1208 | domesticus | Sicily, 6 km S of Milazzo, Olivarella | Southern Italy | SAMN38747354 | ENA | 38.161 | 15.262 | Agwamba et al. 2025 |
| ITA08 | MWN01P_1215 | domesticus | Sicily, 6 km S of Milazzo, Olivarella | Southern Italy | SAMN38747355 | ENA | 38.161 | 15.262 | Agwamba et al. 2025 |
| PRT01 | MWN02A_PT22 | domesticus | Lagos | Portugal | SAMN38747364 | ENA | 37.102 | -8.674 | Agwamba et al. 2025 |
| PRT02 | MWN02B_PT35 | domesticus | SetÃºbal | Portugal | SAMN38747365 | ENA | 38.524 | -8.888 | Agwamba et al. 2025 |

| | | | | | | | | | |
|---|---|---|---|---|---|---|---|---|---|
| PRT03 | MWN02C_PT49 | domesticus | Sines | Portugal | SAMN38747366 | ENA | 37.956 | -8.869 | Agwamba et al. 2025 |
| PRT04 | MWN02D_PT51 | domesticus | Vila Nova de Milfontes | Portugal | SAMN38747367 | ENA | 37.727 | -8.782 | Agwamba et al. 2025 |
| PRT05 | MWN02E_PT57 | domesticus | Figueira da Foz | Portugal | SAMN38747368 | ENA | 40.150 | -8.861 | Agwamba et al. 2025 |
| PRT06 | MWN02F_PT60 | domesticus | Vila Franca de Xira | Portugal | SAMN38747369 | ENA | 38.956 | -8.989 | Agwamba et al. 2025 |
| PRT07 | MWN02G_PT64 | domesticus | Viana do Castelo | Portugal | SAMN38747370 | ENA | 41.694 | -8.834 | Agwamba et al. 2025 |
| PRT08 | MWN02H_PT68 | domesticus | Porto | Portugal | SAMN38747371 | ENA | 41.157 | -8.629 | Agwamba et al. 2025 |
| PRT09 | MWN02I_PT69 | domesticus | Peniche | Portugal | SAMN38747372 | ENA | 39.355 | -9.381 | Agwamba et al. 2025 |
| PRT10 | MWN02J_PT81 | domesticus | Tavira | Portugal | SAMN38747373 | ENA | 37.125 | -7.649 | Agwamba et al. 2025 |
| SCT01 | MWN01S_1318 | domesticus | Ribigill, Sutherland | Scotland (North UK) | SAMN38747358 | ENA | 58.515 | -4.430 | Agwamba et al. 2025 |
| SCT02 | MWN01T_1319 | domesticus | Ribigill, Sutherland | Scotland (North UK) | SAMN38747359 | ENA | 58.515 | -4.430 | Agwamba et al. 2025 |
| SCT03 | MWN01U_1320 | domesticus | Ribigill, Sutherland | Scotland (North UK) | SAMN38747360 | ENA | 58.515 | -4.430 | Agwamba et al. 2025 |
| SCT04 | MWN01V_1321 | domesticus | Ribigill, Sutherland | Scotland (North UK) | SAMN38747361 | ENA | 58.515 | -4.430 | Agwamba et al. 2025 |
| SCT05 | MWN01W_1323 | domesticus | Ribigill, Sutherland | Scotland (North UK) | SAMN38747362 | ENA | 58.515 | -4.430 | Agwamba et al. 2025 |
| SCT06 | MWN01X_1324 | domesticus | Ribigill, Sutherland | Scotland (North UK) | SAMN38747363 | ENA | 58.515 | -4.430 | Agwamba et al. 2025 |
| SCT07 | MWN03-G_121 | domesticus | Crook of Devon, Perthshire | Scotland (South UK) | SAMN38747390 | ENA | 56.163 | -3.625 | Agwamba et al. 2025 |
| SCT08 | MWN03-H_593 | domesticus | Dumfries | Scotland (South UK) | SAMN38747391 | ENA | 55.070 | -3.605 | Agwamba et al. 2025 |
| SCT09 | MWN03-J_693 | domesticus | Phantassie, East Lothian | Scotland (South UK) | SAMN38747393 | ENA | 55.990 | -2.645 | Agwamba et al. 2025 |
| SCT10 | MWN03-N_JBS74 | domesticus | Doune, Perthshire | Scotland (South UK) | SAMN38747396 | ENA | 56.186 | -4.055 | Agwamba et al. 2025 |
| SCT11 | MWN03-Q_JBS41 | domesticus | Castle Stuart, Inverness | Scotland (South UK) | SAMN38747398 | ENA | 57.517 | -4.065 | Agwamba et al. 2025 |
| WAL01 | MWN03-K_1172 | domesticus | Cardiff | Wales (South UK) | SAMN38747394 | ENA | 51.481 | -3.179 | Agwamba et al. 2025 |
| FR101 | ERS1403249 | domesticus | Livradois-Forez | Central France | SAMEA4504070 | ENA | 45.603 | 3.550 | Davies (2015) PhD thesis |
| FR211 | ERS1403250 | domesticus | Livradois-Forez | Central France | SAMEA4504071 | ENA | 45.603 | 3.550 | Davies (2015) PhD thesis |
| FR218 | ERS1403251 | domesticus | Livradois-Forez | Central France | SAMEA4504072 | ENA | 45.603 | 3.550 | Davies (2015) PhD thesis |
| FR227 | ERS1403252 | domesticus | Livradois-Forez | Central France | SAMEA4504073 | ENA | 45.603 | 3.550 | Davies (2015) PhD thesis |
| FR231 | ERS1403253 | domesticus | Livradois-Forez | Central France | SAMEA4504074 | ENA | 45.603 | 3.550 | Davies (2015) PhD thesis |
| FR234 | ERS1403254 | domesticus | Livradois-Forez | Central France | SAMEA4504075 | ENA | 45.603 | 3.550 | Davies (2015) PhD thesis |
| FR236 | ERS1403255 | domesticus | Livradois-Forez | Central France | SAMEA4504076 | ENA | 45.603 | 3.550 | Davies (2015) PhD thesis |
| FR246 | ERS1403256 | domesticus | Livradois-Forez | Central France | SAMEA4504077 | ENA | 45.603 | 3.550 | Davies (2015) PhD thesis |
| FR303 | ERS1403257 | domesticus | Livradois-Forez | Central France | SAMEA4504078 | ENA | 45.603 | 3.550 | Davies (2015) PhD thesis |
| FR310 | ERS1403258 | domesticus | Livradois-Forez | Central France | SAMEA4504079 | ENA | 45.603 | 3.550 | Davies (2015) PhD thesis |
| FR311 | ERS1403259 | domesticus | Livradois-Forez | Central France | SAMEA4504080 | ENA | 45.603 | 3.550 | Davies (2015) PhD thesis |
| FR313 | ERS1403260 | domesticus | Livradois-Forez | Central France | SAMEA4504081 | ENA | 45.603 | 3.550 | Davies (2015) PhD thesis |
| FR314 | ERS1403261 | domesticus | Livradois-Forez | Central France | SAMEA4504082 | ENA | 45.603 | 3.550 | Davies (2015) PhD thesis |
| FR327 | ERS1403262 | domesticus | Livradois-Forez | Central France | SAMEA4504083 | ENA | 45.603 | 3.550 | Davies (2015) PhD thesis |
| FR329 | ERS1403263 | domesticus | Livradois-Forez | Central France | SAMEA4504084 | ENA | 45.603 | 3.550 | Davies (2015) PhD thesis |
| FR330 | ERS1403264 | domesticus | Livradois-Forez | Central France | SAMEA4504085 | ENA | 45.603 | 3.550 | Davies (2015) PhD thesis |
| FR334 | ERS1403265 | domesticus | Livradois-Forez | Central France | SAMEA4504086 | ENA | 45.603 | 3.550 | Davies (2015) PhD thesis |
| FR34 | ERS1403246 | domesticus | Livradois-Forez | Central France | SAMEA4504067 | ENA | 45.603 | 3.550 | Davies (2015) PhD thesis |
| FR44 | ERS1403247 | domesticus | Livradois-Forez | Central France | SAMEA4504068 | ENA | 45.603 | 3.550 | Davies (2015) PhD thesis |
| FR54 | ERS1403248 | domesticus | Livradois-Forez | Central France | SAMEA4504069 | ENA | 45.603 | 3.550 | Davies (2015) PhD thesis |
| EST01 | MG3044 | musculus | Tallinn | Estonia | SAMD00271627 | ENA | 59.437 | 24.745 | Fujiwara et al. 2022 |
| IRN06 | MG0417 | musculus | Mashhad | Iran | SAMD00271593 | ENA | 36.300 | 59.600 | Fujiwara et al. 2022 |
| KAZ01 | HS1464 | musculus | Aktobe | Western Kazakhstan | SAMD00271564 | ENA | 50.283 | 57.167 | Fujiwara et al. 2022 |
| UKR01 | MG3066 | musculus | Donetsk | Ukraine | SAMD00271631 | ENA | 48.003 | 37.805 | Fujiwara et al. 2022 |
| AFG1 | ERS1180808 | musculus | Afghanistan - 7 | Afghanistan | SAMEA4009698 | ENA | 36.707 | 67.212 | Harr et al. 2016 |

| | | | | | | | | | |
|---|---|---|---|---|---|---|---|---|---|
| AFG2 | ERS1180809 | musculus | Afghanistan - 7 | Afghanistan | SAMEA4009699 | ENA | 36.707 | 67.212 | Harr et al. 2016 |
| AFG3 | ERS1180810 | musculus | Afghanistan - 7 | Afghanistan | SAMEA4009700 | ENA | 36.707 | 67.212 | Harr et al. 2016 |
| AFG4 | ERS1180811 | musculus | Afghanistan - 7 | Afghanistan | SAMEA4009701 | ENA | 36.707 | 67.212 | Harr et al. 2016 |
| AFG5 | ERS1180812 | musculus | Afghanistan - 7 | Afghanistan | SAMEA4009702 | ENA | 36.707 | 67.212 | Harr et al. 2016 |
| AFG6 | ERS1180813 | musculus | Afghanistan - 7 | Afghanistan | SAMEA4009703 | ENA | 36.707 | 67.212 | Harr et al. 2016 |
| CZE1 | ERS957496 | musculus | Czech Republic - 5 | Czech Republic | SAMEA3650347 | ENA | 49.118 | 16.182 | Harr et al. 2016 |
| CZE2 | ERS957497 | musculus | Czech Republic - 5 | Czech Republic | SAMEA3650348 | ENA | 49.118 | 16.182 | Harr et al. 2016 |
| CZE3 | ERS957498 | musculus | Czech Republic - 5 | Czech Republic | SAMEA3650349 | ENA | 49.118 | 16.182 | Harr et al. 2016 |
| CZE4 | ERS957499 | musculus | Czech Republic - 5 | Czech Republic | SAMEA3650350 | ENA | 49.118 | 16.182 | Harr et al. 2016 |
| CZE5 | ERS957500 | musculus | Czech Republic - 5 | Czech Republic | SAMEA3650351 | ENA | 49.118 | 16.182 | Harr et al. 2016 |
| CZE6 | ERS957501 | musculus | Czech Republic - 5 | Czech Republic | SAMEA3650352 | ENA | 49.118 | 16.182 | Harr et al. 2016 |
| CZE7 | ERS957502 | musculus | Czech Republic - 5 | Czech Republic | SAMEA3650353 | ENA | 49.118 | 16.182 | Harr et al. 2016 |
| CZE8 | ERS957503 | musculus | Czech Republic - 5 | Czech Republic | SAMEA3650354 | ENA | 49.118 | 16.182 | Harr et al. 2016 |
| FRA1 | ERS739386 | domesticus | France - 1 | N. Central France | SAMEA3403369 | ENA | 48.857 | 2.335 | Harr et al. 2016 |
| FRA2 | ERS739387 | domesticus | France - 1 | N. Central France | SAMEA3403370 | ENA | 48.857 | 2.335 | Harr et al. 2016 |
| FRA3 | ERS739388 | domesticus | France - 1 | N. Central France | SAMEA3403371 | ENA | 48.857 | 2.335 | Harr et al. 2016 |
| FRA4 | ERS739381 | domesticus | France - 1 | N. Central France | SAMEA3403364 | ENA | 48.857 | 2.335 | Harr et al. 2016 |
| FRA5 | ERS739383 | domesticus | France - 1 | N. Central France | SAMEA3403366 | ENA | 48.857 | 2.335 | Harr et al. 2016 |
| FRA6 | ERS739384 | domesticus | France - 1 | N. Central France | SAMEA3403367 | ENA | 48.857 | 2.335 | Harr et al. 2016 |
| FRA7 | ERS739385 | domesticus | France - 1 | N. Central France | SAMEA3403368 | ENA | 48.857 | 2.335 | Harr et al. 2016 |
| FRA8 | ERS739382 | domesticus | France - 1 | N. Central France | SAMEA3403365 | ENA | 48.857 | 2.335 | Harr et al. 2016 |
| GER1 | ERS739373 | domesticus | Germany - 2 | Germany | SAMEA3403356 | ENA | 50.720 | 6.921 | Harr et al. 2016 |
| GER2 | ERS739379 | domesticus | Germany - 2 | Germany | SAMEA3403362 | ENA | 50.720 | 6.921 | Harr et al. 2016 |
| GER3 | ERS739376 | domesticus | Germany - 2 | Germany | SAMEA3403359 | ENA | 50.720 | 6.921 | Harr et al. 2016 |
| GER4 | ERS739374 | domesticus | Germany - 2 | Germany | SAMEA3403357 | ENA | 50.720 | 6.921 | Harr et al. 2016 |
| GER5 | ERS739375 | domesticus | Germany - 2 | Germany | SAMEA3403358 | ENA | 50.720 | 6.921 | Harr et al. 2016 |
| GER6 | ERS739377 | domesticus | Germany - 2 | Germany | SAMEA3403360 | ENA | 50.720 | 6.921 | Harr et al. 2016 |
| GER7 | ERS739380 | domesticus | Germany - 2 | Germany | SAMEA3403363 | ENA | 50.720 | 6.921 | Harr et al. 2016 |
| GER8 | ERS739378 | domesticus | Germany - 2 | Germany | SAMEA3403361 | ENA | 50.720 | 6.921 | Harr et al. 2016 |
| HEL1 | ERS739725 | domesticus | Germany - 3 | Heligoland | SAMEA3416740 | ENA | 54.183 | 7.885 | Harr et al. 2016 |
| HEL2 | ERS739726 | domesticus | Germany - 3 | Heligoland | SAMEA3416741 | ENA | 54.183 | 7.885 | Harr et al. 2016 |
| HEL3 | ERS739727 | domesticus | Germany - 3 | Heligoland | SAMEA3416742 | ENA | 54.183 | 7.885 | Harr et al. 2016 |
| IRA1 | ERS739396 | domesticus | Iran - 4 | Iran | SAMEA3403379 | ENA | 31.527 | 49.747 | Harr et al. 2016 |
| IRA2 | ERS739395 | domesticus | Iran - 4 | Iran | SAMEA3403378 | ENA | 31.527 | 49.747 | Harr et al. 2016 |
| IRA3 | ERS739393 | domesticus | Iran - 4 | Iran | SAMEA3403376 | ENA | 31.527 | 49.747 | Harr et al. 2016 |
| IRA4 | ERS739394 | domesticus | Iran - 4 | Iran | SAMEA3403377 | ENA | 31.527 | 49.747 | Harr et al. 2016 |
| IRA5 | ERS739389 | domesticus | Iran - 4 | Iran | SAMEA3403372 | ENA | 31.527 | 49.747 | Harr et al. 2016 |
| IRA6 | ERS739390 | domesticus | Iran - 4 | Iran | SAMEA3403373 | ENA | 31.527 | 49.747 | Harr et al. 2016 |
| IRA7 | ERS739391 | domesticus | Iran - 4 | Iran | SAMEA3403374 | ENA | 31.527 | 49.747 | Harr et al. 2016 |
| IRA8 | ERS739392 | domesticus | Iran - 4 | Iran | SAMEA3403375 | ENA | 31.527 | 49.747 | Harr et al. 2016 |
| KAZ1 | ERS957504 | musculus | Kazhakstan - 6 | Eastern Kazakhstan | SAMEA3650355 | ENA | 43.238 | 76.842 | Harr et al. 2016 |
| KAZ2 | ERS957505 | musculus | Kazhakstan - 6 | Eastern Kazakhstan | SAMEA3650356 | ENA | 43.238 | 76.842 | Harr et al. 2016 |
| KAZ3 | ERS957506 | musculus | Kazhakstan - 6 | Eastern Kazakhstan | SAMEA3650357 | ENA | 43.238 | 76.842 | Harr et al. 2016 |
| KAZ4 | ERS957507 | musculus | Kazhakstan - 6 | Eastern Kazakhstan | SAMEA3650358 | ENA | 43.238 | 76.842 | Harr et al. 2016 |
| KAZ5 | ERS957508 | musculus | Kazhakstan - 6 | Eastern Kazakhstan | SAMEA3650359 | ENA | 43.238 | 76.842 | Harr et al. 2016 |

| | | | | | | | | | | |
|---|---|---|---|---|---|---|---|---|---|---|
| KAZ6 | ERS957509 | musculus | Kazhakstan - 6 | | Eastern Kazakhstan | SAMEA3650360 | ENA | 43.238 | 76.842 | Harr et al. 2016 |
| KAZ7 | ERS957510 | musculus | Kazhakstan - 6 | | Eastern Kazakhstan | SAMEA3650361 | ENA | 43.238 | 76.842 | Harr et al. 2016 |
| KAZ8 | ERS957511 | musculus | Kazhakstan - 6 | | Eastern Kazakhstan | SAMEA3650362 | ENA | 43.238 | 76.842 | Harr et al. 2016 |

#### Table S2. Metadata for previously published mtDNA sequences.

Previously published house mouse mitochondrial sequences (Bonhomme *et al.* 2011; García-Rodríguez *et al.* 2021; Jones *et al.* 2011; Jones *et al.* 2012; Jones *et al.* 2010; Li *et al.* 2021; Prager *et al.* 1993; Prager *et al.* 1996; Searle *et al.* 2009).

| Source | Locality | Region | Country | Latitude | Longitude | Modern/ancient | N | Haplotype | Accession | Clade |
|---|---|---|---|---|---|---|---|---|---|---|
| Bonhomme et al. 2010 | Keshet | NEAS | Israel | 32.980 | 35.810 | modern | 1 | 1_NEASISR_538 | rspb20101228supp2 | 1 |
| Bonhomme et al. 2010 | WestAnatolia | FCR | Turkey | 39.000 | 29.000 | modern | 1 | 1_FCRWAN_848 | rspb20101228supp2 | 1 |
| Bonhomme et al. 2010 | BlackSeaCoast | AMI | Turkey | 41.200 | 35.000 | modern | 1 | 1_AMIBSC_823 | rspb20101228supp2 | 1 |
| Bonhomme et al. 2010 | Lemesos | CYP | Cyprus | 34.750 | 32.960 | modern | 1 | 1_CYPCYP_198 | rspb20101228supp2 | 1 |
| Bonhomme et al. 2010 | Zakinthos | EUE | Greece | 37.790 | 20.900 | modern | 1 | 1_EUEGRE_462 | rspb20101228supp2 | 1 |
| Bonhomme et al. 2010 | Sede Boger | NEAS | Israel | 31.250 | 34.800 | modern | 1 | 2_NEASISR_545 | rspb20101228supp2 | 2 |
| Bonhomme et al. 2010 | WestAnatolia | FCR | Turkey | 39.000 | 29.000 | modern | 1 | 2_FCRWAN_854 | rspb20101228supp2 | 2 |
| Bonhomme et al. 2010 | BlackSeaCoast | AMI | Turkey | 41.200 | 35.000 | modern | 1 | 2_AMIBSC_846 | rspb20101228supp2 | 2 |
| Bonhomme et al. 2010 | Adjaria | AMI | Georgia | 42.000 | 43.500 | modern | 1 | 2_AMIGEO_451 | rspb20101228supp2 | 2 |
| Bonhomme et al. 2010 | Lemesos | CYP | Cyprus | 34.750 | 32.960 | modern | 1 | 2_CYPCYP_197 | rspb20101228supp2 | 2 |
| Bonhomme et al. 2010 | Amchit | NEAN | Lebanon | 34.160 | 35.750 | modern | 1 | 3_NEANLBN_638 | rspb20101228supp2 | 3 |
| Bonhomme et al. 2010 | Damas | NEAN | Syria | 33.510 | 36.290 | modern | 1 | 3_NEANSYR_774 | rspb20101228supp2 | 3 |
| Bonhomme et al. 2010 | WestAnatolia | FCR | Turkey | 39.000 | 29.000 | modern | 1 | 3_FCRWAN_852 | rspb20101228supp2 | 3 |
| Bonhomme et al. 2010 | Ahvaz | FCR | Iran | 31.800 | 48.500 | modern | 1 | 3_FCRSWI_494 | rspb20101228supp2 | 3 |
| Bonhomme et al. 2010 | Hamadan | AMI | Iran | 34.800 | 48.500 | modern | 1 | 3_AMINWI_466 | rspb20101228supp2 | 3 |
| Bonhomme et al. 2010 | Bandar-Abbas | MEA | Iran | 27.160 | 56.330 | modern | 1 | 4_MEASEI_535 | rspb20101228supp2 | 4 |
| Bonhomme et al. 2010 | Hamadan | AMI | Iran | 34.800 | 48.500 | modern | 1 | 4_AMINWI_472 | rspb20101228supp2 | 4 |
| Bonhomme et al. 2010 | CentEastAnat | AMI | Turkey | 39.000 | 38.000 | modern | 1 | 4_AMICEA_875 | rspb20101228supp2 | 4 |
| Bonhomme et al. 2010 | Lemesos | CYP | Cyprus | 34.750 | 32.960 | modern | 1 | 4_CYPCYP_199 | rspb20101228supp2 | 4 |
| Bonhomme et al. 2010 | Zadar | EUW | Croatia | 44.120 | 15.230 | modern | 1 | 4_EUWHRV_463 | rspb20101228supp2 | 4 |
| Bonhomme et al. 2010 | Cassino | EUW | Italy | 41.490 | 13.830 | modern | 1 | 5_EUWITA_559 | rspb20101228supp2 | 5 |
| Bonhomme et al. 2010 | Lagos | EUW | Portugal | 37.100 | -8.670 | modern | 1 | 5_EUWPOR_1038 | rspb20101228supp2 | 5 |
| Bonhomme et al. 2010 | Sfax | AFNE | Tunisia | 34.740 | 10.760 | modern | 1 | 5_AFNETUN_794 | rspb20101228supp2 | 5 |
| Bonhomme et al. 2010 | Sfax | AFNE | Tunisia | 34.740 | 10.760 | modern | 1 | 5_AFNETUN_795 | rspb20101228supp2 | 5 |
| Bonhomme et al. 2010 | MSaken | AFNE | Tunisia | 35.740 | 10.580 | modern | 1 | 5_AFNETUN_802 | rspb20101228supp2 | 5 |
| Bonhomme et al. 2010 | Amchit | NEAN | Lebanon | 34.160 | 35.750 | modern | 1 | 6_NEANLBN_624 | rspb20101228supp2 | 6 |
| Bonhomme et al. 2010 | Hama | NEAN | Syria | 35.190 | 37.210 | modern | 1 | 6_NEANSYR_777 | rspb20101228supp2 | 6 |
| Bonhomme et al. 2010 | WestAnatolia | FCR | Turkey | 39.000 | 29.000 | modern | 1 | 6_FCRWAN_849 | rspb20101228supp2 | 6 |
| Bonhomme et al. 2010 | Pyrgos | CYP | Cyprus | 34.740 | 33.180 | modern | 1 | 6_CYPCYP_214 | rspb20101228supp2 | 6 |
| Bonhomme et al. 2010 | Karnobat | EUE | Bulgaria | 42.700 | 26.980 | modern | 1 | 6_EUEBGR_6 | rspb20101228supp2 | 6 |
| Bonhomme et al. 2010 | Jbeil | NEAN | Lebanon | 34.200 | 35.750 | modern | 1 | 7_NEANLBN_625 | rspb20101228supp2 | 7 |
| Bonhomme et al. 2010 | Sede Boger | NEAS | Israel | 31.250 | 34.800 | modern | 1 | 7_NEASISR_547 | rspb20101228supp2 | 7 |
| Bonhomme et al. 2010 | SouthAnaolia | FCR | Turkey | 37.000 | 35.000 | modern | 1 | 7_FCRSAN_893 | rspb20101228supp2 | 7 |
| Bonhomme et al. 2010 | Ahvaz | FCR | Iran | 31.800 | 48.500 | modern | 1 | 7_FCRSWI_511 | rspb20101228supp2 | 7 |
| Bonhomme et al. 2010 | Lozarevo | EUE | Bulgaria | 43.250 | 26.980 | modern | 1 | 7_EUEBGR_12 | rspb20101228supp2 | 7 |
| Bonhomme et al. 2010 | BetNir | NEAS | Israel | 31.700 | 34.800 | modern | 1 | 8_NEASISR_546 | rspb20101228supp2 | 8 |

| | | | | | | | | | | |
|---|---|---|---|---|---|---|---|---|---|---|
| Bonhomme et al. 2010 | Cittaducale | EUW | Italy | 42.390 | 12.950 | modern | 1 | 8_EUWITA_610 | rspb20101228supp2 | 8 |
| Bonhomme et al. 2010 | Mallorca | EUW | Spain | 39.620 | 2.980 | modern | 1 | 8_EUWESP_330 | rspb20101228supp2 | 8 |
| Bonhomme et al. 2010 | Berlin | EUW | Germany | 52.520 | 13.410 | modern | 1 | 8_EUWDEU_235 | rspb20101228supp2 | 8 |
| Bonhomme et al. 2010 | BritIsl.14 | EUN | United Kingdom | 54.000 | -3.000 | modern | 1 | 8_EUNBRI_417 | rspb20101228supp2 | 8 |
| Bonhomme et al. 2010 | SouthAnatolia | FCR | Turkey | 37.000 | 35.000 | modern | 1 | 9_FCRSAN_897 | rspb20101228supp2 | 9 |
| Bonhomme et al. 2010 | Ahvaz | FCR | Iran | 31.800 | 48.500 | modern | 1 | 9_FCRSWI_490 | rspb20101228supp2 | 9 |
| Bonhomme et al. 2010 | Bandar-Abbas | MEA | Iran | 27.160 | 56.330 | modern | 1 | 9_MEASEI_531 | rspb20101228supp2 | 9 |
| Bonhomme et al. 2010 | BlackSeaCoast | AMI | Turkey | 41.200 | 35.000 | modern | 1 | 9_AMIBSC_821 | rspb20101228supp2 | 9 |
| Bonhomme et al. 2010 | Post Geri | CYP | Cyprus | 34.720 | 32.740 | modern | 1 | 9_CYPCYP_212 | rspb20101228supp2 | 9 |
| Bonhomme et al. 2010 | Jbeil | NEAN | Lebanon | 34.200 | 35.750 | modern | 1 | 10_NEANLBN_630 | rspb20101228supp2 | 10 |
| Bonhomme et al. 2010 | Hama | NEAN | Syria | 35.190 | 37.210 | modern | 1 | 10_NEANSYR_776 | rspb20101228supp2 | 10 |
| Bonhomme et al. 2010 | Keshet | NEAS | Israel | 32.980 | 35.810 | modern | 1 | 10_NEASISR_539 | rspb20101228supp2 | 10 |
| Bonhomme et al. 2010 | SouthAnatolia | FCR | Turkey | 37.000 | 35.000 | modern | 1 | 10_FCRSAN_898 | rspb20101228supp2 | 10 |
| Bonhomme et al. 2010 | Ahvaz | FCR | Iran | 31.800 | 48.500 | modern | 1 | 10_FCRSWI_488 | rspb20101228supp2 | 10 |
| Bonhomme et al. 2010 | Chirakskaia | AMI | Georgia | 41.300 | 46.430 | modern | 1 | 11_AMIGEO_449 | rspb20101228supp2 | 11 |
| Bonhomme et al. 2010 | Thebes | EUE | Greece | 38.320 | 23.320 | modern | 1 | 11_EUEGRE_455 | rspb20101228supp2 | 11 |
| Bonhomme et al. 2010 | Portugal | EUW | Portugal | 39.500 | -8.000 | modern | 1 | 11_EUWPOR_939 | rspb20101228supp2 | 11 |
| Bonhomme et al. 2010 | Koeln | EUW | Germany | 50.940 | 6.960 | modern | 1 | 11_EUWDEU_242 | rspb20101228supp2 | 11 |
| Bonhomme et al. 2010 | Gigean | EUW | France | 43.500 | 3.710 | modern | 1 | 11_EUWFRA_341 | rspb20101228supp2 | 11 |
| García-Rodríguez et al. 2021 | Potterne | Wiltshire | United Kingdom | 51.329 | -2.006 | ancient | 1 | OG02 | MW459973 | E |
| García-Rodríguez et al. 2021 | Potterne | Wiltshire | United Kingdom | 51.329 | -2.006 | ancient | 1 | OG03 | MW459974 | E |
| García-Rodríguez et al. 2021 | Potterne | Wiltshire | United Kingdom | 51.329 | -2.006 | ancient | 1 | OG04 | MW459975 | E |
| García-Rodríguez et al. 2021 | Potterne | Wiltshire | United Kingdom | 51.329 | -2.006 | ancient | 1 | OG07 | MW459976 | E |
| García-Rodríguez et al. 2021 | Battlesbury Bowl | Wiltshire | United Kingdom | 51.196 | -2.177 | ancient | 1 | OG08 | MW459977 | E |
| García-Rodríguez et al. 2021 | Battlesbury Bowl | Wiltshire | United Kingdom | 51.196 | -2.177 | ancient | 1 | OG09 | MW459978 | D1 |
| García-Rodríguez et al. 2021 | Battlesbury Bowl | Wiltshire | United Kingdom | 51.196 | -2.177 | ancient | 1 | OG10 | MW459979 | D1 |
| García-Rodríguez et al. 2021 | Potterne | Wiltshire | United Kingdom | 51.329 | -2.006 | ancient | 1 | OG01 | MW459980 | unassigned/ambiguous |
| Jones et al. 2010 | Korgen, Hemnes, Nordland | NA | Norway | 66.077 | 13.815 | modern | 1 | NKo1 | HQ241731.1 | F |
| Jones et al. 2010 | Gimmeland, Bergen, Hordaland | NA | Norway | 60.300 | 5.400 | modern | 2 | NGm1 | HQ241732.1 | F |
| Jones et al. 2010 | Melskardet, Ørland, Sør-Trøndelag | NA | Norway | 63.700 | 9.650 | modern | 1 | NMe1 | HQ241733.1 | F |
| Jones et al. 2010 | Vinstra, Nord-Fron, Oppland | NA | Norway | 61.595 | 9.752 | modern | 5 | NMe1 | HQ241733.1 | F |
| Jones et al. 2010 | Mosenget, Os, Hedmark | NA | Norway | 62.500 | 11.220 | modern | 1 | NMo2 | HQ241734.1 | F |
| Jones et al. 2010 | Brekka, Ås, Oslo and Akershus | NA | Norway | 59.660 | 10.780 | modern | 1 | NAs1 | HQ241735.1 | D1 |
| Jones et al. 2010 | Steindal, Lillesand, Aust-Agder | NA | Norway | 58.250 | 8.380 | modern | 3 | NAs1 | HQ241735.1 | D1 |
| Jones et al. 2010 | Starrkärr, Upastorp, Västergötland | NA | Sweden | 57.900 | 12.020 | modern | 1 | NAs1 | HQ241735.1 | D1 |

| | | | | | | | | | | |
|---|---|---|---|---|---|---|---|---|---|---|
| Jones et al. 2010 | Nedrevoll, Ørskog, Møre and Romsdal | NA | Norway | 62.480 | 6.820 | modern | 2 | NDo1 | HQ241736.1 | D1 |
| Jones et al. 2010 | Døving, Norddal, Møre and Romsdal | NA | Norway | 62.300 | 7.250 | modern | 3 | NDo1 | HQ241736.1 | D1 |
| Jones et al. 2010 | Muri, Norddal, Møre and Romsdal | NA | Norway | 62.300 | 7.260 | modern | 3 | NDo1 | HQ241736.1 | D1 |
| Jones et al. 2010 | Gurholt, Siljan, Telemark | NA | Norway | 59.290 | 9.720 | modern | 1 | NEn1 | HQ241737.1 | D1 |
| Jones et al. 2010 | Engelstad, Siljan, Telemark | NA | Norway | 59.280 | 9.710 | modern | 1 | NEn1 | HQ241737.1 | D1 |
| Jones et al. 2010 | Gjøsund, Giske, Møre and Romsdal | NA | Norway | 62.500 | 6.050 | modern | 2 | NGs1 | HQ241738.1 | D |
| Jones et al. 2010 | Haugerud, Nittedal, Oslo and Akershus | NA | Norway | 60.050 | 10.870 | modern | 1 | NNi1 | HQ241739.1 | D1 |
| Jones et al. 2010 | Berg, Hof, Vestfold | NA | Norway | 59.530 | 10.080 | modern | 1 | NBg4 | HQ241740.1 | D1 |
| Jones et al. 2010 | Borhaug, Lista, Vest-Agder | NA | Norway | 58.100 | 6.590 | modern | 1 | NBh3 | HQ241741.1 | D1 |
| Jones et al. 2010 | Borhaug, Lista, Vest-Agder | NA | Norway | 58.100 | 6.590 | modern | 1 | NBh4 | HQ241742.1 | D1 |
| Jones et al. 2010 | Ytri, Luster, Sogn and Fjordane | NA | Norway | 61.490 | 7.600 | modern | 4 | NYt1 | HQ241743.1 | D1 |
| Jones et al. 2010 | Tjøtta, Alstahaug, Nordland | NA | Norway | 65.824 | 12.426 | modern | 1 | NTj1 | HQ241744.1 | F |
| Jones et al. 2010 | Kjetså, Evje og Hornnes, Aust-Agder | NA | Norway | 58.500 | 7.770 | modern | 1 | NKj1 | HQ241745.1 | E |
| Jones et al. 2010 | Nordfjordeid, Eid, Sogn and Fjordane | NA | Norway | 61.906 | 5.991 | modern | 2 | NNo1 | HQ241746.1 | unassigned |
| Jones et al. 2010 | Tobøl, Eidskog, Hedmark | NA | Norway | 59.980 | 12.130 | modern | 1 | NTo1 | HQ241747.1 | D1 |
| Jones et al. 2010 | Tromsø, Troms | NA | Norway | 69.649 | 18.955 | modern | 4 | NTr1 | HQ241748.1 | D |
| Jones et al. 2010 | Andvågen, Vega island, Nordland | NA | Norway | 65.680 | 11.900 | modern | 1 | NVA1 | HQ241749.1 | E |
| Jones et al. 2010 | Brandsvika, Vega island, Nordland | NA | Norway | 65.670 | 11.910 | modern | 1 | NVA1 | HQ241749.1 | E |
| Jones et al. 2010 | Venstøp, Skien, Telemark | NA | Norway | 59.240 | 9.610 | modern | 3 | NVe2 | HQ241750.1 | D1 |
| Jones et al. 2010 | Ö Karsbo, Kalmar | NA | Sweden | 56.700 | 16.050 | modern | 1 | SKa1 | HQ241751.1 | D1 |
| Jones et al. 2010 | Lindsdal, Småland | NA | Sweden | 56.730 | 16.300 | modern | 1 | SLi1 | HQ241752.1 | D1 |
| Jones et al. 2010 | Öland, Småland | NA | Sweden | 56.700 | 16.650 | modern | 1 | SOl3 | HQ241753.1 | D1 |
| Jones et al. 2010 | Öland, Småland | NA | Sweden | 56.700 | 16.650 | modern | 1 | SOl4 | HQ241754.1 | D1 |
| Jones et al. 2010 | Ölands Skogsby, Öland, Småland | NA | Sweden | 56.620 | 16.500 | modern | 1 | SOl4 | HQ241754.1 | D1 |

| | | | | | | | | | | |
|---|---|---|---|---|---|---|---|---|---|---|
| Jones et al. 2010 | Ultuna, Uppsala | NA | Sweden | 59.810 | 17.650 | modern | 2 | SUI2 | HQ241755.1 | D1 |
| Jones et al. 2010 | Ultuna, Uppsala | NA | Sweden | 59.810 | 17.650 | modern | 1 | SUI3 | HQ241756.1 | D1 |
| Jones et al. 2011 | Posadas, Misiones | NA | Argentina | -27.362 | -55.901 | modern | 1 | Argentin.3 | GU384335 | E |
| Jones et al. 2011 | Playa del Hombre, Gran Canaria | NA | Canary Islands | 28.000 | -15.372 | modern | 1 | CanaryIsl.1 | GU384336 | unassigned |
| Jones et al. 2011 | Las Palmas, Gran Canaria | NA | Canary Islands | 28.124 | -15.436 | modern | 1 | CanaryIsl.2 | GU384337 | unassigned |
| Jones et al. 2011 | Los Llanos de Maria Rivera, Gran Canaria | NA | Canary Islands | 28.100 | -15.430 | modern | 1 | CanaryIsl.3 | GU384338 | unassigned |
| Jones et al. 2011 | Bafra Village, Magosa, Northern Cyprus | NA | Cyprus | 35.270 | 33.910 | modern | 1 | Cyprus.1 | GU384339 | unassigned |
| Jones et al. 2011 | Bafra Village, Magosa, Northern Cyprus | NA | Cyprus | 35.270 | 33.910 | modern | 1 | Cyprus.2 | GU384340 | unassigned |
| Jones et al. 2011 | Fiumifreddo, Calabria | NA | Italy | 38.195 | 15.779 | modern | 1 | ItF1 | GU384341 | unassigned |
| Jones et al. 2011 | Fiumifreddo, Calabria | NA | Italy | 38.195 | 15.779 | modern | 1 | ItF1 | GU384341 | unassigned |
| Jones et al. 2011 | Fiumifreddo, Calabria | NA | Italy | 38.195 | 15.779 | modern | 1 | ItF2 | GU384342 | unassigned |
| Jones et al. 2011 | Luxembourg | NA | Luxembourg | 49.612 | 6.132 | modern | 1 | Lux1 | GU384343 | unassigned |
| Jones et al. 2011 | Luxembourg | NA | Luxembourg | 49.612 | 6.132 | modern | 1 | Lux1 | GU384343 | unassigned |
| Jones et al. 2011 | Luxembourg | NA | Luxembourg | 49.612 | 6.132 | modern | 1 | Lux1 | GU384343 | unassigned |
| Jones et al. 2011 | Niamey | NA | Niger | 13.512 | 2.125 | modern | 1 | Niger431 | GU384344 | unassigned |
| Jones et al. 2011 | L'Espluga Calba, Barcelona | NA | Spain | 41.495 | 1.005 | modern | 1 | Barc.1 | GU384345 | unassigned |
| Jones et al. 2011 | Anglesola, Barcelona | NA | Spain | 41.657 | 1.083 | modern | 1 | Barc.2 | GU384346 | unassigned |
| Jones et al. 2011 | Sant Marti Sarroca, Barcelona | NA | Spain | 41.385 | 1.612 | modern | 1 | Barc.2 | GU384346 | unassigned |
| Jones et al. 2011 | Avinyonet del Penedes, Barcelona | NA | Spain | 41.361 | 1.776 | modern | 1 | Barc.3 | GU384347 | unassigned |
| Jones et al. 2011 | Sant Sadurni d'Anoia, Barcelona | NA | Spain | 41.425 | 1.786 | modern | 1 | Barc.3 | GU384347 | unassigned |
| Jones et al. 2011 | Els Prats de Rei (Calaf), Barcelona | NA | Spain | 41.706 | 1.542 | modern | 1 | Barc.4 | GU384348 | unassigned |
| Jones et al. 2011 | Sant Llorenc del Penedes, Barcelona | NA | Spain | 41.282 | 1.552 | modern | 1 | Barc.4 | GU384348 | unassigned |
| Jones et al. 2011 | Fulleda, Barcelona | NA | Spain | 41.464 | 1.024 | modern | 1 | Barc.5 | GU384349 | unassigned |
| Jones et al. 2011 | La Riera, Barcelona | NA | Spain | 41.183 | 1.360 | modern | 1 | Barc.6 | GU384350 | unassigned |
| Jones et al. 2011 | Sant Llorenc del Penedes, Barcelona | NA | Spain | 41.282 | 1.552 | modern | 1 | Barc.7 | GU384351 | unassigned |

| | | | | | | | | | | |
|---|---|---|---|---|---|---|---|---|---|---|
| Jones et al. 2011 | La Riera, Barcelona | NA | Spain | 41.183 | 1.360 | modern | 1 | Barc.8 | GU384352 | unassigned |
| Jones et al. 2011 | Valbona d'Anoia, Barcelona | NA | Spain | 41.520 | 1.708 | modern | 1 | Barc.9 | GU384353 | unassigned |
| Jones et al. 2011 | Viladecans, Barcelona | NA | Spain | 41.315 | 2.014 | modern | 1 | Barc.9 | GU384353 | unassigned |
| Jones et al. 2011 | Les Borges del Camp, Barcelona | NA | Spain | 41.171 | 1.020 | modern | 1 | Barc.10 | GU384354 | unassigned |
| Jones et al. 2011 | Garraf, Barcelona | NA | Spain | 41.254 | 1.902 | modern | 1 | Barc.12 | GU384356 | D |
| Jones et al. 2011 | La Riera, Barcelona | NA | Spain | 41.183 | 1.360 | modern | 1 | Barc.11 | GU384356 | unassigned |
| Jones et al. 2011 | Viladecans, Barcelona | NA | Spain | 41.315 | 2.014 | modern | 1 | Barc.13 | GU384357 | unassigned |
| Jones et al. 2011 | Santa Coloma de Queralt, Barcelona | NA | Spain | 41.532 | 1.383 | modern | 1 | Barc.14 | GU384358 | D1 |
| Jones et al. 2011 | Sant Sadurni d'Anoia, Barcelona | NA | Spain | 41.425 | 1.786 | modern | 1 | Barc.15 | GU384359 | unassigned |
| Jones et al. 2011 | Isla Meda Gran, southeast of Barcelona | NA | Spain | 42.047 | 3.224 | modern | 1 | Barc.16 | GU384360 | C |
| Jones et al. 2012 | Arbær, Reykjavik | NA | Iceland | 64.118 | -21.817 | modern | 1 | IRA1 | JQ692973 | E |
| Jones et al. 2012 | Breidholt, Reykjavik | NA | Iceland | 64.105 | -21.815 | modern | 1 | IRB1 | JQ692974 | F |
| Jones et al. 2012 | Öldugrof, Reykjavik | NA | Iceland | 64.130 | -21.790 | modern | 2 | U47430 | U47430 | E |
| Jones et al. 2012 | Saint Andrew's, Codroy, Newfoundland | NA | Canada | 47.773 | -59.271 | modern | 4 | U47431 | U47431 | E |
| Jones et al. 2012 | Searston, Codroy, Newfoundland | NA | Canada | 47.825 | -59.286 | modern | 5 | U47431 | U47431 | E |
| Jones et al. 2012 | Hofstaðir, Myvatnssveit | NA | Iceland | 65.612 | -17.163 | ancient | 1 | U47436 | U47436 | F |
| Jones et al. 2012 | Skutustadir, Myvatnssveit | NA | Iceland | 65.571 | -17.033 | ancient | 2 | U47436 | U47436 | F |
| Jones et al. 2012 | Hrísheimar, Myvatnssveit | NA | Iceland | 65.604 | -17.168 | ancient | 1 | U47436 | U47436 | F |
| Jones et al. 2012 | Sveigakot, Myvatnssveit | NA | Iceland | 65.580 | -17.030 | ancient | 1 | U47436 | U47436 | F |
| Jones et al. 2012 | Bolungarvik | NA | Iceland | 66.159 | -23.249 | modern | 3 | U47436 | U47436 | F |
| Jones et al. 2012 | Mosfellsbær | NA | Iceland | 64.166 | -21.695 | modern | 3 | U47436 | U47436 | F |
| Jones et al. 2012 | Keldur Institute, Reykjavik | NA | Iceland | 64.120 | -21.860 | modern | 5 | U47436 | U47436 | F |
| Jones et al. 2012 | Kópavogur | NA | Iceland | 64.112 | -21.912 | modern | 3 | U47436 | U47436 | F |
| Jones et al. 2012 | Smidshofdi, Reykjavik | NA | Iceland | 64.130 | -21.800 | modern | 1 | U47436 | U47436 | F |
| Jones et al. 2012 | Grafarvogur, Reykjavik | NA | Iceland | 64.130 | -21.780 | modern | 2 | U47436 | U47436 | F |
| Jones et al. 2012 | Naustabryggja, Reykjavik | NA | Iceland | 64.135 | -21.790 | modern | 1 | U47436 | U47436 | F |

| | | | | | | | | | | |
|---|---|---|---|---|---|---|---|---|---|---|
| Jones et al. 2012 | Heimaey, Westman Islands | NA | Iceland | 63.437 | -20.267 | modern | 4 | U47436 | U47436 | F |
| Jones et al. 2012 | Kalfafell, Sudursveit | NA | Iceland | 63.930 | -17.690 | modern | 4 | U47436 | U47436 | F |
| Jones et al. 2012 | Smyrlabjorg, Sudursveit | NA | Iceland | 64.050 | -16.180 | modern | 3 | U47436 | U47436 | F |
| Jones et al. 2012 | Reydarfjordur | NA | Iceland | 65.031 | -14.219 | modern | 5 | U47436 | U47436 | F |
| Jones et al. 2012 | Narsaq | NA | Greenland | 60.912 | -46.050 | modern | 2 | U47455 | U47455 | D1 |
| Li et al. 2021 | Aktobe | NA | Kazakhstan | 50.280 | 57.170 | modern | 1 | HS1464 | LC552859 | MUS-2 |
| Li et al. 2021 | Tomsk | NA | Russia | 56.500 | 84.980 | modern | 1 | HS3604 | LC552870 | D1 |
| Li et al. 2021 | Gorno-Altaysk | NA | Russia | 51.960 | 85.920 | modern | 1 | HS3605 | LC552871 | MUS-2 |
| Li et al. 2021 | Okha | NA | Russia | 53.590 | 142.950 | modern | 1 | HS3607 | LC552872 | C |
| Li et al. 2021 | Irkutsk | NA | Russia | 52.300 | 104.290 | modern | 1 | HS3608 | LC552873 | MUS-2 |
| Li et al. 2021 | Astrakhan | NA | Russia | 46.350 | 48.040 | modern | 1 | HS3612 | LC552874 | M1a3 |
| Li et al. 2021 | Mashhad | NA | Iran | 36.300 | 59.610 | modern | 1 | MG0417 | LC552888 | M1a4 |
| Li et al. 2021 | Urumqi | NA | China | 43.830 | 87.620 | modern | 1 | MG577 | LC552895 | M1a6 |
| Li et al. 2021 | Manasi | NA | China | 44.300 | 86.220 | modern | 1 | MG597 | LC552896 | MUS-2 |
| Li et al. 2021 | Aksu | NA | China | 41.170 | 80.260 | modern | 1 | MG0608 | LC552897 | M1a5 |
| Li et al. 2021 | Tacheng | NA | China | 46.750 | 82.980 | modern | 1 | MG611 | LC552898 | M1a6 |
| Li et al. 2021 | Kashi | NA | China | 39.470 | 75.990 | modern | 1 | MG0686 | LC552900 | M1a5 |
| Li et al. 2021 | Hotan | NA | China | 37.110 | 79.930 | modern | 1 | MG0747 | LC552905 | M1a5 |
| Li et al. 2021 | Chita | NA | Russia | 52.030 | 113.500 | modern | 1 | MG3004 | LC552913 | M1a2 |
| Li et al. 2021 | Kremenets | NA | Ukraine | 50.100 | 25.730 | modern | 1 | MG3007 | LC552914 | M1a7-1 |
| Li et al. 2021 | Kremenets | NA | Ukraine | 50.100 | 25.730 | modern | 1 | MG3008 | LC552915 | M1a2 |
| Li et al. 2021 | North Caucasus | NA | Russia | 44.040 | 43.050 | modern | 1 | MG3010 | LC552916 | M1a3 |
| Li et al. 2021 | Chita | NA | Russia | 52.030 | 113.500 | modern | 1 | MG3012 | LC552917 | M1a3 |
| Li et al. 2021 | Birakan | NA | Russia | 49.010 | 131.720 | modern | 1 | MG3026 | LC552920 | M1a2 |
| Li et al. 2021 | Khabarovsk | NA | Russia | 48.460 | 135.100 | modern | 1 | MG3037 | LC552921 | C |
| Li et al. 2021 | Tallinn | NA | Estonia | 59.440 | 24.750 | modern | 1 | MG3044 | LC552922 | M1a1 |
| Li et al. 2021 | Poronaysk | NA | Russia | 49.220 | 143.090 | modern | 1 | MG3045 | LC552923 | M1b |
| Li et al. 2021 | Yuzhno-Sakhalinsk | NA | Russia | 46.950 | 142.740 | modern | 1 | MG3048 | LC552924 | M1a3 |
| Li et al. 2021 | Moscow | NA | Russia | 55.760 | 37.620 | modern | 1 | MG3056 | LC552925 | B |
| Li et al. 2021 | Donetsk | NA | Ukraine | 48.020 | 37.800 | modern | 1 | MG3066 | LC552926 | M1a3 |
| Prager et al. 1993 | Lensahn | East Holstein | Germany | 54.214 | 10.878 | modern | 2 | type 1 | U47430 | E |
| Prager et al. 1993 | Glashütte (near Heidmühlen) | East Holstein | Germany | 53.958 | 10.125 | modern | 2 | type 1 | U47430 | E |
| Prager et al. 1993 | Haderslev | Other northwestern Europe | Denmark | 55.249 | 9.487 | modern | 1 | type 2 | U47431 | E |
| Prager et al. 1993 | Nürnberg | Other northwestern Europe | Germany | 49.456 | 11.079 | modern | 1 | type 2 | U47431 | E |
| Prager et al. 1993 | Hamdorf | East Holstein | Germany | 54.226 | 9.519 | modern | 2 | type 2 | U47431 | E |
| Prager et al. 1993 | Burg, Fehmarn | East Holstein | Germany | 54.432 | 11.189 | modern | 6 | type 3 | U47432 | E |
| Prager et al. 1993 | Vöhl | Other northwestern Europe | Germany | 51.206 | 8.945 | modern | 1 | type 4 | U47433 | E |
| Prager et al. 1993 | Yell, Shetland Islands | Great Britain | United Kingdom | 60.613 | -1.095 | modern | 1 | type 5 | U47434 | unassigned |
| Prager et al. 1993 | Thebes | Mediterranean | Greece | 38.325 | 23.318 | modern | 1 | type 6 | U47435 | unassigned |

| | | | | | | | | | | |
|---|---|---|---|---|---|---|---|---|---|---|
| Prager et al. 1993 | South Westray, Orkney Islands | Great Britain | United Kingdom | 59.270 | -2.980 | modern | 1 | type 8 | U47437 | F |
| Prager et al. 1993 | Ollaberry, Shetland Islands | Great Britain | United Kingdom | 60.505 | -1.344 | modern | 1 | type 9 | U47438 | F |
| Prager et al. 1993 | Zadar | Mediterranean | Croatia | 44.119 | 15.231 | modern | 1 | type 10 | U47439 | C |
| Prager et al. 1993 | Israel | Mediterranean | Israel | 31.500 | 34.750 | modern | 1 | type 12 | U47440 | C |
| Prager et al. 1993 | Heidelberg | Other northwestern Europe | Germany | 49.399 | 8.672 | modern | 1 | type 13 | U47441 | C |
| Prager et al. 1993 | Tübingen-1 | Other northwestern Europe | Germany | 48.520 | 9.053 | modern | 1 | type 14 | U47442 | C |
| Prager et al. 1993 | Reusten | Other northwestern Europe | Germany | 48.553 | 8.903 | modern | 1 | type 14 | U47442 | C |
| Prager et al. 1993 | Tübingen-3 | Other northwestern Europe | Germany | 48.520 | 9.053 | modern | 1 | type 15 | U47443 | C |
| Prager et al. 1993 | Neustadt | Other northwestern Europe | Germany | 50.850 | 9.117 | modern | 1 | type 16 | U47444 | C |
| Prager et al. 1993 | Bern-1 | Other northwestern Europe | Switzerland | 46.948 | 7.447 | modern | 1 | type 17 | U47445 | C |
| Prager et al. 1993 | Faiyum | Mediterranean | Egypt | 29.310 | 30.840 | modern | 1 | type 18 | U47446 | C |
| Prager et al. 1993 | Poschiavo | Mediterranean | Switzerland | 46.325 | 10.059 | modern | 1 | type 19 | U47447 | C |
| Prager et al. 1993 | Faiyum | Mediterranean | Egypt | 29.310 | 30.840 | modern | 1 | type 22 | U47450 | C |
| Prager et al. 1993 | Faiyum | Mediterranean | Egypt | 29.310 | 30.840 | modern | 1 | type 23 | U47451 | C |
| Prager et al. 1993 | Faiyum | Mediterranean | Egypt | 29.310 | 30.840 | modern | 1 | type 24 | U47452 | C |
| Prager et al. 1993 | Giza | Mediterranean | Egypt | 30.013 | 31.209 | modern | 1 | type 25 | U47453 | C |
| Prager et al. 1993 | Erfoud | Mediterranean | Morocco | 31.432 | -4.234 | modern | 1 | type 26 | U47454 | C |
| Prager et al. 1993 | Margarethenhof | East Holstein | Germany | 54.036 | 9.941 | modern | 1 | type 27 | U47455 | D1 |
| Prager et al. 1993 | Burg, Fehmarn | East Holstein | Germany | 54.432 | 11.189 | modern | 32 | type 27 | U47455 | D1 |
| Prager et al. 1993 | Gammendorf, Fehmarn | East Holstein | Germany | 54.505 | 11.147 | modern | 1 | type 27 | U47455 | D1 |
| Prager et al. 1993 | Schashagen | East Holstein | Germany | 54.134 | 10.883 | modern | 4 | type 27 | U47455 | D1 |
| Prager et al. 1993 | Lensahn | East Holstein | Germany | 54.214 | 10.878 | modern | 1 | type 27 | U47455 | D1 |
| Prager et al. 1993 | Oldenburg | East Holstein | Germany | 54.292 | 10.887 | modern | 1 | type 27 | U47455 | D1 |
| Prager et al. 1993 | Bokhorst | East Holstein | Germany | 54.101 | 10.115 | modern | 17 | type 27 | U47455 | D1 |
| Prager et al. 1993 | Hov | Scandinavia | Denmark | 55.916 | 10.250 | modern | 14 | type 27 | U47455 | D1 |
| Prager et al. 1993 | Grimsö | Scandinavia | Sweden | 59.730 | 15.470 | modern | 1 | type 27 | U47455 | D1 |
| Prager et al. 1993 | Ljusdal | Scandinavia | Sweden | 61.827 | 16.091 | modern | 2 | type 27 | U47455 | D1 |
| Prager et al. 1993 | Selet | Scandinavia | Sweden | 65.038 | 20.988 | modern | 3 | type 27 | U47455 | D1 |
| Prager et al. 1993 | Heden | Scandinavia | Sweden | 65.840 | 21.690 | modern | 3 | type 27 | U47455 | D1 |
| Prager et al. 1993 | Loppi | Scandinavia | Finland | 60.717 | 24.442 | modern | 3 | type 27 | U47455 | D1 |
| Prager et al. 1993 | Värtsilä | Scandinavia | Finland | 62.178 | 30.624 | modern | 1 | type 27 | U47455 | D1 |
| Prager et al. 1993 | Teschendorf, Fehmarn | East Holstein | Germany | 54.440 | 11.124 | modern | 1 | type 28 | U47456 | D1 |
| Prager et al. 1993 | Sieversdorf | East Holstein | Germany | 54.205 | 10.557 | modern | 10 | type 28 | U47456 | D1 |
| Prager et al. 1993 | Tovetorp | Scandinavia | Sweden | 58.947 | 17.145 | modern | 5 | type 28 | U47456 | D1 |
| Prager et al. 1993 | Luleå | Scandinavia | Sweden | 65.585 | 22.157 | modern | 10 | type 28 | U47456 | D1 |
| Prager et al. 1993 | Sotkamo | Scandinavia | Finland | 64.132 | 28.388 | modern | 2 | type 28 | U47456 | D1 |
| Prager et al. 1993 | Burg, Fehmarn | East Holstein | Germany | 54.432 | 11.189 | modern | 8 | type 29 | U47457 | D1 |
| Prager et al. 1993 | Hov | Scandinavia | Denmark | 55.916 | 10.250 | modern | 4 | type 30 | U47458 | D1 |
| Prager et al. 1993 | Hov | Scandinavia | Denmark | 55.916 | 10.250 | modern | 2 | type 31 | U47459 | D1 |

| | | | | | | | | | | |
|---|---|---|---|---|---|---|---|---|---|---|
| Prager et al. 1993 | Hov | Scandinavia | Denmark | 55.916 | 10.250 | modern | 1 | type 32 | U47460 | D1 |
| Prager et al. 1993 | Hov | Scandinavia | Denmark | 55.916 | 10.250 | modern | 1 | type 33 | U47461 | D1 |
| Prager et al. 1993 | Malmö | Scandinavia | Sweden | 55.605 | 13.004 | modern | 1 | type 34 | U47462 | D1 |
| Prager et al. 1993 | Viborg | Scandinavia | Denmark | 56.452 | 9.396 | modern | 1 | type 35 | U47463 | D1 |
| Prager et al. 1993 | Herzhausen | Other northwestern Europe | Germany | 51.180 | 8.895 | modern | 1 | type 36 | U47464 | D1 |
| Prager et al. 1993 | Korbach | Other northwestern Europe | Germany | 51.272 | 8.873 | modern | 1 | type 36 | U47464 | D1 |
| Prager et al. 1993 | Tovetorp | Scandinavia | Sweden | 58.947 | 17.145 | modern | 2 | type 36 | U47464 | D1 |
| Prager et al. 1993 | Nieder-Ohmen | Other northwestern Europe | Germany | 50.646 | 9.033 | modern | 1 | type 37 | U47465 | D1 |
| Prager et al. 1993 | Bern-2 | Other northwestern Europe | Switzerland | 46.948 | 7.447 | modern | 1 | type 37 | U47465 | D1 |
| Prager et al. 1993 | Lübeck | East Holstein | Germany | 53.868 | 10.685 | modern | 1 | type 38 | U47466 | D1 |
| Prager et al. 1993 | Oldenburg | East Holstein | Germany | 54.292 | 10.887 | modern | 1 | type 39 | U47467 | D1 |
| Prager et al. 1993 | Dannau | East Holstein | Germany | 54.241 | 10.541 | modern | 3 | type 39 | U47467 | D1 |
| Prager et al. 1993 | Bokhorst | East Holstein | Germany | 54.101 | 10.115 | modern | 2 | type 40 | U47468 | D1 |
| Prager et al. 1993 | Helgoland Island | Other northwestern Europe | Germany | 54.181 | 7.889 | modern | 1 | type 41 | U47469 | D1 |
| Prager et al. 1993 | Neumünster | East Holstein | Germany | 54.073 | 9.986 | modern | 1 | type 42 | U47470 | D1 |
| Prager et al. 1993 | Cittaducale | Mediterranean | Italy | 42.387 | 12.948 | modern | 4 | type 43 | U47471 | D1 |
| Prager et al. 1993 | Palma, Mallorca Island | Mediterranean | Spain | 39.570 | 2.650 | modern | 1 | type 44 | U47472 | D1 |
| Prager et al. 1993 | Giessen | Other northwestern Europe | Germany | 50.587 | 8.670 | modern | 1 | type 45 | U47473 | D |
| Prager et al. 1993 | Gesselthausen | Other northwestern Europe | Germany | 48.442 | 11.617 | modern | 1 | type 46 | U47474 | D |
| Prager et al. 1993 | Augsburg | Other northwestern Europe | Germany | 48.371 | 10.898 | modern | 1 | type 46 | U47474 | D |
| Prager et al. 1993 | Kammerberg | Other northwestern Europe | Germany | 48.333 | 11.437 | modern | 1 | type 47 | U47475 | D |
| Prager et al. 1993 | Neumünster | East Holstein | Germany | 54.073 | 9.986 | modern | 10 | type 48 | U47476 | D |
| Prager et al. 1993 | Pisa | Mediterranean | Italy | 43.723 | 10.402 | modern | 1 | type 49 | U47477 | D |
| Prager et al. 1993 | Azrou | Mediterranean | Morocco | 33.434 | -5.221 | modern | 1 | type 50 | U47478 | D |
| Prager et al. 1993 | Barcelona | Mediterranean | Spain | 41.387 | 2.169 | modern | 1 | type 51 | U47479 | D |
| Prager et al. 1993 | Jerusalem | Mediterranean | Israel | 31.779 | 35.224 | modern | 1 | type 52 | U47480 | D |
| Prager et al. 1993 | Lisbon | Mediterranean | Portugal | 38.722 | -9.139 | modern | 1 | type 53 | U47481 | B |
| Prager et al. 1993 | Milan | Mediterranean | Italy | 45.464 | 9.190 | modern | 1 | type 54 | U47482 | B |
| Prager et al. 1993 | Metković | Mediterranean | Croatia | 43.054 | 17.649 | modern | 1 | type 55 | U47483 | B |
| Prager et al. 1993 | Lima | North and South America | Peru | -12.046 | -77.043 | modern | 1 | type 56 | U47484 | B |
| Searle et al. 2009 | Ribigill | Sutherland | United Kingdom | 58.450 | -4.417 | modern | 2 | BritIsl.11 | FM211596 | unassigned |
| Searle et al. 2009 | Ribigill | Sutherland | United Kingdom | 58.450 | -4.417 | modern | 1 | BritIsl.11 | FM211596 | unassigned |
| Searle et al. 2009 | Eday | Orkney | United Kingdom | 59.183 | -2.783 | modern | 2 | BritIsl.33 | FM211597 | F |
| Searle et al. 2009 | Slane | Co. Meath | Ireland | 53.750 | -6.500 | modern | 1 | BritIsl.33 | FM211597 | F |
| Searle et al. 2009 | (South), Westray | Orkney | United Kingdom | 59.250 | -2.883 | modern | 1 | BritIsl.34 | FM211598 | F |
| Searle et al. 2009 | Quoyloo, Sandwick | Orkney | United Kingdom | 59.067 | -3.317 | modern | 1 | BritIsl.34 | FM211598 | F |
| Searle et al. 2009 | Hougharry, North | Outer Hebrides | United Kingdom | 57.600 | -7.517 | modern | 2 | BritIsl.24 | FM211599 | F |

| | | | | | | | | | | |
|---|---|---|---|---|---|---|---|---|---|---|
| Searle et al. 2009 | Dunning | Perthshire | United Kingdom | 56.333 | -3.550 | modern | 1 | BritIsl.15 | FM211601 | unassigned |
| Searle et al. 2009 | Hundland, Papa | Orkney | United Kingdom | 59.367 | -2.867 | modern | 2 | BritIsl.16 | FM211602 | F |
| Searle et al. 2009 | Papa Westray | Orkney | United Kingdom | 59.350 | -2.900 | modern | 1 | BritIsl.16 | FM211602 | F |
| Searle et al. 2009 | Ballina | Co. Mayo | Ireland | 54.117 | -9.150 | modern | 2 | BritIsl.16 | FM211602 | F |
| Searle et al. 2009 | Stormoen | Norway | Norway | 64.950 | 13.200 | modern | 4 | BritIsl.16 | FM211602 | F |
| Searle et al. 2009 | Thrumster | Caithness | United Kingdom | 58.383 | -3.117 | modern | 1 | BritIsl.23 | FM211603 | F |
| Searle et al. 2009 | Nunton Steadings, | Outer Hebrides | United Kingdom | 57.450 | -7.383 | modern | 1 | BritIsl.26 | FM211604 | F |
| Searle et al. 2009 | Aird, Benbecula | Outer Hebrides | United Kingdom | 57.417 | -7.333 | modern | 2 | BritIsl.26 | FM211604 | F |
| Searle et al. 2009 | Howmore, South Uist | Outer Hebrides | United Kingdom | 57.300 | -7.367 | modern | 1 | BritIsl.26 | FM211604 | F |
| Searle et al. 2009 | South Loch Eynort, | Outer Hebrides | United Kingdom | 57.217 | -7.317 | modern | 1 | BritIsl.26 | FM211604 | F |
| Searle et al. 2009 | West Canisbay | Caithness | United Kingdom | 58.633 | -3.133 | modern | 1 | BritIsl.17 | FM211605 | F |
| Searle et al. 2009 | Crakaig | Sutherland | United Kingdom | 58.083 | -3.767 | modern | 1 | BritIsl.1 | FM211606 | E |
| Searle et al. 2009 | Dumfries | Dumfries & | United Kingdom | 55.067 | -3.600 | modern | 1 | BritIsl.1 | FM211606 | E |
| Searle et al. 2009 | Ballagyr, Peel | Isle of Man | United Kingdom | 54.217 | -4.683 | modern | 1 | BritIsl.1 | FM211606 | E |
| Searle et al. 2009 | York | North | United Kingdom | 53.933 | -1.083 | modern | 1 | BritIsl.1 | FM211606 | E |
| Searle et al. 2009 | Bunwell | Norfolk | United Kingdom | 52.500 | 1.133 | modern | 1 | BritIsl.1 | FM211606 | E |
| Searle et al. 2009 | Steeple Ashton | Wiltshire | United Kingdom | 51.300 | -2.117 | modern | 1 | BritIsl.1 | FM211606 | E |
| Searle et al. 2009 | Nunton Steadings, | Outer Hebrides | United Kingdom | 57.450 | -7.383 | modern | 1 | BritIsl.25 | FM211607 | F |
| Searle et al. 2009 | Brora | Sutherland | United Kingdom | 58.050 | -3.817 | modern | 1 | BritIsl.13 | FM211608 | unassigned |
| Searle et al. 2009 | Bristol | Avon | United Kingdom | 51.467 | -2.600 | modern | 1 | BritIsl.2 | FM211609 | E |
| Searle et al. 2009 | Viewforth, Swannay, | Orkney | United Kingdom | 59.133 | -3.233 | modern | 1 | BritIsl.29 | FM211610 | F |
| Searle et al. 2009 | Hyval, Dounby | Orkney | United Kingdom | 59.067 | -3.233 | modern | 1 | BritIsl.29 | FM211610 | F |
| Searle et al. 2009 | St Ola, Kirkwall | Orkney | United Kingdom | 58.983 | -2.967 | modern | 1 | BritIsl.28 | FM211611 | F |
| Searle et al. 2009 | Begerin, | Co. Wexford | Ireland | 52.383 | -6.450 | modern | 1 | BritIsl.20 | FM211612 | F |
| Searle et al. 2009 | Slane | Co. Meath | Ireland | 53.750 | -6.500 | modern | 4 | BritIsl.21 | FM211613 | F |
| Searle et al. 2009 | Epworth | Lincolnshire | United Kingdom | 53.517 | -0.817 | modern | 1 | BritIsl.6 | FM211614 | E |
| Searle et al. 2009 | Phantassie | East Lothian | United Kingdom | 55.983 | -2.650 | modern | 1 | BritIsl.5 | FM211615 | E |
| Searle et al. 2009 | Kindrochaid, Islay | Inner Hebrides | United Kingdom | 55.850 | -6.433 | modern | 2 | BritIsl.5 | FM211615 | E |
| Searle et al. 2009 | Malltraeth | Anglesey | United Kingdom | 53.200 | -4.350 | modern | 1 | BritIsl.5 | FM211615 | E |
| Searle et al. 2009 | Epworth | Lincolnshire | United Kingdom | 53.517 | -0.817 | modern | 1 | BritIsl.5 | FM211615 | E |
| Searle et al. 2009 | Birmingham | West Midlands | United Kingdom | 52.483 | -1.883 | modern | 2 | BritIsl.5 | FM211615 | E |
| Searle et al. 2009 | Taunton | Somerset | United Kingdom | 51.017 | -3.100 | modern | 1 | BritIsl.5 | FM211615 | E |
| Searle et al. 2009 | Trondheim | Norway | Norway | 63.417 | 10.400 | modern | 1 | BritIsl.5 | FM211615 | E |
| Searle et al. 2009 | Westray | Orkney | United Kingdom | 59.317 | -2.983 | modern | 2 | BritIsl.31 | FM211616 | F |
| Searle et al. 2009 | Eday | Orkney | United Kingdom | 59.183 | -2.783 | modern | 1 | BritIsl.31 | FM211616 | F |
| Searle et al. 2009 | Viewforth, Swannay, | Orkney | United Kingdom | 59.133 | -3.233 | modern | 1 | BritIsl.31 | FM211616 | F |
| Searle et al. 2009 | John O'Groats | Caithness | United Kingdom | 58.633 | -3.067 | modern | 2 | BritIsl.31 | FM211616 | F |
| Searle et al. 2009 | John O'Groats | Caithness | United Kingdom | 58.633 | -3.067 | modern | 1 | BritIsl.31 | FM211616 | F |
| Searle et al. 2009 | Bardnaclaven | Caithness | United Kingdom | 58.567 | -3.600 | modern | 1 | BritIsl.31 | FM211616 | F |
| Searle et al. 2009 | Smerlie | Caithness | United Kingdom | 58.333 | -3.300 | modern | 1 | BritIsl.31 | FM211616 | F |

| | | | | | | | | | | |
|---|---|---|---|---|---|---|---|---|---|---|
| Searle et al. 2009 | Armadale | Sutherland | United Kingdom | 58.550 | -4.083 | modern | 1 | BritIsl.31 | FM211616 | F |
| Searle et al. 2009 | Balintore | Easter Ross | United Kingdom | 57.750 | -3.917 | modern | 1 | BritIsl.31 | FM211616 | F |
| Searle et al. 2009 | Ballycastle | Co. Mayo | Ireland | 54.233 | -9.317 | modern | 1 | BritIsl.31 | FM211616 | F |
| Searle et al. 2009 | Trondheim | Norway | Norway | 63.417 | 10.400 | modern | 1 | BritIsl.31 | FM211616 | F |
| Searle et al. 2009 | Lerwick | Shetland | United Kingdom | 60.150 | -1.167 | modern | 1 | BritIsl.8 | FM211617 | E |
| Searle et al. 2009 | Dunrossness, | Shetland | United Kingdom | 59.933 | -1.300 | modern | 2 | BritIsl.8 | FM211617 | E |
| Searle et al. 2009 | Virkie, Sumburgh | Shetland | United Kingdom | 59.867 | -1.283 | modern | 2 | BritIsl.8 | FM211617 | E |
| Searle et al. 2009 | Lighthouse, | Shetland | United Kingdom | 59.850 | -1.267 | modern | 2 | BritIsl.8 | FM211617 | E |
| Searle et al. 2009 | Doune | Perthshire | United Kingdom | 56.167 | -4.050 | modern | 1 | BritIsl.12 | FM211618 | unassigned |
| Searle et al. 2009 | Crook of Devon | Perthshire | United Kingdom | 56.167 | -3.550 | modern | 1 | BritIsl.12 | FM211618 | unassigned |
| Searle et al. 2009 | Bardnaclaven | Caithness | United Kingdom | 58.567 | -3.600 | modern | 1 | BritIsl.14 | FM211619 | unassigned |
| Searle et al. 2009 | Bird Observatory, | Orkney | United Kingdom | 59.367 | -2.433 | modern | 1 | BritIsl.32 | FM211620 | F |
| Searle et al. 2009 | Settisgarth, Harray | Orkney | United Kingdom | 59.033 | -3.200 | modern | 1 | BritIsl.27 | FM211621 | F |
| Searle et al. 2009 | Heslington | North | United Kingdom | 53.933 | -1.050 | modern | 1 | BritIsl.9 | FM211622 | E |
| Searle et al. 2009 | Holme-on-Spalding-M | East Riding of | United Kingdom | 53.850 | -0.700 | modern | 1 | BritIsl.7 | FM211623 | E |
| Searle et al. 2009 | Bornish, South Uist | Outer Hebrides | United Kingdom | 57.233 | -7.383 | modern | 1 | BritIsl.22 | FM211624 | F |
| Searle et al. 2009 | Virkie, Sumburgh | Shetland | United Kingdom | 59.867 | -1.283 | modern | 1 | BritIsl.10 | FM211625 | E |
| Searle et al. 2009 | Bardnaclaven | Caithness | United Kingdom | 58.567 | -3.600 | modern | 1 | BritIsl.18 | FM211626 | F |
| Searle et al. 2009 | Bird Observatory, | Orkney | United Kingdom | 59.367 | -2.433 | modern | 1 | BritIsl.19 | FM211627 | F |
| Searle et al. 2009 | Burness, Sanday | Orkney | United Kingdom | 59.267 | -2.583 | modern | 2 | BritIsl.19 | FM211627 | F |
| Searle et al. 2009 | Eday | Orkney | United Kingdom | 59.183 | -2.783 | modern | 2 | BritIsl.19 | FM211627 | F |
| Searle et al. 2009 | Abingdon | Oxfordshire | United Kingdom | 51.683 | -1.283 | modern | 1 | BritIsl.3 | FM211628 | E |
| Searle et al. 2009 | Kinvara | Co. Galway | Ireland | 53.133 | -8.917 | modern | 1 | BritIsl.4 | FM211629 | E |
| Searle et al. 2009 | Adare | Co. Limerick | Ireland | 52.550 | -8.767 | modern | 2 | BritIsl.4 | FM211629 | E |
| Searle et al. 2009 | Achiemore | Caithness | United Kingdom | 58.500 | -3.883 | modern | 1 | BritIsl.35 | FM211630 | F |
| Searle et al. 2009 | Achiemore | Caithness | United Kingdom | 58.500 | -3.883 | modern | 1 | BritIsl.36 | FM211631 | F |
| Searle et al. 2009 | Ballinamore | Co. Leitrim | Ireland | 53.983 | -7.767 | modern | 2 | BritIsl.30 | FM211631 | F |
| Searle et al. 2009 | Yell | Shetland | United Kingdom | 60.600 | -1.083 | modern | 1 | U47434 | U47434 | unassigned |
| Searle et al. 2009 | Stenness | Orkney | United Kingdom | 58.983 | -3.200 | modern | 1 | U47436 | U47436 | F |
| Searle et al. 2009 | Ollaberry | Shetland | United Kingdom | 60.500 | -1.333 | modern | 1 | U47438 | U47438 | F |
| Searle et al. 2009 | Trondheim | Norway | Norway | 63.417 | 10.400 | modern | 1 | U47493 | U47493 | F |
| Searle et al. 2009 | Trondheim | Norway | Norway | 63.417 | 10.400 | modern | 2 | U47494 | U47494 | F |

### Table S3. Metadata for mtDNA sequences newly assembled or newly characterized by haplogroup.

| Sample | Haplogroup | Longitude | Latitude | Hybrid index | Sequence length bp | mtDNA accession | mtDNA subspecies |
|---|---|---|---|---|---|---|---|
| ESP10 | B | -6.137 | 36.686 | | 16099 | Pending GenBank submission | Mmd |
| ESP01 | D | 2.326 | 41.604 | | 16301 | Pending GenBank submission | Mmd |
| ESP05 | D | 2.353 | 41.61 | | 16304 | Pending GenBank submission | Mmd |
| ESP06 | D | 2.353 | 41.61 | | 16301 | Pending GenBank submission | Mmd |
| ESP08 | D | 2.353 | 41.61 | | 16301 | Pending GenBank submission | Mmd |
| ESP07 | D | 2.353 | 41.61 | | 16301 | Pending GenBank submission | Mmd |
| SCT01 | D | -4.43 | 58.515 | | 16300 | Pending GenBank submission | Mmd |
| SCT04 | D | -4.43 | 58.515 | | 16300 | Pending GenBank submission | Mmd |
| SCT03 | D | -4.43 | 58.515 | | 16300 | Pending GenBank submission | Mmd |
| SCT02 | D | -4.43 | 58.515 | | 16300 | Pending GenBank submission | Mmd |
| SCT05 | D | -4.43 | 58.515 | | 16300 | Pending GenBank submission | Mmd |
| SCT06 | D | -4.43 | 58.515 | | 16300 | Pending GenBank submission | Mmd |
| SCT11 | D | -4.065 | 57.517 | | 16301 | Pending GenBank submission | Mmd |
| SCT07 | D | -3.625 | 56.163 | | 16301 | Pending GenBank submission | Mmd |
| ESP13 | D1 | -5.967 | 36.252 | | 16312 | Pending GenBank submission | Mmd |
| WAL01 | D1 | -3.179 | 51.481 | | 16311 | Pending GenBank submission | Mmd |
| ITA04 | 9 | 9.293 | 44.563 | | 16300 | Pending GenBank submission | Mmd |
| ITA05 | 9 | 15.486 | 40.073 | | 16302 | Pending GenBank submission | Mmd |
| ITA06 | 9 | 15.486 | 40.073 | | 16302 | Pending GenBank submission | Mmd |
| ITA07 | 9 | 15.262 | 38.161 | | 16299 | Pending GenBank submission | Mmd |
| ESP14 | 5 | -5.453 | 36.132 | | 16303 | Pending GenBank submission | Mmd |
| ESP15 | 5 | -5.606 | 36.014 | | 16302 | Pending GenBank submission | Mmd |
| ESP16 | 5 | -6.894 | 37.228 | | 16302 | Pending GenBank submission | Mmd |
| ESP17 | 5 | -7.023 | 37.271 | | 16300 | Pending GenBank submission | Mmd |
| ESP18 | 5 | -6.487 | 37.137 | | 16301 | Pending GenBank submission | Mmd |
| PRT04 | 5 | -8.782 | 37.727 | | 16301 | Pending GenBank submission | Mmd |
| ENG01 | E | -1.89 | 52.486 | | 16298 | Pending GenBank submission | Mmd |
| ENG02 | E | -1.89 | 52.486 | | 16298 | Pending GenBank submission | Mmd |
| SCT09 | E | -2.645 | 55.99 | | 16298 | Pending GenBank submission | Mmd |
| ENG03 | E | -0.821 | 53.533 | | 16297 | Pending GenBank submission | Mmd |
| PRT03 | E | -8.869 | 37.956 | | 16298 | Pending GenBank submission | Mmd |
| FRA05 | E | -1.511 | 48.636 | | 16300 | Pending GenBank submission | Mmd |
| GGY01 | E | -2.58 | 49.45 | | 16299 | Pending GenBank submission | Mmd |
| ENG04 | E | -2.098 | 53.714 | | 16301 | Pending GenBank submission | Mmd |
| FRA04 | E | 1.858 | 50.951 | | 16301 | Pending GenBank submission | Mmd |
| SCT08 | E | -3.605 | 55.07 | | 16303 | Pending GenBank submission | Mmd |
| ENG05 | E | -2.126 | 51.313 | | 16299 | Pending GenBank submission | Mmd |
| FRA02 | E | 0.374 | 49.757 | | 16302 | Pending GenBank submission | Mmd |
| ITA08 | E | 15.262 | 38.161 | | 16300 | Pending GenBank submission | Mmd |
| FRA03 | F | 1.833 | 50.105 | | 16302 | Pending GenBank submission | Mmd |
| ESP02 | C | 2.326 | 41.604 | | 16301 | Pending GenBank submission | Mmd |
| ESP04 | C | 2.326 | 41.604 | | 16302 | Pending GenBank submission | Mmd |
| ESP09 | C | -5.645 | 36.86 | | 16302 | Pending GenBank submission | Mmd |
| PRT10 | C | -7.649 | 37.125 | | 16301 | Pending GenBank submission | Mmd |
| PRT09 | C | -9.381 | 39.355 | | 16302 | Pending GenBank submission | Mmd |
| ESP11 | C | -5.555 | 36.789 | | 16301 | Pending GenBank submission | Mmd |
| PRT02 | C | -8.888 | 38.524 | | 16302 | Pending GenBank submission | Mmd |
| ESP12 | C | -5.812 | 36.751 | | 16301 | Pending GenBank submission | Mmd |
| PRT05 | C | -8.861 | 40.15 | | 16301 | Pending GenBank submission | Mmd |
| PRT07 | C | -8.834 | 41.694 | | 16302 | Pending GenBank submission | Mmd |
| PRT06 | C | -8.989 | 38.956 | | 16302 | Pending GenBank submission | Mmd |
| ESP03 | C1 | 2.326 | 41.604 | | 16301 | Pending GenBank submission | Mmd |
| ITA01 | C1 | 9.11 | 44.85 | | 16301 | Pending GenBank submission | Mmd |
| ITA03 | C1 | 9.28 | 44.79 | | 16302 | Pending GenBank submission | Mmd |
| PRT08 | C1 | -8.629 | 41.157 | | 16302 | Pending GenBank submission | Mmd |
| ITA02 | C1 | 8.955 | 44.605 | | 16300 | Pending GenBank submission | Mmd |
| GER7 | D | 6.921 | 50.72 | | 16300 | Pending GenBank submission | Mmd |
| GER8 | D1 | 6.921 | 50.72 | | 16315 | Pending GenBank submission | Mmd |
| GER3 | D1 | 6.921 | 50.72 | | 16411 | Pending GenBank submission | Mmd |
| HEL1 | D1 | 7.885 | 54.183 | | 16308 | Pending GenBank submission | Mmd |
| HEL2 | D1 | 7.885 | 54.183 | | 16308 | Pending GenBank submission | Mmd |
| HEL3 | D1 | 7.885 | 54.183 | | 16308 | Pending GenBank submission | Mmd |
| IRA1 | 7 | 49.747 | 31.527 | | 16302 | Pending GenBank submission | Mmd |
| IRA2 | 9 | 49.747 | 31.527 | | 16302 | Pending GenBank submission | Mmd |
| IRA3 | A | 49.747 | 31.527 | | 16300 | Pending GenBank submission | Mmd |
| IRA8 | A | 49.747 | 31.527 | | 16300 | Pending GenBank submission | Mmd |
| IRA7 | A | 49.747 | 31.527 | | 16300 | Pending GenBank submission | Mmd |

| | | | | | | | |
|---|---|---|---|---|---|---|---|
| IRA4 | A | 49.747 | 31.527 | | 16301 | Pending GenBank submission | Mmd |
| IRA6 | A | 49.747 | 31.527 | | 16301 | Pending GenBank submission | Mmd |
| IRA5 | A | 49.747 | 31.527 | | 16300 | Pending GenBank submission | Mmd |
| GER1 | E | 6.921 | 50.72 | | 16300 | Pending GenBank submission | Mmd |
| GER2 | E | 6.921 | 50.72 | | 16299 | Pending GenBank submission | Mmd |
| GER4 | E | 6.921 | 50.72 | | 16300 | Pending GenBank submission | Mmd |
| FRA1 | C1 | 2.335 | 48.857 | | 16300 | Pending GenBank submission | Mmd |
| FRA3 | C1 | 2.335 | 48.857 | | 16300 | Pending GenBank submission | Mmd |
| FRA6 | C1 | 2.335 | 48.857 | | 16381 | Pending GenBank submission | Mmd |
| FRA2 | C1 | 2.335 | 48.857 | | 16300 | Pending GenBank submission | Mmd |
| FRA5 | C1 | 2.335 | 48.857 | | 16300 | Pending GenBank submission | Mmd |
| FRA7 | C1 | 2.335 | 48.857 | | 16300 | Pending GenBank submission | Mmd |
| FRA4 | C1 | 2.335 | 48.857 | | 16301 | Pending GenBank submission | Mmd |
| FRA8 | C1 | 2.335 | 48.857 | | 16300 | Pending GenBank submission | Mmd |
| GER5 | C1 | 6.921 | 50.72 | | 16301 | Pending GenBank submission | Mmd |
| GER6 | C1 | 6.921 | 50.72 | | 16302 | Pending GenBank submission | Mmd |
| LC552925.1 | B | 37.62 | 55.76 | | 16269 | LC552925.1 | Mmd |
| LC552870.1 | D1 | 84.98 | 56.5 | | 16284 | LC552870.1 | Mmd |
| LC552921.1 | C | 135.1 | 48.46 | | 16284 | LC552921.1 | Mmd |
| LC552872.1 | C | 142.95 | 53.59 | | 16284 | LC552872.1 | Mmd |
| CYP3 | B | 33.43 | 35.126 | | 16301 | QB493265 | Mmd |
| 16326 | D1 | 9.321 | 55.815 | 0.69 | 7310 | QB493206 | Mmd |
| 16239 | D1 | 9.156 | 55.784 | 0.67 | 7322 | QB493237 | Mmd |
| 16382 | D1 | 9.351 | 55.814 | 0.8 | 7067 | QB493222 | Mmd |
| 16408 | D1 | 9.318 | 55.832 | 0.81 | 6889 | QB493223 | Mmd |
| 16470 | D1 | 9.422 | 55.816 | 0.81 | 7178 | QB493225 | Mmd |
| 16383 | D1 | 9.318 | 55.832 | 0.81 | 7326 | QB493228 | Mmd |
| 16350 | D1 | 9.156 | 55.784 | 0.67 | 7294 | QB493248 | Mmd |
| 16320 | D1 | 9.729 | 55.965 | 0.8 | 7275 | QB493236 | Mmd |
| 16468 | D1 | 8.795 | 55.647 | 0.19 | 7289 | QB493246 | Mmd |
| 16490 | D1 | 9.779 | 55.604 | 0.14 | 6803 | QB493247 | Mmd |
| 632 | D1 | 9.807 | 56.672 | 1 | 7178 | QB493209 | Mmd |
| 1023 | D1 | 9.131 | 55.819 | 0.91 | 7338 | QB493215 | Mmd |
| 1024 | D1 | 9.131 | 55.819 | 0.91 | 7305 | QB493216 | Mmd |
| 16324 | D1 | 9.351 | 55.814 | 0.8 | 7331 | QB493213 | Mmd |
| 16424 | D1 | 9.415 | 55.779 | 0.91 | 7000 | QB493214 | Mmd |
| 16431 | D1 | 10.24 | 55.932 | 0.93 | 7267 | QB493245 | Mmd |
| 17023 | D1 | 9.688 | 55.949 | 0.87 | 7332 | QB493219 | Mmd |
| 17024 | D1 | 9.688 | 55.949 | 0.87 | 7318 | QB493227 | Mmd |
| 17013 | D1 | 10.038 | 56.125 | 0.96 | 6823 | QB493242 | Mmd |
| 16301 | D1 | 9.422 | 55.816 | 0.81 | 6962 | QB493220 | Mmd |
| 16403 | D1 | 9.067 | 55.791 | 0.64 | 6841 | QB493244 | Mmd |
| 16489 | D1 | 9.524 | 55.874 | 0.81 | 7131 | QB493240 | Mmd |
| 16423 | D1 | 9.326 | 55.9 | 0.63 | 7103 | QB493241 | Mmd |
| 686 | D1 | 9.889 | 56.669 | 1 | 7245 | QB493208 | Mmd |
| 16297 | D1 | 9.067 | 55.791 | 0.64 | 7324 | QB493243 | Mmd |
| 16440 | D1 | 9.34 | 55.841 | 0.78 | 7163 | QB493224 | Mmd |
| 16443 | D1 | 9.446 | 55.738 | 0.58 | 7266 | QB493230 | Mmd |
| 16471 | D1 | 9.422 | 55.816 | 0.81 | 7145 | QB493231 | Mmd |
| 755 | E | 9.256 | 55.535 | 0.06 | 7338 | QB493207 | Mmd |
| 757 | E | 9.256 | 55.535 | 0.06 | 7333 | QB493212 | Mmd |
| 753 | E | 9.256 | 55.535 | 0.06 | 7335 | QB493235 | Mmd |
| 1026 | E | 9.256 | 55.535 | 0.06 | 7336 | QB493217 | Mmd |
| 16474 | E | 9.503 | 55.575 | 0.14 | 7199 | QB493234 | Mmd |
| 16462 | E | 9.324 | 55.686 | 0.34 | 7291 | QB493239 | Mmd |
| 17000 | E | 9.256 | 55.49 | 0.05 | 6776 | QB493211 | Mmd |
| 16994 | E | 9.256 | 55.49 | 0.05 | 7301 | QB493232 | Mmd |
| 16410 | E | 9.417 | 55.728 | 0.47 | 7245 | QB493229 | Mmd |
| 16974 | E | 9.349 | 55.309 | 0.01 | 6770 | QB493210 | Mmd |
| 16496 | E | 9.154 | 55.591 | 0.21 | 6944 | QB493218 | Mmd |
| 16500 | E | 9.365 | 55.761 | 0.8 | 6963 | QB493226 | Mmd |
| 16307 | E | 9.466 | 55.829 | 0.76 | 7337 | QB493233 | Mmd |
| 16402 | E | 9.466 | 55.829 | 0.76 | 7315 | QB493238 | Mmd |
| 16445 | E | 9.154 | 55.591 | 0.21 | 6995 | QB493221 | Mmd |
| KAZ01 | MUS-2 | 57.167 | 50.283 | | 16297 | Pending GenBank submission | Mmm |
| CZE1 | MUS-1a | 16.182 | 49.118 | | 16308 | Pending GenBank submission | Mmm |
| CZE2 | MUS-1a | 16.182 | 49.118 | | 16308 | Pending GenBank submission | Mmm |
| CZE3 | MUS-1a | 16.182 | 49.118 | | 16304 | Pending GenBank submission | Mmm |
| CZE7 | MUS-1a | 16.182 | 49.118 | | 16303 | Pending GenBank submission | Mmm |
| CZE5 | MUS-1a | 16.182 | 49.118 | | 16307 | Pending GenBank submission | Mmm |
| CZE4 | MUS-1a | 16.182 | 49.118 | | 16301 | Pending GenBank submission | Mmm |
| CZE6 | MUS-1a | 16.182 | 49.118 | | 16300 | Pending GenBank submission | Mmm |
| CZE8 | MUS-1a | 16.182 | 49.118 | | 16300 | Pending GenBank submission | Mmm |

| | | | | | | |
|---|---|---|---|---|---|---|
| KAZ2 | MUS-1a | 76.842 | 43.238 | 16300 | Pending GenBank submission | Mmm |
| KAZ3 | MUS-1a | 76.842 | 43.238 | 16300 | Pending GenBank submission | Mmm |
| KAZ1 | MUS-2 | 76.842 | 43.238 | 16298 | Pending GenBank submission | Mmm |
| KAZ4 | MUS-2 | 76.842 | 43.238 | 16297 | Pending GenBank submission | Mmm |
| KAZ6 | MUS-2 | 76.842 | 43.238 | 16297 | Pending GenBank submission | Mmm |
| KAZ7 | MUS-2 | 76.842 | 43.238 | 16297 | Pending GenBank submission | Mmm |
| KAZ8 | MUS-2 | 76.842 | 43.238 | 16297 | Pending GenBank submission | Mmm |
| KAZ5 | MUS-2 | 76.842 | 43.238 | 16297 | Pending GenBank submission | Mmm |
| AFG1 | Unassigned | 67.212 | 36.707 | 16400 | Pending GenBank submission | Mmm |
| LC552926.1 | MUS-1a | 37.8 | 48.02 | 16243 | LC552926.1 | Mmm |
| LC552924.1 | MUS-1a | 142.74 | 46.95 | 16216 | LC552924.1 | Mmm |
| LC552916.1 | MUS-1a | 43.05 | 44.04 | 16282 | LC552916.1 | Mmm |
| LC552917.1 | MUS-1a | 113.5 | 52.03 | 16220 | LC552917.1 | Mmm |
| LC552874.1 | MUS-1a | 48.04 | 46.35 | 16282 | LC552874.1 | Mmm |
| LC552914.1 | MUS-1a | 25.73 | 50.1 | 16264 | LC552914.1 | Mmm |
| LC552922.1 | MUS-1a | 24.75 | 59.44 | 16275 | LC552922.1 | Mmm |
| LC552915.1 | MUS-1a | 25.73 | 50.1 | 16263 | LC552915.1 | Mmm |
| LC552913.1 | MUS-1a | 113.5 | 52.03 | 16259 | LC552913.1 | Mmm |
| LC552920.1 | MUS-1a | 131.72 | 49.01 | 16249 | LC552920.1 | Mmm |
| LC552900.1 | MUS-1a | 75.99 | 39.47 | 16268 | LC552900.1 | Mmm |
| LC552905.1 | MUS-1a | 79.93 | 37.11 | 16276 | LC552905.1 | Mmm |
| LC552897.1 | MUS-1a | 80.26 | 41.17 | 16260 | LC552897.1 | Mmm |
| LC552888.1 | MUS-1a | 59.61 | 36.3 | 16230 | LC552888.1 | Mmm |
| LC552898.1 | MUS-1a | 82.98 | 46.75 | 16236 | LC552898.1 | Mmm |
| LC552895.1 | MUS-1a | 87.62 | 43.83 | 16282 | LC552895.1 | Mmm |
| LC552923.1 | MUS-1b | 143.09 | 49.22 | 16284 | LC552923.1 | Mmm |
| LC552859.1 | MUS-2 | 57.17 | 50.28 | 16259 | LC552859.1 | Mmm |
| LC552871.1 | MUS-2 | 85.92 | 51.96 | 16280 | LC552871.1 | Mmm |
| LC552873.1 | MUS-2 | 104.29 | 52.3 | 16280 | LC552873.1 | Mmm |
| LC552896.1 | MUS-2 | 86.22 | 44.3 | 16280 | LC552896.1 | Mmm |
| PRT01 | Unassigned | -8.674 | 37.102 | 16300 | Pending GenBank submission | Mus spretus |
| SPRETUS_OUTGROUP | Unassigned | | | 16303 | OW971698.1 | Mus spretus |

### Table S4. Ancient mitochondrial sequence comparisons and evaluation of alternative clock rates.

(a) Ancient–contemporary control-region sequence comparisons

| Specimen | Accession | Site | Callable bp | Minimum mismatches | Exact matches |
| --- | --- | --- | --- | --- | --- |
| OG02 | MW459973 | P | 772 | 2 | 0 |
| OG03 | MW459974 | P | 576 | 1 | 0 |
| OG04 | MW459975 | P | 772 | 0 | 3 |
| OG07 | MW459976 | P | 744 | 0 | 3 |
| OG08 | MW459977 | BB | 772 | 0 | 3 |
| OG09 | MW459978 | BB | 744 | 0 | 2 |
| OG10 | MW459979 | BB | 354 | 1 | 0 |
| OG01[1] | MW459980 | P | 74 | 0 | 20 |

(b) Expected sequence identity and substitution counts under alternative mitochondrial clock rates

| Age scenario | Mitogenome rate | Expected identical sequences | Expected substitutions | Relative likelihood |
| --- | --- | --- | --- | --- |
| Youngest | 0.11 | 5.23 | 2.06 | 1 |
| | 0.23 | 3.83 | 4.31 | 2.02 |
| Midpoint | 0.11 | 5.08 | 2.27 | 1 |
| | 0.23 | 3.61 | 4.75 | 1.61 |
| Oldest | 0.11 | 4.94 | 2.48 | 1 |
| | 0.23 | 3.41 | 5.18 | 1.28 |
| Observed | | 4 | 4[2] | |

**Table notes:** Ancient sequences were obtained from García-Rodríguez et al. (2021). P, Potterne (1200-600 BCE); BB, Battlesbury Bowl (420-100 BCE). Exact matches were identified among 88 contemporary *M. m. domesticus* mitogenomes. Substitution rates are expressed in substitutions/site/Myr and were multiplied by 1.63 to account for relative control-region divergence. Predictions assume direct maternal descent. Relative likelihoods are expressed relative to the slower clock rate within each age scenario (Youngest: 2625 years ago, Midpoint: 2925 years ago, Oldest: 3225 years ago) and are descriptive rather than formal model-selection statistics.

[1] Excluded from clock-rate comparisons due to short sequence length.

[2] Total minimum nucleotide mismatch count, rather than a directly observed number of evolutionary substitutions.

**Table S5. Gene-wide and site-specific tests of selection in mitochondrial protein-coding genes of *Mus musculus domesticus*.** Gene-wide and site-specific tests of selection in mitochondrial protein-coding genes of *Mus musculus domesticus*. Results from BUSTED, MEME, FUBAR, and FEL analyses of two datasets: 13-CDS, comprising all 13 mitochondrial protein-coding genes from complete mitogenomes, and 5-CDS, comprising five genes (CYTB, ND1, ND2, ND5, and ND6) from an expanded dataset including Jutland whole-exome sequencing samples. For each gene, the table reports the number of codons, BUSTED likelihood-ratio test (LRT) statistic and P-value, and codon positions identified as candidates for positive (+) or negative (−) selection. BUSTED tests for gene-wide episodic diversifying selection ($P < 0.05$), MEME detects site-specific episodic diversifying selection ($P \leq 0.10$), and FUBAR and FEL identify sites under positive or purifying selection (posterior probability ≥ 0.90 for FUBAR; $P \leq 0.10$ for FEL). Blank cells indicate that no sites met the specified threshold.

| Dataset | Gene | N.codons | BUSTED LRT | BUSTED p | MEME sites | FUBAR (+) sites | FUBAR (-) sites | FEL (+) sites | FEL (-) sites |
|---|---|---|---|---|---|---|---|---|---|
| 13CDS | ATP6 | 226 | 0.000 | 0.500 | | | **16**, 30, **54**, **67**, **111**, **181**, **203**, **207**, **218** | | **16**, **54**, **67**, 76, 103, 106, **111**, 126, 133, 138, 143, 177, **181**, **203, 207**, 212, **218,** 225 |
| 13CDS | ATP8 | 67 | 0.000 | 0.500 | | | **14**, **33**, **66** | | **14**, **33**, 37, **66** |
| 13CDS | COX1 | 514 | 0.000 | 0.500 | | | 7, **13**, **15**, **23**, **38**, **75**, **87**, **94**, **121**, **123**, **154**, **165**, **168**, **172**, **179**, **191**, **193**, **201**, **203**, **207**, **221**, **231**, 232, 238, **239**, **240**, 248, **253,** **258**, **263**, 267, **269**, **273**, **282**, **317**, **335**, **351**, **354**, **355**, **360**, **376**, **390**, **421**, **428**, **446**, 455, 466, 468, 486, **496** | | **13**, **15**, **23**, **38**, **75**, **87**, **94**, **121**, **123**, **154**, **165**, **168**, **172**, **179**, **191**, **193**, **201**, **203**, **207**, **221, 231**, **239**, **240**, **253**, **258**, **263**, **269, 273**, **282**, **317, 335, 351, 354, 355, 360, 376, 390, 421, 428, 446, 496** |
| **13CDS** | **COX2** | **227** | **5.467** | **0.032** | | | **8, 19, 23, 24, 41, 77, 90, 111, 119**, 130, **132**, 133, 135, **156**, 190, **195**, **201**, **204**, **207**, **209**, **210**, **214** | | **8, 19, 24, 41, 77, 90, 111, 119, 132, 156, 195, 201, 204, 207, 209, 210, 214** |
| 13CDS | COX3 | 261 | 0.920 | 0.316 | | | **7**, **12**, **23**, **37**, **50**, **58**, **61**, **65**, **86**, **94**, **103**, **107**, **142**, **147**, 151, **168**, 177, **181**, **182**, **185**, **191**, **194**, **200**, **201**, 215, **225**, **244** | | **7**, **12**, **23**, **37**, 46, **50**, **58**, **61**, **65**, 84, **86**, **94**, **103**, **107**, **142**, **147**, 157, 166, **168**, **181**, **182**, **185**, **191**, 192, **194**, **200**, **201**, **225**, **244** |
| 13CDS | CYTB | 381 | -0.001 | 0.500 | | | **9**, **14**, 34, **66,** **68**, **73**, **87**, **97**, **100**, **105**, **117**, **130**, **158**, 166, **172**, 175, **234**, **240**, **251**, **264**, **272**, **284, 297, 308, 333, 345, 351, 367, 374** | | **9, 14, 66, 68, 73, 87, 97, 100, 105, 117, 130, 158, 172**, 216, 218, 231, **234, 240, 251**, 260, **264**, 267, **272**, **284**, 290, **297**, 300, **308**, **333**, **345,** 350, **351**, **367**, **374** |

| | | | | | | | | |
|---|---|---|---|---|---|---|---|---|
| 13CDS | ND1 | 318 | 0.000 | 0.500 | 265 | 6 | **23, 30, 121, 136, 153, 158, 167, 170, 206, 283, 295, 313,** 314 | 16, **23**, **30**, 43, 73, 97, **121**, **136**, 140, **153, 158, 167, 170**, **206**, 228, 231, 239, 249, 258, **283, 295**, 301, **313** |
| 13CDS | ND2 | 345 | -0.001 | 0.500 | 215 | 122 | **42, 54, 70, 78, 82, 85**, 121, **216, 225**, 242, **244, 268**, 305, **315** | 10, 13, 35, 36, **42**, 45, **54**, 59, **70, 78**, 82, **85**, 137, 207, **216, 225**, 226, 230, **244**, **268**, 286, **315** |
| 13CDS | ND3 | 115 | 0.000 | 0.500 | | | **10, 47, 50, 60, 79, 104** | **10**, 41, **47, 50, 60**, 66, **79**, 85, 86, **104** |
| 13CDS | ND4 | 459 | 0.000 | 0.500 | 169 | 212 | **69, 90, 113, 114**, 139, **211**, 216, **224**, **252**, **298**, 360, **376**, **384**, **405** | 34, 59, **69**, 88, **90**, **113**, **114**, 127, 148, 162, 185, **211**, **224**, 233, 239, **252**, 286, 287, 293, **298**, 317, 343, **376**, **384**, **405**, 406, 412, 420 |
| 13CDS | ND4L | 98 | 0.000 | 0.500 | | | **56, 69, 74, 88, 89** | **56, 69, 74, 88, 89** |
| 13CDS | ND5 | 607 | -0.001 | 0.500 | | 29, 109, 476 | **1, 11, 12, 18, 22**, 34, **35**, **64**, 66, **92**, **102**, **145**, **192**, **204**, **208**, **235**, **261**, **262**, 263, 267, **277**, 280, 312, **315**, 316, **323**, **338**, **346**, **383**, **399**, **421**, **429, 437, 444, 452, 459, 472, 497, 514, 517, 527, 529, 545, 557, 579** | **1, 11, 12, 18, 22, 35**, **64**, **92**, **102**, **145**, **192**, **204**, **208,** **235**, 254, **261**, **262**, **277**, 292, **315**, **323**, **338**, **346**, **383**, **399**, **421**, **429, 437, 444, 452, 459, 472, 497, 514, 517, 527, 529, 545, 557, 579** |
| 13CDS | ND6 | 172 | -0.001 | 0.500 | | | **29, 30, 52, 69, 78, 83, 88, 95, 169** | **29, 30, 52, 69**, 73, **78, 83, 88, 95**, 144, **169** |
| 5CDS | CYTB | 381 | -0.003 | 0.500 | | 214 | **9, 14, 34, 66, 68, 73, 87, 97, 100, 105, 117, 130, 158**, 166, **172**, 175, **234, 240**, **251**, **261**, **264**, **272**, **278, 284, 290, 297, 307, 308, 333, 345, 351, 367, 374** | **9**, 13, **14, 34, 66, 68, 73, 87, 97, 100, 105, 117, 130, 158, 172**, 216, 218, 231, **234**, **240**, **251**, 260, **261**, **264, 272, 278, 284**, **290**, **297**, 300, **307, 308, 333, 345**, 350, **351, 367, 374** |
| 5CDS | ND1 | 318 | 0.000 | 0.500 | 265 | 6 | **23**, **30**, 121, **136, 153, 158, 167, 170, 206, 283, 295, 313, 314** | 16, 18, **23, 30**, 43, 73, 97, **136**, 140, **153, 158, 167, 170**, 180, **206**, 228, 231, 239, 249, 258, **283**, **295**, 301, **313, 314** |
| 5CDS | ND2 | 345 | -0.001 | 0.500 | 215 | 122 | **42, 54, 70, 78, 82, 85**, 121, **185**, **216**, **225**, 242, **244**, **268**, 305, **315** | 13, 35, 36, **42**, 45, **54**, 59, **70**, **78, 82**, **85**, 137, **185**, 207, **216**, **225**, 226, 230, **244**, **268**, 286, 307, **315** |

| | | | | | | | | | |
|---|---|---|---|---|---|---|---|---|---|
| 5CDS | ND5 | 607 | 0.000 | 0.500 | 259, 447 | 29, **109**, 476 | **1, 11, 12, 18, 22**, 34, **35**, **64**, 66, **92**, **102**, **145**, 154, 158, **192**, **204**, **208**, **235**, **261**, **262, 263**, 267, **277**, 280, 312, **315**, 316, **323**, **338**, **346**, **383**, **399**, 421, **429**, 435, **437, 444, 452, 472**, **497, 514, 517, 527, 529, 537, 545, 557, 579, 600** | **109** | **1, 11, 12, 18, 22, 35**, **64**, 72, **92**, **102**, **145**, **192**, **204, 208, 235**, 254, **261**, **262, 263**, **277**, 292, **315**, **323**, **338**, **346**, **383**, **399**, **429**, **437**, **444**, **452**, **472, 497, 514, 517, 527, 529, 537, 545, 557, 579, 600** |
| 5CDS | ND6 | 172 | 0.000 | 0.500 | | | **29, 30, 52, 69, 78, 83, 88, 95, 163, 169** | | **29, 30, 52, 69**, 73, **78, 83, 88, 95**, 144, **163, 169** |

**Table S6. Data generating approximate European house mouse hybrid zone boundary.** Published and newly generated estimates of house mouse subspecific ancestry across Europe used to approximate the geographical position of the hybrid zone between *Mus musculus domesticus* and *M. m. musculus*. Indices were standardized such that 0 represents domesticus-like ancestry or morphology and 1 represents musculus-like ancestry or morphology. The approximate hybrid zone boundary was visualized using the principal HI = 0.5 contour of a generalized additive model fitted to the spatial distribution of these indices. Coordinates for some published sampling localities were approximated from geographical descriptions. Datasets come from Ďureje *et al.* (2012), Jones *et al.* (2010), Macholán *et al.* (2003), and the current study.

| Dataset | Map reference | Location | Citation reference | Country | lat | lon | HI |
|---|---|---|---|---|---|---|---|
| Dureje2012 | 138 | Ranshofen-Holfinger | Tucker et al. 1992, Payseur et al. 2004, Božíková et al. 2005, Teeter et al. 2008, 2010 | Austria | 48.221 | 13.016 | 0.904 |
| Dureje2012 | 139 | Ranshofen-Penias | Tucker et al. 1992, Payseur et al. 2004, Božíková et al. 2005, Teeter et al. 2008, 2010 | Austria | 48.234 | 13.016 | 0.91 |
| Dureje2012 | 140 | Braunau | Tucker et al. 1992, Payseur et al. 2004, Božíková et al. 2005, Teeter et al. 2008, 2010 | Austria | 48.261 | 13.046 | 0.915 |
| Dureje2012 | 141 | Nöfing | Tucker et al. 1992, Payseur et al. 2004, Božíková et al. 2005, Teeter et al. 2008, 2010 | Austria | 48.263 | 13.085 | 0.924 |
| Dureje2012 | 143 | Rodham | Tucker et al. 1992, Payseur et al. 2004, Božíková et al. 2005, Teeter et al. 2008, 2010 | Austria | 48.188 | 13.238 | 0.945 |
| Dureje2012 | 144 | Leitham-Fuchs | Tucker et al. 1992, Payseur et al. 2004, Božíková et al. 2005, Teeter et al. 2008, 2010 | Austria | 48.155 | 13.294 | 0.939 |
| Dureje2012 | 145 | Leitham-Hubinger | Tucker et al. 1992, Payseur et al. 2004, Božíková et al. 2005, Teeter et al. 2008, 2010 | Austria | 48.155 | 13.294 | 0.91 |
| Dureje2012 | 50 | Filipov | Dureje et al. (2012) | Czechia | 50.813 | 14.394 | 1 |
| Dureje2012 | 51 | Horní Jiřetín | Dureje et al. (2012) | Czechia | 50.583 | 13.542 | 1 |
| Dureje2012 | 52 | Žihle | Dureje et al. (2012) | Czechia | 50.043 | 13.380 | 1 |
| Dureje2012 | 53 | Horní Ves (Trstěnice) | Dureje et al. (2012) | Czechia | 49.917 | 12.653 | 1 |
| Dureje2012 | 54 | Mrtník | Dureje et al. (2012) | Czechia | 49.896 | 13.309 | 1 |
| Dureje2012 | 55 | Ctiboř | Dureje et al. (2012) | Czechia | 49.827 | 12.611 | 1 |
| Dureje2012 | 56 | Rybník | Dureje et al. (2012) | Czechia | 49.511 | 12.675 | 1 |
| Dureje2012 | 57 | Benešova Hora | Dureje et al. (2012) | Czechia | 49.117 | 13.683 | 1 |
| Dureje2012 | 58 | Studenec | Piálek et al. 2008, Dureje et al. (2012) | Czechia | 49.200 | 16.067 | 1 |
| Dureje2012 | 60 | Petrov near Prague | Prager et al. 1996 | Czechia | 49.887 | 14.438 | 1 |
| Dureje2012 | 146 | As | Macholán et al. 2008 | Czechia | 50.212 | 12.204 | 0.01 |
| Dureje2012 | 147 | Anenska Ves | Macholán et al. 2008 | Czechia | 50.205 | 12.551 | 0.86 |
| Dureje2012 | 149 | Bochov | Macholán et al. 2008 | Czechia | 50.149 | 13.055 | 1 |
| Dureje2012 | 150 | Bouci | Macholán et al. 2008 | Czechia | 50.236 | 12.586 | 0.95 |
| Dureje2012 | 151 | Bozetin | Macholán et al. 2008 | Czechia | 50.224 | 12.434 | 0 |
| Dureje2012 | 152 | Buskovice | Macholán et al. 2008 | Czechia | 50.222 | 13.374 | 1 |
| Dureje2012 | 153 | Chotikov | Macholán et al. 2008 | Czechia | 50.119 | 12.504 | 0.9 |
| Dureje2012 | 154 | Cira | Macholán et al. 2008 | Czechia | 50.292 | 12.450 | 0.07 |
| Dureje2012 | 155 | Dalovice | Macholán et al. 2008 | Czechia | 50.260 | 12.889 | 1 |
| Dureje2012 | 156 | Depoltovice | Macholán et al. 2008 | Czechia | 50.289 | 12.820 | 0.97 |
| Dureje2012 | 157 | Devin | Macholán et al. 2008 | Czechia | 50.164 | 12.431 | 0.36 |
| Dureje2012 | 158 | Dlouhe Mosty | Macholán et al. 2008 | Czechia | 50.113 | 12.374 | 0.28 |
| Dureje2012 | 159 | Dolina | Macholán et al. 2008 | Czechia | 50.220 | 12.547 | 0.76 |
| Dureje2012 | 160 | Dolnice | Macholán et al. 2008 | Czechia | 50.095 | 12.384 | 0.23 |
| Dureje2012 | 161 | Dolni Luby | Macholán et al. 2008 | Czechia | 50.239 | 12.420 | 0.18 |
| Dureje2012 | 162 | Dolni Nivy | Macholán et al. 2008 | Czechia | 50.244 | 12.639 | 0.89 |
| Dureje2012 | 163 | Doubi | Macholán et al. 2008 | Czechia | 50.119 | 12.401 | 0.41 |
| Dureje2012 | 164 | Dolni Zandov 1 | Macholán et al. 2008 | Czechia | 50.021 | 12.548 | 1 |
| Dureje2012 | 165 | Dolni Zandov 2 | Macholán et al. 2008 | Czechia | 50.018 | 12.548 | 0.93 |
| Dureje2012 | 166 | Dolni Pelhrimov | Macholán et al. 2008 | Czechia | 50.063 | 12.340 | 0.42 |
| Dureje2012 | 168 | Habartov | Macholán et al. 2008 | Czechia | 50.185 | 12.563 | 0.86 |
| Dureje2012 | 171 | Hazlov | Macholán et al. 2008 | Czechia | 50.157 | 12.273 | 0.12 |
| Dureje2012 | 173 | Hlavno | Macholán et al. 2008 | Czechia | 50.149 | 12.597 | 0.85 |
| Dureje2012 | 174 | Hluboka | Macholán et al. 2008 | Czechia | 50.169 | 12.488 | 0.5 |
| Dureje2012 | 177 | Horni Slavkov | Macholán et al. 2008 | Czechia | 50.132 | 12.782 | 0.99 |
| Dureje2012 | 178 | Horni Studenec | Macholán et al. 2008 | Czechia | 50.254 | 12.550 | 0.92 |
| Dureje2012 | 179 | Hranice | Macholán et al. 2008 | Czechia | 50.304 | 12.174 | 0.12 |
| Dureje2012 | 180 | Hrebeny 1 | Macholán et al. 2008 | Czechia | 50.219 | 12.573 | 0.86 |

| | | | | | | | |
|---|---|---|---|---|---|---|---|
| Dureje2012 | 181 | Hrebeny 2 | Macholán et al. 2008 | Czechia | 50.219 | 12.573 | 0.77 |
| Dureje2012 | 182 | Hurka 1 | Macholán et al. 2008 | Czechia | 50.117 | 12.256 | 0.12 |
| Dureje2012 | 183 | Hurka 2 | Macholán et al. 2008 | Czechia | 50.121 | 12.256 | 0.16 |
| Dureje2012 | 184 | Horni Ves | Macholán et al. 2008 | Czechia | 50.128 | 12.376 | 0.2 |
| Dureje2012 | 185 | Jindrichov | Macholán et al. 2008 | Czechia | 50.106 | 12.402 | 0.57 |
| Dureje2012 | 186 | Josefov | Macholán et al. 2008 | Czechia | 50.212 | 12.579 | 0.8 |
| Dureje2012 | 187 | Kacerov 1 | Macholán et al. 2008 | Czechia | 50.146 | 12.503 | 0.88 |
| Dureje2012 | 188 | Kacerov 2 | Macholán et al. 2008 | Czechia | 50.149 | 12.507 | 0.84 |
| Dureje2012 | 190 | Klest | Macholán et al. 2008 | Czechia | 50.103 | 12.322 | 0.18 |
| Dureje2012 | 191 | Kostelni Briza1 | Macholán et al. 2008 | Czechia | 50.116 | 12.623 | 0.98 |
| Dureje2012 | 192 | Kopanina 1 | Macholán et al. 2008 | Czechia | 50.199 | 12.471 | 0.16 |
| Dureje2012 | 193 | Kopanina 2 | Macholán et al. 2008 | Czechia | 50.193 | 12.472 | 0.39 |
| Dureje2012 | 195 | Krajkova 1 | Macholán et al. 2008 | Czechia | 50.217 | 12.532 | 0.78 |
| Dureje2012 | 196 | Krajkova 2 | Macholán et al. 2008 | Czechia | 50.215 | 12.541 | 0.75 |
| Dureje2012 | 197 | Krajkova 3 | Macholán et al. 2008 | Czechia | 50.213 | 12.545 | 0.72 |
| Dureje2012 | 198 | Krajkova 4 | Macholán et al. 2008 | Czechia | 50.216 | 12.539 | 0.78 |
| Dureje2012 | 199 | Krasnany | Macholán et al. 2008 | Czechia | 50.298 | 12.187 | 0.06 |
| Dureje2012 | 200 | Krizovatka1 | Macholán et al. 2008 | Czechia | 50.198 | 12.389 | 0.12 |
| Dureje2012 | 202 | Kvetna 13 | Macholán et al. 2008 | Czechia | 50.204 | 12.519 | 0.85 |
| Dureje2012 | 204 | Liba 1 | Macholán et al. 2008 | Czechia | 50.122 | 12.232 | 0.21 |
| Dureje2012 | 205 | Liba 2 | Macholán et al. 2008 | Czechia | 50.127 | 12.234 | 0.13 |
| Dureje2012 | 206 | Libnov | Macholán et al. 2008 | Czechia | 50.229 | 12.530 | 0.93 |
| Dureje2012 | 207 | Lipoltov | Macholán et al. 2008 | Czechia | 50.089 | 12.504 | 0.86 |
| Dureje2012 | 208 | Lomnice | Macholán et al. 2008 | Czechia | 50.217 | 12.624 | 0.81 |
| Dureje2012 | 209 | Luby | Macholán et al. 2008 | Czechia | 50.250 | 12.403 | 0.17 |
| Dureje2012 | 210 | Luzna | Macholán et al. 2008 | Czechia | 50.119 | 12.304 | 0.22 |
| Dureje2012 | 212 | Milhostov1 | Macholán et al. 2008 | Czechia | 50.155 | 12.446 | 0.69 |
| Dureje2012 | 213 | Mlynek 1 | Macholán et al. 2008 | Czechia | 50.191 | 12.451 | 0.33 |
| Dureje2012 | 214 | Mlynek 2 | Macholán et al. 2008 | Czechia | 50.191 | 12.447 | 0.15 |
| Dureje2012 | 215 | Mostov 26 | Macholán et al. 2008 | Czechia | 50.115 | 12.491 | 0.88 |
| Dureje2012 | 217 | Novy Drahov | Macholán et al. 2008 | Czechia | 50.139 | 12.390 | 0.14 |
| Dureje2012 | 218 | Nebanice 1 | Macholán et al. 2008 | Czechia | 50.119 | 12.470 | 0.62 |
| Dureje2012 | 219 | Nebanice 2 | Macholán et al. 2008 | Czechia | 50.115 | 12.474 | 0.81 |
| Dureje2012 | 220 | Nebanice 3 | Macholán et al. 2008 | Czechia | 50.114 | 12.470 | 0.82 |
| Dureje2012 | 223 | Novy Kostel | Macholán et al. 2008 | Czechia | 50.218 | 12.436 | 0.06 |
| Dureje2012 | 224 | Nova Role | Macholán et al. 2008 | Czechia | 50.273 | 12.796 | 0.79 |
| Dureje2012 | 225 | Nova Ves (Cheb) | Macholán et al. 2008 | Czechia | 50.178 | 12.421 | 0.16 |
| Dureje2012 | 226 | Nova Ves (SO) 1 | Macholán et al. 2008 | Czechia | 50.085 | 12.774 | 0.99 |
| Dureje2012 | 227 | Nova Ves (SO) 2 | Macholán et al. 2008 | Czechia | 50.085 | 12.775 | 1 |
| Dureje2012 | 228 | Nova Ves (SO) 3 | Macholán et al. 2008 | Czechia | 50.085 | 12.776 | 0.98 |
| Dureje2012 | 229 | Obilna1 | Macholán et al. 2008 | Czechia | 50.095 | 12.473 | 0.91 |
| Dureje2012 | 230 | Okrouhla | Macholán et al. 2008 | Czechia | 50.062 | 12.489 | 0.64 |
| Dureje2012 | 231 | Osvinov | Macholán et al. 2008 | Czechia | 50.354 | 13.030 | 0.98 |
| Dureje2012 | 232 | Plesna | Macholán et al. 2008 | Czechia | 50.219 | 12.340 | 0.23 |
| Dureje2012 | 234 | Pocerny 1 | Macholán et al. 2008 | Czechia | 50.234 | 12.807 | 0.93 |
| Dureje2012 | 235 | Pocerny 2 | Macholán et al. 2008 | Czechia | 50.239 | 12.807 | 0.94 |
| Dureje2012 | 236 | Polna | Macholán et al. 2008 | Czechia | 50.153 | 12.246 | 0.19 |
| Dureje2012 | 237 | Poustka 1 | Macholán et al. 2008 | Czechia | 50.146 | 12.288 | 0.26 |
| Dureje2012 | 238 | Poustka 2 | Macholán et al. 2008 | Czechia | 50.141 | 12.301 | 0.17 |
| Dureje2012 | 239 | Podboransky Rohozec | Macholán et al. 2008 | Czechia | 50.214 | 13.263 | 0.99 |
| Dureje2012 | 240 | Radvanov | Macholán et al. 2008 | Czechia | 50.201 | 12.578 | 1 |
| Dureje2012 | 242 | Rudolec 1 | Macholán et al. 2008 | Czechia | 50.133 | 12.615 | 0.89 |
| Dureje2012 | 243 | Rudolec 2 | Macholán et al. 2008 | Czechia | 50.131 | 12.618 | 0.96 |
| Dureje2012 | 244 | Rudolec 3 | Macholán et al. 2008 | Czechia | 50.133 | 12.612 | 0.79 |
| Dureje2012 | 245 | Sedlecko | Macholán et al. 2008 | Czechia | 50.237 | 12.958 | 0.98 |
| Dureje2012 | 246 | Skalka (Hazlov) | Macholán et al. 2008 | Czechia | 50.179 | 12.268 | 0.14 |
| Dureje2012 | 247 | Skalka (Cheb) | Macholán et al. 2008 | Czechia | 50.098 | 12.284 | 0.3 |
| Dureje2012 | 248 | Smrciny | Macholán et al. 2008 | Czechia | 50.251 | 12.184 | 0.03 |
| Dureje2012 | 249 | Spalena | Macholán et al. 2008 | Czechia | 50.219 | 12.421 | 0 |
| Dureje2012 | 250 | Stary Rybnik | Macholán et al. 2008 | Czechia | 50.163 | 12.354 | 0.28 |
| Dureje2012 | 251 | Stare Sedlo | Macholán et al. 2008 | Czechia | 50.174 | 12.712 | 0.99 |
| Dureje2012 | 252 | Straz nad Ohri | Macholán et al. 2008 | Czechia | 50.354 | 13.039 | 1 |
| Dureje2012 | 255 | Strizov | Macholán et al. 2008 | Czechia | 50.098 | 12.358 | 0.24 |
| Dureje2012 | 256 | Stara Voda | Macholán et al. 2008 | Czechia | 49.995 | 12.591 | 1 |
| Dureje2012 | 257 | Sucha | Macholán et al. 2008 | Czechia | 50.167 | 12.392 | 0.29 |
| Dureje2012 | 258 | Svatava | Macholán et al. 2008 | Czechia | 50.191 | 12.629 | 0.79 |
| Dureje2012 | 259 | Svaty Kriz | Macholán et al. 2008 | Czechia | 50.053 | 12.355 | 0.3 |
| Dureje2012 | 260 | Telec | Macholán et al. 2008 | Czechia | 50.121 | 13.050 | 1 |
| Dureje2012 | 261 | Tesetice | Macholán et al. 2008 | Czechia | 50.162 | 13.088 | 1 |
| Dureje2012 | 263 | Trojmezi | Macholán et al. 2008 | Czechia | 50.303 | 12.145 | 0.13 |
| Dureje2012 | 264 | Tyniste 1 | Macholán et al. 2008 | Czechia | 50.148 | 13.174 | 0.94 |
| Dureje2012 | 265 | Tyniste 2 | Macholán et al. 2008 | Czechia | 50.149 | 13.173 | 0.97 |
| Dureje2012 | 267 | Vintirov | Macholán et al. 2008 | Czechia | 50.234 | 12.715 | 1 |
| Dureje2012 | 268 | Vojtanov | Macholán et al. 2008 | Czechia | 50.168 | 12.329 | 0.29 |
| Dureje2012 | 269 | Vrbicka | Macholán et al. 2008 | Czechia | 50.178 | 13.293 | 1 |
| Dureje2012 | 1 | Burg | Prager et al. 1993, 1997 | Germany | 54.433 | 11.200 | 0.955 |

| | | | | | | | |
|---|---|---|---|---|---|---|---|
| Dureje2012 | 2 | Gammendorf | Prager et al. 1993, 1997 | Germany | 54.500 | 11.150 | 1 |
| Dureje2012 | 3 | Teschendorf | Prager et al. 1993, 1997 | Germany | 54.433 | 11.117 | 1 |
| Dureje2012 | 4 | Schashagen | Prager et al. 1993, 1997 | Germany | 54.133 | 10.883 | 0.81 |
| Dureje2012 | 5 | Lensahn | Prager et al. 1993, 1997 | Germany | 54.217 | 10.883 | 0.833 |
| Dureje2012 | 6 | Oldenburg | Prager et al. 1993, 1997 | Germany | 54.300 | 10.883 | 0.688 |
| Dureje2012 | 7 | Sieversdorf | Prager et al. 1993, 1997 | Germany | 54.200 | 10.567 | 0.388 |
| Dureje2012 | 8 | Dannau | Prager et al. 1993, 1997 | Germany | 54.233 | 10.533 | 0.833 |
| Dureje2012 | 9 | Bokhorst | Prager et al. 1993, 1997 | Germany | 54.099 | 10.109 | 0.013 |
| Dureje2012 | 10 | Heidmühlen | Prager et al. 1993, 1997 | Germany | 53.950 | 10.083 | 0 |
| Dureje2012 | 11 | Neumünster | Prager et al. 1993, 1997 | Germany | 54.067 | 9.983 | 0.023 |
| Dureje2012 | 12 | Hamdorf | Prager et al. 1993, 1997 | Germany | 54.217 | 9.833 | 0 |
| Dureje2012 | 13 | Lübeck | Ferris et al. 1983 | Germany | 53.867 | 10.683 | 0 |
| Dureje2012 | 14 | Weitendorf | Dureje et al. (2012) | Germany | 53.897 | 11.356 | 0.1 |
| Dureje2012 | 15 | Lübz | Dureje et al. (2012) | Germany | 53.474 | 11.994 | 0.114 |
| Dureje2012 | 16 | Suckow | Dureje et al. (2012) | Germany | 53.412 | 12.328 | 0 |
| Dureje2012 | 17 | Hamersen-Hornfeld | Dureje et al. (2012) | Germany | 53.254 | 9.481 | 0 |
| Dureje2012 | 18 | Mützdorf | Dureje et al. (2012) | Germany | 53.052 | 12.219 | 0 |
| Dureje2012 | 19 | Rehfeld | Dureje et al. (2012) | Germany | 52.944 | 12.329 | 0 |
| Dureje2012 | 20 | Kümmernitz | Dureje et al. (2012) | Germany | 52.854 | 12.219 | 0 |
| Dureje2012 | 21 | Behrendorf-Berge | Dureje et al. (2012) | Germany | 52.820 | 11.988 | 0 |
| Dureje2012 | 22 | Lindtorf | Dureje et al. (2012) | Germany | 52.686 | 11.916 | 0.2 |
| Dureje2012 | 23 | Kalitz | Dureje et al. (2012) | Germany | 52.098 | 12.019 | 0 |
| Dureje2012 | 24 | Kerchau 2 | Dureje et al. (2012) | Germany | 52.026 | 12.141 | 0 |
| Dureje2012 | 25 | Gröna-Gnetsch | Dureje et al. (2012) | Germany | 51.756 | 11.741 | 0 |
| Dureje2012 | 26 | Gebenbach | Dureje et al. (2012) | Germany | 49.537 | 11.875 | 0 |
| Dureje2012 | 27 | Pessensricht | Dureje et al. (2012) | Germany | 49.445 | 11.664 | 0 |
| Dureje2012 | 28 | Frechetsfeld | Dureje et al. (2012) | Germany | 49.438 | 11.616 | 0 |
| Dureje2012 | 29 | Unterkatzbach | Dureje et al. (2012) | Germany | 49.436 | 12.273 | 0.133 |
| Dureje2012 | 30 | Günzenhausen | Dureje et al. (2012) | Germany | 48.326 | 11.602 | 0 |
| Dureje2012 | 31 | München | Dureje et al. (2012) | Germany | 48.150 | 11.433 | 0.133 |
| Dureje2012 | 32 | Sonnenham | Dureje et al. (2012) | Germany | 47.942 | 11.556 | 0.05 |
| Dureje2012 | 33 | Palnkam 39 | Dureje et al. (2012) | Germany | 47.895 | 11.663 | 0 |
| Dureje2012 | 34 | Degerndorf | Dureje et al. (2012) | Germany | 47.875 | 11.386 | 0 |
| Dureje2012 | 35 | Attenkam 5 | Dureje et al. (2012) | Germany | 47.872 | 11.363 | 0 |
| Dureje2012 | 36 | Reinstorf | Dureje et al. (2012) | Germany | 53.848 | 11.640 | 1 |
| Dureje2012 | 37 | Lalendorf | Dureje et al. (2012) | Germany | 53.758 | 12.494 | 1 |
| Dureje2012 | 38 | Groß Wokern | Dureje et al. (2012) | Germany | 53.751 | 12.491 | 1 |
| Dureje2012 | 39 | Lindhorst, Uckerland | Dureje et al. (2012) | Germany | 53.443 | 13.768 | 1 |
| Dureje2012 | 40 | Grimme | Dureje et al. (2012) | Germany | 53.425 | 14.156 | 1 |
| Dureje2012 | 41 | Blindow, Prenzlau | Dureje et al. (2012) | Germany | 53.351 | 13.887 | 1 |
| Dureje2012 | 42 | Hohenstein, Strausberg | Dureje et al. (2012) | Germany | 52.568 | 13.968 | 1 |
| Dureje2012 | 43 | Lauchhammer | Dureje et al. (2012) | Germany | 51.468 | 13.740 | 0.88 |
| Dureje2012 | 44 | Elsterwerda | Dureje et al. (2012) | Germany | 51.454 | 13.529 | 1 |
| Dureje2012 | 61 | Remderoda | Teeter et al. 2010 | Germany | 50.938 | 11.524 | 0.001 |
| Dureje2012 | 62 | Benkendorf | Teeter et al. 2010 | Germany | 51.515 | 11.822 | 0 |
| Dureje2012 | 63 | Doellnitz-Halle | Teeter et al. 2010 | Germany | 51.408 | 12.024 | 0.013 |
| Dureje2012 | 64 | Borau bei Weissenfels | Teeter et al. 2010 | Germany | 51.201 | 12.005 | 0.004 |
| Dureje2012 | 65 | Burgliebenau | Teeter et al. 2010 | Germany | 51.393 | 12.042 | 0 |
| Dureje2012 | 66 | Muschwitz bei Weissenfels | Teeter et al. 2010 | Germany | 51.193 | 12.120 | 0.027 |
| Dureje2012 | 67 | Zeitz | Teeter et al. 2010 | Germany | 51.039 | 12.140 | 0.013 |
| Dureje2012 | 68 | Grosspoerthen bei Zeitz | Teeter et al. 2010 | Germany | 50.998 | 12.170 | 0.023 |
| Dureje2012 | 69 | Nissma bei Kayna | Teeter et al. 2010 | Germany | 51.018 | 12.280 | 0.027 |
| Dureje2012 | 70 | Borna | Teeter et al. 2010 | Germany | 51.124 | 12.497 | 0.059 |
| Dureje2012 | 71 | Floessberg | Teeter et al. 2010 | Germany | 51.123 | 12.589 | 0.06 |
| Dureje2012 | 72 | Trebishain bei Floessberg | Teeter et al. 2010 | Germany | 51.114 | 12.613 | 0.056 |
| Dureje2012 | 73 | Thallwitz | Teeter et al. 2010 | Germany | 51.431 | 12.684 | 0.052 |
| Dureje2012 | 74 | Nischwitz | Teeter et al. 2010 | Germany | 51.393 | 12.715 | 0.092 |
| Dureje2012 | 75 | Dehnitz b. Wurzen, Family Lehne | Teeter et al. 2010 | Germany | 51.351 | 12.734 | 0.094 |
| Dureje2012 | 76 | Dehnitz/NSI | Teeter et al. 2010 | Germany | 51.353 | 12.735 | 0.094 |
| Dureje2012 | 77 | Lueptitz | Teeter et al. 2010 | Germany | 51.393 | 12.771 | 0.1 |
| Dureje2012 | 78 | Gniebitz bei Trossin | Teeter et al. 2010 | Germany | 51.612 | 12.784 | 0.029 |
| Dureje2012 | 79 | Trebelshain | Teeter et al. 2010 | Germany | 51.357 | 12.830 | 0.151 |
| Dureje2012 | 80 | Zschirla | Teeter et al. 2010 | Germany | 51.131 | 12.847 | 0.711 |
| Dureje2012 | 81 | Mehderitzsch/Losswig | Teeter et al. 2010 | Germany | 51.504 | 13.050 | 0.066 |
| Dureje2012 | 82 | Kreischau | Teeter et al. 2010 | Germany | 51.570 | 13.031 | 0.086 |
| Dureje2012 | 83 | Hohenlauft, by Rosswein | Teeter et al. 2010 | Germany | 51.065 | 13.148 | 0.795 |
| Dureje2012 | 84 | Troischau, by Rosswein | Teeter et al. 2010 | Germany | 51.072 | 13.168 | 0.748 |
| Dureje2012 | 85 | Wilsdruff | Teeter et al. 2010 | Germany | 51.051 | 13.538 | 0.863 |
| Dureje2012 | 86 | Lohmen | Teeter et al. 2010 | Germany | 50.984 | 13.996 | 0.803 |

| | | | | | | | |
|---|---|---|---|---|---|---|---|
| Dureje2012 | 87 | Pulsnitz | Teeter et al. 2010 | Germany | 51.181 | 14.015 | 0.921 |
| Dureje2012 | 88 | Kamenz, Museum | Teeter et al. 2010 | Germany | 51.270 | 14.093 | 0.822 |
| Dureje2012 | 89 | Kamenz OT Wiesa | Teeter et al. 2010 | Germany | 51.270 | 14.093 | 0.876 |
| Dureje2012 | 90 | Deutschbaselitz | Teeter et al. 2010 | Germany | 51.287 | 14.148 | 0.81 |
| Dureje2012 | 91 | Piskowitz | Teeter et al. 2010 | Germany | 51.284 | 14.188 | 0.864 |
| Dureje2012 | 92 | Skerbersdorf | Teeter et al. 2010 | Germany | 51.501 | 14.811 | 0.854 |
| Dureje2012 | 93 | Friedersdorf bei Goerlitz | Teeter et al. 2010 | Germany | 51.096 | 14.868 | 0.94 |
| Dureje2012 | 94 | Goerlitz, Tierpark | Teeter et al. 2010 | Germany | 51.142 | 14.980 | 0.946 |
| Dureje2012 | 95 | Augsburg (quail) | Tucker et al. 1992, Payseur et al. 2004, Božíková et al. 2005, Teeter et al. 2008, 2010 | Germany | 48.348 | 10.913 | 0.054 |
| Dureje2012 | 96 | Augsburg (birdhouse) | Tucker et al. 1992, Payseur et al. 2004, Božíková et al. 2005, Teeter et al. 2008, 2010 | Germany | 48.348 | 10.913 | 0 |
| Dureje2012 | 97 | Augsburg (camel) | Tucker et al. 1992, Payseur et al. 2004, Božíková et al. 2005, Teeter et al. 2008, 2010 | Germany | 48.346 | 10.917 | 0.02 |
| Dureje2012 | 98 | Ebersbach (farm building) | Tucker et al. 1992, Payseur et al. 2004, Božíková et al. 2005, Teeter et al. 2008, 2010 | Germany | 48.389 | 11.441 | 0.031 |
| Dureje2012 | 99 | Ebersbach (chicken pen) | Tucker et al. 1992, Payseur et al. 2004, Božíková et al. 2005, Teeter et al. 2008, 2010 | Germany | 48.389 | 11.441 | 0 |
| Dureje2012 | 100 | Kammerberg-Zandt | Tucker et al. 1992, Payseur et al. 2004, Božíková et al. 2005, Teeter et al. 2008, 2010 | Germany | 48.371 | 11.518 | 0.035 |
| Dureje2012 | 101 | Kammerberg-Hartl (cow barn) | Tucker et al. 1992, Payseur et al. 2004, Božíková et al. 2005, Teeter et al. 2008, 2010 | Germany | 48.372 | 11.518 | 0.049 |
| Dureje2012 | 102 | Kammerberg-Hartl (chicken) | Tucker et al. 1992, Payseur et al. 2004, Božíková et al. 2005, Teeter et al. 2008, 2010 | Germany | 48.372 | 11.518 | 0 |
| Dureje2012 | 103 | Bachenhausen | Tucker et al. 1992, Payseur et al. 2004, Božíková et al. 2005, Teeter et al. 2008, 2010 | Germany | 48.361 | 11.536 | 0.064 |
| Dureje2012 | 104 | Appercha | Tucker et al. 1992, Payseur et al. 2004, Božíková et al. 2005, Teeter et al. 2008, 2010 | Germany | 48.374 | 11.570 | 0.064 |
| Dureje2012 | 105 | Gesselthausen-Ziigletrumm | Tucker et al. 1992, Payseur et al. 2004, Božíková et al. 2005, Teeter et al. 2008, 2010 | Germany | 48.366 | 11.609 | 0.137 |
| Dureje2012 | 106 | Gesselthausen-Warta | Tucker et al. 1992, Payseur et al. 2004, Božíková et al. 2005, Teeter et al. 2008, 2010 | Germany | 48.367 | 11.608 | 0.112 |
| Dureje2012 | 107 | Giesenbach | Tucker et al. 1992, Payseur et al. 2004, Božíková et al. 2005, Teeter et al. 2008, 2010 | Germany | 48.385 | 11.615 | 0.113 |
| Dureje2012 | 108 | Eberspoint | Tucker et al. 1992, Payseur et al. 2004, Božíková et al. 2005, Teeter et al. 2008, 2010 | Germany | 48.421 | 11.629 | 0.182 |
| Dureje2012 | 109 | Thalhausen-Kranzberg | Tucker et al. 1992, Payseur et al. 2004, Božíková et al. 2005, Teeter et al. 2008, 2010 | Germany | 48.427 | 11.676 | 0.256 |
| Dureje2012 | 110 | Giggenhausen/Neufahrn | Tucker et al. 1992, Payseur et al. 2004, Božíková et al. 2005, Teeter et al. 2008, 2010 | Germany | 48.363 | 11.649 | 0.108 |
| Dureje2012 | 111 | Massenhausen/Neufahrn | Tucker et al. 1992, Payseur et al. 2004, Božíková et al. 2005, Teeter et al. 2008, 2010 | Germany | 48.347 | 11.636 | 0.223 |
| Dureje2012 | 112 | Neufahrn bei Freising | Tucker et al. 1992, Payseur et al. 2004, Božíková et al. 2005, Teeter et al. 2008, 2010 | Germany | 48.321 | 11.659 | 0.414 |
| Dureje2012 | 113 | Pulling-Petryszak | Tucker et al. 1992, Payseur et al. 2004, Božíková et al. 2005, Teeter et al. 2008, 2010 | Germany | 48.364 | 11.700 | 0.543 |
| Dureje2012 | 114 | Pulling-Appels | Tucker et al. 1992, Payseur et al. 2004, Božíková et al. 2005, Teeter et al. 2008, 2010 | Germany | 48.364 | 11.706 | 0.596 |
| Dureje2012 | 115 | Achering | Tucker et al. 1992, Payseur et al. 2004, Božíková et al. 2005, Teeter et al. 2008, 2010 | Germany | 48.342 | 11.708 | 0.687 |
| Dureje2012 | 116 | Freising | Tucker et al. 1992, Payseur et al. 2004, Božíková et al. 2005, Teeter et al. 2008, 2010 | Germany | 48.388 | 11.733 | 0.728 |
| Dureje2012 | 117 | Tüntenhausen | Tucker et al. 1992, Payseur et al. 2004, Božíková et al. 2005, Teeter et al. 2008, 2010 | Germany | 48.429 | 11.750 | 0.722 |
| Dureje2012 | 118 | Rudlfing (furniture) | Tucker et al. 1992, Payseur et al. 2004, Božíková et al. 2005, Teeter et al. 2008, 2010 | Germany | 48.409 | 11.819 | 0.765 |
| Dureje2012 | 119 | Rudlfing (silo) | Tucker et al. 1992, Payseur et al. 2004, Božíková et al. 2005, Teeter et al. 2008, 2010 | Germany | 48.409 | 11.819 | 1 |

| | | | | | | | |
|---|---|---|---|---|---|---|---|
| Dureje2012 | 120 | Gut Wildschwaig | Tucker et al. 1992, Payseur et al. 2004, Božíková et al. 2005, Teeter et al. 2008, 2010 | Germany | 48.324 | 11.776 | 0.764 |
| Dureje2012 | 121 | Schwaig | Tucker et al. 1992, Payseur et al. 2004, Božíková et al. 2005, Teeter et al. 2008, 2010 | Germany | 48.338 | 11.845 | 0.829 |
| Dureje2012 | 122 | Dornhaselbach | Tucker et al. 1992, Payseur et al. 2004, Božíková et al. 2005, Teeter et al. 2008, 2010 | Germany | 48.500 | 11.933 | 0.756 |
| Dureje2012 | 123 | Tittenkofen (grain attic) | Tucker et al. 1992, Payseur et al. 2004, Božíková et al. 2005, Teeter et al. 2008, 2010 | Germany | 48.351 | 11.958 | 0.846 |
| Dureje2012 | 124 | Tittenkofen (chicken) | Tucker et al. 1992, Payseur et al. 2004, Božíková et al. 2005, Teeter et al. 2008, 2010 | Germany | 48.351 | 11.958 | 0 |
| Dureje2012 | 125 | Hörgersdorf | Tucker et al. 1992, Payseur et al. 2004, Božíková et al. 2005, Teeter et al. 2008, 2010 | Germany | 48.301 | 12.058 | 0.846 |
| Dureje2012 | 126 | Sonnendorf (feed room) | Tucker et al. 1992, Payseur et al. 2004, Božíková et al. 2005, Teeter et al. 2008, 2010 | Germany | 48.234 | 11.907 | 0.846 |
| Dureje2012 | 127 | Sonnendorf (kitchen) | Tucker et al. 1992, Payseur et al. 2004, Božíková et al. 2005, Teeter et al. 2008, 2010 | Germany | 48.234 | 11.907 | 1 |
| Dureje2012 | 128 | Atting | Tucker et al. 1992, Payseur et al. 2004, Božíková et al. 2005, Teeter et al. 2008, 2010 | Germany | 48.351 | 12.117 | 0.905 |
| Dureje2012 | 129 | Bründl | Tucker et al. 1992, Payseur et al. 2004, Božíková et al. 2005, Teeter et al. 2008, 2010 | Germany | 48.404 | 12.323 | 0.85 |
| Dureje2012 | 130 | Attenham | Tucker et al. 1992, Payseur et al. 2004, Božíková et al. 2005, Teeter et al. 2008, 2010 | Germany | 48.388 | 12.687 | 0.875 |
| Dureje2012 | 131 | Mitterskirchen | Tucker et al. 1992, Payseur et al. 2004, Božíková et al. 2005, Teeter et al. 2008, 2010 | Germany | 48.350 | 12.794 | 0.923 |
| Dureje2012 | 132 | Simbach (hay barn) | Tucker et al. 1992, Payseur et al. 2004, Božíková et al. 2005, Teeter et al. 2008, 2010 | Germany | 48.267 | 13.023 | 0.866 |
| Dureje2012 | 133 | Simbach (chicken) | Tucker et al. 1992, Payseur et al. 2004, Božíková et al. 2005, Teeter et al. 2008, 2010 | Germany | 48.267 | 13.023 | 1 |
| Dureje2012 | 134 | Simbach (furniture room) | Tucker et al. 1992, Payseur et al. 2004, Božíková et al. 2005, Teeter et al. 2008, 2010 | Germany | 48.267 | 13.023 | 1 |
| Dureje2012 | 135 | Simbach (grain attic) | Tucker et al. 1992, Payseur et al. 2004, Božíková et al. 2005, Teeter et al. 2008, 2010 | Germany | 48.267 | 13.023 | 1 |
| Dureje2012 | 136 | Simbach (farm bldg) | Tucker et al. 1992, Payseur et al. 2004, Božíková et al. 2005, Teeter et al. 2008, 2010 | Germany | 48.267 | 13.024 | 1 |
| Dureje2012 | 137 | Konigsaich | Tucker et al. 1992, Payseur et al. 2004, Božíková et al. 2005, Teeter et al. 2008, 2010 | Germany | 48.203 | 12.997 | 0.917 |
| Dureje2012 | 148 | Benk | Macholán et al. 2008 | Germany | 50.177 | 11.863 | 0.03 |
| Dureje2012 | 167 | Grassemann | Macholán et al. 2008 | Germany | 50.019 | 11.788 | 0 |
| Dureje2012 | 169 | Hammermuehle 1 | Macholán et al. 2008 | Germany | 50.101 | 12.229 | 0.04 |
| Dureje2012 | 170 | Hammermuehle 2 | Macholán et al. 2008 | Germany | 50.100 | 12.229 | 0.21 |
| Dureje2012 | 172 | Hebanz | Macholán et al. 2008 | Germany | 50.117 | 12.041 | 0.06 |
| Dureje2012 | 175 | Hoechstaedt-Zelch | Macholán et al. 2008 | Germany | 50.087 | 12.105 | 0 |
| Dureje2012 | 176 | Hohenberg | Macholán et al. 2008 | Germany | 50.098 | 12.224 | 0 |
| Dureje2012 | 189 | Kleinwerndern | Macholán et al. 2008 | Germany | 50.001 | 12.020 | 0 |
| Dureje2012 | 194 | Kothigenbibersbach | Macholán et al. 2008 | Germany | 50.082 | 12.159 | 0.1 |
| Dureje2012 | 201 | Kuebelhof1 | Macholán et al. 2008 | Germany | 50.195 | 11.441 | 0 |
| Dureje2012 | 203 | Lehsten | Macholán et al. 2008 | Germany | 50.119 | 11.917 | 0.04 |
| Dureje2012 | 211 | Meierhof (Weissenstadt) | Macholán et al. 2008 | Germany | 50.071 | 11.908 | 0 |
| Dureje2012 | 216 | Muenchberg | Macholán et al. 2008 | Germany | 50.190 | 11.789 | 0.03 |
| Dureje2012 | 221 | Neuenreuth8 | Macholán et al. 2008 | Germany | 50.088 | 12.134 | 0.1 |
| Dureje2012 | 222 | Neuenreuth | Macholán et al. 2008 | Germany | 50.088 | 12.129 | 0.07 |
| Dureje2012 | 233 | Ploesberg | Macholán et al. 2008 | Germany | 50.196 | 12.123 | 0.05 |
| Dureje2012 | 241 | Roeslau | Macholán et al. 2008 | Germany | 50.082 | 11.989 | 0 |
| Dureje2012 | 253 | Straas 1 | Macholán et al. 2008 | Germany | 50.182 | 11.766 | 0.01 |
| Dureje2012 | 254 | Straas 2 | Macholán et al. 2008 | Germany | 50.181 | 11.762 | 0.01 |
| Dureje2012 | 262 | Thierstein | Macholán et al. 2008 | Germany | 50.108 | 12.110 | 0.09 |
| Dureje2012 | 266 | Unterweissenbach | Macholán et al. 2008 | Germany | 50.157 | 12.103 | 0.01 |
| Dureje2012 | 270 | Weidessgruen 1 | Macholán et al. 2008 | Germany | 50.167 | 11.663 | 0.01 |
| Dureje2012 | 271 | Weidessgruen 2 | Macholán et al. 2008 | Germany | 50.301 | 11.744 | 0 |
| Dureje2012 | 272 | Hiddensee Island | Zimmermann 1949 | Germany | 54.533 | 13.100 | 1 |
| Dureje2012 | 273 | Hiddensee Island | Zimmermann 1949 | Germany | 54.000 | 11.433 | 1 |
| Dureje2012 | 274 | Fehmarn Island | Zimmermann 1949 | Germany | 54.433 | 11.200 | 1 |
| Dureje2012 | 275 | Oldenburg, Holstein | Zimmermann 1949 | Germany | 54.300 | 10.883 | 1 |
| Dureje2012 | 276 | Lichtenwalde | Zimmermann 1949 | Germany | 50.883 | 13.017 | 1 |

| | | | | | | | |
|---|---|---|---|---|---|---|---|
| Dureje2012 | 277 | Parsberg/Oberpfalz | Zimmermann 1949, Kraft 1985 | Germany | 49.167 | 11.717 | 1 |
| Dureje2012 | 278 | Amberg | Zimmermann 1949 | Germany | 49.450 | 11.850 | 1 |
| Dureje2012 | 279 | Neumarkt | Zimmermann 1949 | Germany | 49.283 | 11.450 | 1 |
| Dureje2012 | 280 | Burglengenfeld | Zimmermann 1949 | Germany | 49.217 | 12.033 | 1 |
| Dureje2012 | 281 | Parsberg | Zimmermann 1949 | Germany | 49.167 | 11.717 | 1 |
| Dureje2012 | 282 | Deggendorf | Zimmermann 1949 | Germany | 48.833 | 12.967 | 1 |
| Dureje2012 | 283 | Frauenberg | Kraft 1985 | Germany | 48.783 | 13.767 | 1 |
| Dureje2012 | 284 | Osterhofen | Zimmermann 1949 | Germany | 48.700 | 13.017 | 1 |
| Dureje2012 | 285 | Dingolfing | Kraft 1985 | Germany | 48.633 | 12.483 | 1 |
| Dureje2012 | 286 | Passau | Zimmermann 1949 | Germany | 48.567 | 13.450 | 1 |
| Dureje2012 | 287 | Moosburg | Zimmermann 1949 | Germany | 48.467 | 11.933 | 1 |
| Dureje2012 | 288 | Weisleithen | Kraft 1985 | Germany | 48.333 | 13.067 | 1 |
| Dureje2012 | 289 | Erding | Zimmermann 1949 | Germany | 48.300 | 11.900 | 1 |
| Dureje2012 | 290 | Altötting | Zimmermann 1949, Kraft 1985 | Germany | 48.233 | 12.683 | 1 |
| Dureje2012 | 291 | München-Trudering | Zimmermann 1949 | Germany | 48.117 | 11.667 | 1 |
| Dureje2012 | 292 | Assling | Zimmermann 1949 | Germany | 48.000 | 12.000 | 1 |
| Dureje2012 | 293 | Maising b. Starnberg | Zimmermann 1949 | Germany | 49.983 | 11.283 | 1 |
| Dureje2012 | 294 | Traunstein | Zimmermann 1949 | Germany | 47.867 | 12.650 | 1 |
| Dureje2012 | 295 | Langbalig, Flensburg | Zimmermann 1949 | Germany | 54.800 | 9.633 | 0.5 |
| Dureje2012 | 296 | Unewatt, Flensburg | Zimmermann 1949 | Germany | 54.783 | 9.650 | 0.5 |
| Dureje2012 | 297 | near Schwerin | Zimmermann 1949 | Germany | 53.633 | 11.417 | 0.5 |
| Dureje2012 | 298 | Melchow | Zimmermann 1949 | Germany | 52.783 | 13.700 | 0.5 |
| Dureje2012 | 299 | Saarmund, Nuthetal | Zimmermann 1949 | Germany | 52.350 | 13.100 | 0.5 |
| Dureje2012 | 300 | Sulzbach | Zimmermann 1949, Kraft 1985 | Germany | 49.500 | 11.733 | 0.5 |
| Dureje2012 | 301 | Regensburg | Zimmermann 1949, Kraft 1985 | Germany | 49.000 | 12.100 | 0.5 |
| Dureje2012 | 302 | Erdinger Moos | Kraft 1985 | Germany | 48.333 | 11.800 | 0.5 |
| Dureje2012 | 303 | München | Kraft 1985 | Germany | 48.150 | 11.433 | 0.5 |
| Dureje2012 | 304 | Rimsting/Chiemsee | Kraft 1985 | Germany | 47.883 | 12.333 | 0.5 |
| Dureje2012 | 305 | Sylt Island | Zimmermann 1949 | Germany | 54.917 | 8.300 | 0 |
| Dureje2012 | 306 | Ellerdorf, Nortorf | Zimmermann 1949 | Germany | 54.200 | 9.833 | 0 |
| Dureje2012 | 307 | near Bremervörde | Zimmermann 1949 | Germany | 53.483 | 9.150 | 0 |
| Dureje2012 | 308 | Lüneburg | Zimmermann 1949 | Germany | 53.250 | 10.417 | 0 |
| Dureje2012 | 309 | Neu Kaliß | Zimmermann 1949 | Germany | 53.167 | 11.300 | 0 |
| Dureje2012 | 310 | Bad Wilsnack | Zimmermann 1949 | Germany | 52.950 | 11.950 | 0 |
| Dureje2012 | 311 | Berlin, Buch | Zimmermann 1949 | Germany | 52.633 | 13.500 | 0 |
| Dureje2012 | 312 | Posdam-Rehbrücke | Zimmermann 1949 | Germany | 52.350 | 13.100 | 0 |
| Dureje2012 | 313 | near Treuenbrietzen | Zimmermann 1949 | Germany | 52.083 | 12.867 | 0 |
| Dureje2012 | 314 | Waldenburg, Saxony | Zimmermann 1949 | Germany | 51.867 | 12.608 | 0 |
| Dureje2012 | 315 | Lettin, Halle | Zimmermann 1949 | Germany | 51.517 | 11.917 | 0 |
| Dureje2012 | 316 | Wülfershausen/Saale | Kraft 1985 | Germany | 50.333 | 10.350 | 0 |
| Dureje2012 | 317 | Breitenbrunn b. Wunsiedel | Kraft 1985 | Germany | 50.017 | 11.983 | 0 |
| Dureje2012 | 318 | Pottenstein | Zimmermann 1949 | Germany | 49.767 | 11.417 | 0 |
| Dureje2012 | 319 | Kleinlangheim | Kraft 1985 | Germany | 49.767 | 10.283 | 0 |
| Dureje2012 | 320 | Heroldsbach | Kraft 1985 | Germany | 49.683 | 11.000 | 0 |
| Dureje2012 | 321 | Grossmehring | Kraft 1985 | Germany | 48.767 | 11.533 | 0 |
| Dureje2012 | 322 | Oberwöhr | Kraft 1985 | Germany | 48.767 | 11.650 | 0 |
| Dureje2012 | 323 | Reichertshofen | Kraft 1985 | Germany | 48.667 | 11.467 | 0 |
| Dureje2012 | 324 | Pfaffenhofen | Kraft 1985 | Germany | 48.533 | 11.500 | 0 |
| Dureje2012 | 325 | Augsburg | Kraft 1985 | Germany | 48.350 | 10.917 | 0 |
| Dureje2012 | 326 | Dachau | Kraft 1985 | Germany | 48.250 | 11.433 | 0 |
| Dureje2012 | 327 | Planegg | Zimmermann 1949 | Germany | 48.100 | 11.417 | 0 |
| Dureje2012 | 328 | Wangen/ Obb. | Kraft 1985 | Germany | 48.017 | 11.400 | 0 |
| Dureje2012 | 329 | Allgäu | Zimmermann 1949 | Germany | 47.817 | 11.683 | 0 |
| Dureje2012 | 330 | Staltach b. Iffeldorf | Kraft 1985 | Germany | 47.783 | 11.317 | 0 |
| Dureje2012 | 331 | Schlehdorf/Kochelsee | Kraft 1985 | Germany | 47.650 | 11.317 | 0 |
| Dureje2012 | 332 | Kloster Ettal | Kraft 1985 | Germany | 47.567 | 11.100 | 0 |
| Dureje2012 | 45 | Białun | Dureje et al. (2012) | Poland | 53.610 | 14.855 | 1 |
| Dureje2012 | 46 | Parlino | Dureje et al. (2012) | Poland | 53.448 | 15.065 | 1 |
| Dureje2012 | 47 | Długoszyn | Dureje et al. (2012) | Poland | 52.464 | 15.078 | 1 |
| Dureje2012 | 48 | Śliwnik | Dureje et al. (2012) | Poland | 51.543 | 15.501 | 1 |
| Dureje2012 | 49 | Nowa Vieś | Dureje et al. (2012) | Poland | 51.267 | 15.411 | 1 |
| Dureje2012 | 59 | Turew | Ferris et al., 1983, Prager et al. 1996 | Poland | 52.064 | 16.818 | 1 |
| Jones2010 | 1 | Tromsø | Jones et al. (2010) | Norway | 69.649 | 18.955 | 0.25 |
| Jones2010 | 2 | Kjelhus | Jones et al. (2010) | Norway | 68.800 | 16.550 | 0.2 |
| Jones2010 | 3 | Strand | Jones et al. (2010) | Norway | 68.770 | 16.200 | 0 |
| Jones2010 | 4 | Korgen | Jones et al. (2010) | Norway | 66.077 | 13.815 | 0.23684 |
| Jones2010 | 5 | Tjøtta | Jones et al. (2010) | Norway | 65.824 | 12.426 | 0.2 |
| Jones2010 | 6 | Silvalen | Jones et al. (2010) | Norway | 65.980 | 12.290 | 0.17391 |
| Jones2010 | 7 | Andvågen | Jones et al. (2010) | Norway | 65.680 | 11.900 | 0 |
| Jones2010 | 7 | Brandsvika | Jones et al. (2010) | Norway | 65.670 | 11.910 | 0.09091 |
| Jones2010 | 7 | Kjul | Jones et al. (2010) | Norway | 65.650 | 11.960 | 0 |
| Jones2010 | 8 | Melskardet | Jones et al. (2010) | Norway | 63.700 | 9.650 | 0.33333 |
| Jones2010 | 9 | Trondheim | Jones et al. (2010) | Norway | 63.420 | 10.400 | 0 |
| Jones2010 | 10 | Rønningen | Jones et al. (2010) | Norway | 63.470 | 10.920 | 0 |
| Jones2010 | 11 | Titran | Jones et al. (2010) | Norway | 63.670 | 8.300 | 0.33333 |
| Jones2010 | 12 | Hemne | Jones et al. (2010) | Norway | 63.290 | 9.090 | 0.13636 |

| | | | | | | | |
|---|---|---|---|---|---|---|---|
| Jones2010 | 13 | Fiske | Jones et al. (2010) | Norway | 62.970 | 8.830 | 0 |
| Jones2010 | 14 | Gjerstad | Jones et al. (2010) | Norway | 62.970 | 8.720 | 0 |
| Jones2010 | 14 | Glærum | Jones et al. (2010) | Norway | 62.980 | 8.660 | 0 |
| Jones2010 | 15 | Mosenget | Jones et al. (2010) | Norway | 62.500 | 11.220 | 0 |
| Jones2010 | 16 | Nedrevoll | Jones et al. (2010) | Norway | 62.480 | 6.820 | 0.18182 |
| Jones2010 | 17 | Skjøngskaret | Jones et al. (2010) | Norway | 62.510 | 6.080 | 0 |
| Jones2010 | 17 | Gjøsund | Jones et al. (2010) | Norway | 62.500 | 6.050 | 0 |
| Jones2010 | 18 | Blindheim | Jones et al. (2010) | Norway | 62.390 | 6.590 | 0.11765 |
| Jones2010 | 19 | Midtbust | Jones et al. (2010) | Norway | 62.380 | 6.990 | 0.16667 |
| Jones2010 | 20 | Døving | Jones et al. (2010) | Norway | 62.300 | 7.250 | 0.14286 |
| Jones2010 | 20 | Muri | Jones et al. (2010) | Norway | 62.300 | 7.260 | 0 |
| Jones2010 | 21 | Borgund | Jones et al. (2010) | Norway | 62.040 | 5.350 | 0.14286 |
| Jones2010 | 22 | Nordfjordeid | Jones et al. (2010) | Norway | 61.906 | 5.991 | 0.11765 |
| Jones2010 | 23 | Sægrov | Jones et al. (2010) | Norway | 61.520 | 6.480 | 0.25 |
| Jones2010 | 24 | Førde | Jones et al. (2010) | Norway | 61.450 | 5.860 | 0.13235 |
| Jones2010 | 25 | Bøyum | Jones et al. (2010) | Norway | 61.410 | 6.740 | 0.21053 |
| Jones2010 | 26 | Ytri | Jones et al. (2010) | Norway | 61.490 | 7.600 | 0.30435 |
| Jones2010 | 27 | Vinstra | Jones et al. (2010) | Norway | 61.595 | 9.752 | 0.875 |
| Jones2010 | 28 | Gimmeland | Jones et al. (2010) | Norway | 60.300 | 5.400 | 0.0625 |
| Jones2010 | 28 | Frotveit | Jones et al. (2010) | Norway | 60.300 | 5.480 | 0.16667 |
| Jones2010 | 28 | Nesttun | Jones et al. (2010) | Norway | 60.320 | 5.350 | 0.33333 |
| Jones2010 | 29 | Pamperud | Jones et al. (2010) | Norway | 60.100 | 10.250 | 0.91667 |
| Jones2010 | 30 | Haugerud | Jones et al. (2010) | Norway | 60.050 | 10.870 | 0.95455 |
| Jones2010 | 31 | Tobøl | Jones et al. (2010) | Norway | 59.980 | 12.130 | 1 |
| Jones2010 | 32 | Brekka | Jones et al. (2010) | Norway | 59.660 | 10.780 | 1 |
| Jones2010 | 33 | Oslo | Jones et al. (2010) | Norway | 59.910 | 10.750 | 0 |
| Jones2010 | 34 | Randaberg | Jones et al. (2010) | Norway | 59.000 | 5.620 | 0.375 |
| Jones2010 | 35 | Berg | Jones et al. (2010) | Norway | 59.530 | 10.080 | 0.96053 |
| Jones2010 | 36 | Glenne | Jones et al. (2010) | Norway | 59.400 | 9.980 | 0.96875 |
| Jones2010 | 36 | Holtan | Jones et al. (2010) | Norway | 59.400 | 9.980 | 1 |
| Jones2010 | 36 | Svarstad | Jones et al. (2010) | Norway | 59.400 | 9.970 | 0.83333 |
| Jones2010 | 37 | Gurholt | Jones et al. (2010) | Norway | 59.290 | 9.720 | 0 |
| Jones2010 | 37 | Engelstad | Jones et al. (2010) | Norway | 59.280 | 9.710 | 0 |
| Jones2010 | 38 | Venstøp | Jones et al. (2010) | Norway | 59.240 | 9.610 | 0.08333 |
| Jones2010 | 39 | Lona | Jones et al. (2010) | Norway | 59.410 | 9.070 | 0.0625 |
| Jones2010 | 40 | Kjetså | Jones et al. (2010) | Norway | 58.500 | 7.770 | 0.25 |
| Jones2010 | 41 | Borhaug | Jones et al. (2010) | Norway | 58.100 | 6.590 | 0 |
| Jones2010 | 42 | Skogen | Jones et al. (2010) | Norway | 58.160 | 7.810 | 0.1 |
| Jones2010 | 43 | Steindal | Jones et al. (2010) | Norway | 58.250 | 8.380 | 0.2 |
| Jones2010 | 44 | Harestad | Jones et al. (2010) | Sweden | 57.840 | 11.830 | 1 |
| Jones2010 | 45 | Starrkärr | Jones et al. (2010) | Sweden | 57.900 | 12.020 | 1 |
| Jones2010 | 46 | Kallvik | Jones et al. (2010) | Sweden | 59.060 | 16.590 | 1 |
| Jones2010 | 47 | Ultuna | Jones et al. (2010) | Sweden | 59.810 | 17.650 | 1 |
| Jones2010 | 48 | Lindsdal | Jones et al. (2010) | Sweden | 56.730 | 16.300 | 1 |
| Jones2010 | 49 | Öland | Jones et al. (2010) | Sweden | 56.700 | 16.650 | 1 |
| Jones2010 | 49 | Ölands Skogsby | Jones et al. (2010) | Sweden | 56.620 | 16.500 | 1 |
| Jones2010 | 50 | Ö Karsbo | Jones et al. (2010) | Sweden | 56.700 | 16.050 | 1 |
| Jones2010 | 51 | Enderup | Jones et al. (2010) | Denmark | 55.272 | 8.694 | 1 |
| Macholan2003 | 1 | Turjance | Macholán et al. (2003) | Slovenia | 46.650 | 16.100 | 1 |
| Macholan2003 | 2 | Gornji Petrovci | Macholán et al. (2003) | Slovenia | 46.800 | 16.220 | 0.958 |
| Macholan2003 | 3 | Hodoš | Macholán et al. (2003) | Slovenia | 46.820 | 16.320 | 0.963 |
| Macholan2003 | 4 | Murska Sobota | Macholán et al. (2003) | Slovenia | 46.660 | 16.170 | 0.929 |
| Macholan2003 | 5 | Srednja Bistrica | Macholán et al. (2003) | Slovenia | 46.570 | 16.290 | 1 |
| Macholan2003 | 6 | Lendava | Macholán et al. (2003) | Slovenia | 46.560 | 16.450 | 0.958 |
| Macholan2003 | 7 | Slovenska Bistrica | Macholán et al. (2003) | Slovenia | 46.390 | 15.570 | 1 |
| Macholan2003 | 8 | Ormož | Macholán et al. (2003) | Slovenia | 46.410 | 16.150 | 1 |
| Macholan2003 | 9 | Središče ob Dravi | Macholán et al. (2003) | Slovenia | 46.390 | 16.270 | 0.933 |
| Macholan2003 | 10 | Vransko | Macholán et al. (2003) | Slovenia | 46.240 | 14.950 | 0.833 |
| Macholan2003 | 11 | Šmarje pri Jelšah | Macholán et al. (2003) | Slovenia | 46.230 | 15.520 | 0.967 |
| Macholan2003 | 12 | Boštanj | Macholán et al. (2003) | Slovenia | 46.010 | 15.290 | 1 |
| Macholan2003 | 13 | Mokro polje | Macholán et al. (2003) | Slovenia | 45.820 | 15.250 | 1 |
| Macholan2003 | 14 | Vinica | Macholán et al. (2003) | Slovenia | 45.460 | 15.250 | 0.833 |
| Macholan2003 | 15 | Kranj | Macholán et al. (2003) | Slovenia | 46.240 | 14.360 | 0.667 |
| Macholan2003 | 16 | Domžale | Macholán et al. (2003) | Slovenia | 46.140 | 14.600 | 0 |
| Macholan2003 | 17 | Ljubljana | Macholán et al. (2003) | Slovenia | 46.060 | 14.510 | 0.803 |
| Macholan2003 | 18 | Nova Gorica | Macholán et al. (2003) | Slovenia | 45.960 | 13.650 | 0 |
| Macholan2003 | 19 | Hotedršica | Macholán et al. (2003) | Slovenia | 45.930 | 14.140 | 0 |
| Macholan2003 | 20 | Pivka | Macholán et al. (2003) | Slovenia | 45.680 | 14.200 | 0 |
| Macholan2003 | 21 | Postojna | Macholán et al. (2003) | Slovenia | 45.770 | 14.210 | 0 |
| Macholan2003 | 22 | Ilirska Bistrica | Macholán et al. (2003) | Slovenia | 45.570 | 14.240 | 0 |
| Macholan2003 | 23 | Sečoveljske soline | Macholán et al. (2003) | Slovenia | 45.480 | 13.600 | 0.212 |
| Macholan2003 | 24 | Krkavče | Macholán et al. (2003) | Slovenia | 45.480 | 13.680 | 0.187 |
| Macholan2003 | 25 | Zmajevac | Macholán et al. (2003) | Croatia | 45.800 | 18.810 | 1 |
| Macholan2003 | 26 | Slavonski Brod | Macholán et al. (2003) | Croatia | 45.160 | 18.010 | 1 |
| Macholan2003 | 27 | Turo polje | Macholán et al. (2003) | Croatia | 45.720 | 16.200 | 0.833 |
| Macholan2003 | 28 | Savudrija | Macholán et al. (2003) | Croatia | 45.490 | 13.500 | 0 |
| Macholan2003 | 29 | Umag | Macholán et al. (2003) | Croatia | 45.430 | 13.520 | 0.333 |

| | | | | | | | |
|---|---|---|---|---|---|---|---|
| Macholan2003 | 30 | Baške Oštarije | Macholán et al. (2003) | Croatia | 44.530 | 15.170 | 0 |
| Macholan2003 | 31 | Pag | Macholán et al. (2003) | Croatia | 44.440 | 15.060 | 0.333 |
| Macholan2003 | 32 | Novigrad | Macholán et al. (2003) | Croatia | 44.180 | 15.550 | 0.167 |
| Macholan2003 | 33 | Dubrovnik | Macholán et al. (2003) | Croatia | 42.650 | 18.090 | 0 |
| Macholan2003 | 34 | Gornji Malovan | Macholán et al. (2003) | Bosnia and Herzegovina | 43.950 | 17.190 | 0.889 |
| Macholan2003 | 35 | Čapljina | Macholán et al. (2003) | Bosnia and Herzegovina | 43.110 | 17.700 | 0.119 |
| Macholan2003 | 36 | Popovo polje | Macholán et al. (2003) | Bosnia and Herzegovina | 42.880 | 18.000 | 0.212 |
| Macholan2003 | 37 | Ljubinje | Macholán et al. (2003) | Bosnia and Herzegovina | 42.950 | 18.090 | 0 |
| Macholan2003 | 38 | Kikinda | Macholán et al. (2003) | Serbia | 45.830 | 20.460 | 1 |
| Macholan2003 | 39 | Zrenjanin | Macholán et al. (2003) | Serbia | 45.380 | 20.390 | 1 |
| Macholan2003 | 40 | Vršačke planine | Macholán et al. (2003) | Serbia | 45.120 | 21.390 | 1 |
| Macholan2003 | 41 | Dubovac | Macholán et al. (2003) | Serbia | 44.800 | 21.210 | 1 |
| Macholan2003 | 42 | Kovin | Macholán et al. (2003) | Serbia | 44.750 | 20.980 | 0.778 |
| Macholan2003 | 43 | Belegiš | Macholán et al. (2003) | Serbia | 45.020 | 20.330 | 1 |
| Macholan2003 | 44 | Pančevački Rit | Macholán et al. (2003) | Serbia | 44.950 | 20.480 | 0.861 |
| Macholan2003 | 45 | Novi Sad | Macholán et al. (2003) | Serbia | 45.260 | 19.830 | 1 |
| Macholan2003 | 46 | Bačka Palanka | Macholán et al. (2003) | Serbia | 45.250 | 19.390 | 1 |
| Macholan2003 | 47 | Obrež | Macholán et al. (2003) | Serbia | 44.740 | 19.980 | 0.833 |
| Macholan2003 | 48 | Šabac | Macholán et al. (2003) | Serbia | 44.750 | 19.690 | 0.833 |
| Macholan2003 | 49 | Beograd | Macholán et al. (2003) | Serbia | 44.820 | 20.460 | 0.964 |
| Macholan2003 | 50 | Smederevo | Macholán et al. (2003) | Serbia | 44.660 | 20.930 | 0.87 |
| Macholan2003 | 51 | Zlot | Macholán et al. (2003) | Serbia | 44.020 | 21.980 | 1 |
| Macholan2003 | 52 | Aleksinac | Macholán et al. (2003) | Serbia | 43.540 | 21.710 | 0.667 |
| Macholan2003 | 53 | Dojkinci | Macholán et al. (2003) | Serbia | 43.230 | 22.800 | 0.824 |
| Macholan2003 | 54 | Kuršumlija | Macholán et al. (2003) | Serbia | 43.140 | 21.270 | 1 |
| Macholan2003 | 55 | Prokuplje | Macholán et al. (2003) | Serbia | 43.230 | 21.590 | 1 |
| Macholan2003 | 56 | Vladičin Han | Macholán et al. (2003) | Serbia | 42.710 | 22.070 | 1 |
| Macholan2003 | 57 | Besna Kobila | Macholán et al. (2003) | Serbia | 42.530 | 22.230 | 1 |
| Macholan2003 | 58 | Prohor Pčinjski | Macholán et al. (2003) | Serbia | 42.330 | 21.900 | 0.167 |
| Macholan2003 | 59 | Banja (Kosovo) | Macholán et al. (2003) | Kosovo | 42.720 | 20.770 | 1 |
| Macholan2003 | 60 | Zlatibor | Macholán et al. (2003) | Serbia | 43.730 | 19.700 | 1 |
| Macholan2003 | 61 | Mt. Tara | Macholán et al. (2003) | Serbia | 43.900 | 19.450 | 0.708 |
| Macholan2003 | 62 | Žabljak | Macholán et al. (2003) | Montenegro | 43.150 | 19.120 | 0.879 |
| Macholan2003 | 63 | Vilusi | Macholán et al. (2003) | Montenegro | 42.730 | 18.680 | 0 |
| Macholan2003 | 64 | Vrbanje | Macholán et al. (2003) | Montenegro | 42.550 | 18.530 | 0.333 |
| Macholan2003 | 65 | Boka Kotorska | Macholán et al. (2003) | Montenegro | 42.440 | 18.680 | 0.167 |
| Macholan2003 | 66 | Ulcinj | Macholán et al. (2003) | Montenegro | 41.930 | 19.210 | 0.13 |
| Macholan2003 | 67 | Virpazar | Macholán et al. (2003) | Montenegro | 42.240 | 19.090 | 0.083 |
| Macholan2003 | 68 | Vranjina | Macholán et al. (2003) | Montenegro | 42.280 | 19.130 | 0 |
| Macholan2003 | 69 | Podgorica | Macholán et al. (2003) | Montenegro | 42.440 | 19.260 | 0.167 |
| Macholan2003 | 70 | Plav | Macholán et al. (2003) | Montenegro | 42.600 | 19.940 | 1 |
| Macholan2003 | 71 | Arbanaško | Macholán et al. (2003) | North Macedonia | 42.220 | 21.980 | 0.333 |
| Macholan2003 | 72 | Orizari | Macholán et al. (2003) | North Macedonia | 41.940 | 22.340 | 0 |
| Macholan2003 | 73 | Veles | Macholán et al. (2003) | North Macedonia | 41.720 | 21.780 | 0.167 |
| Macholan2003 | 74 | Pepelište | Macholán et al. (2003) | North Macedonia | 41.520 | 22.120 | 0 |
| Macholan2003 | 75 | Strumica | Macholán et al. (2003) | North Macedonia | 41.440 | 22.640 | 0.167 |
| Macholan2003 | 76 | Nov Dojran | Macholán et al. (2003) | North Macedonia | 41.220 | 22.700 | 0.167 |
| Macholan2003 | 77 | Asamati | Macholán et al. (2003) | North Macedonia | 40.990 | 21.040 | 0.036 |
| Macholan2003 | 78 | Tiranë | Macholán et al. (2003) | Albania | 41.330 | 19.820 | 0.091 |
| Macholan2003 | 79 | Qeparo | Macholán et al. (2003) | Albania | 40.060 | 19.820 | 0.056 |
| Macholan2003 | 80 | Sarandë | Macholán et al. (2003) | Albania | 39.870 | 20.010 | 0.042 |
| Macholan2003 | 81 | Gorna Breznica | Macholán et al. (2003) | Bulgaria | 41.750 | 23.140 | 0.109 |
| Macholan2003 | 82 | Bansko | Macholán et al. (2003) | Bulgaria | 41.840 | 23.490 | 0.5 |
| Macholan2003 | 83 | Melnik | Macholán et al. (2003) | Bulgaria | 41.520 | 23.390 | 0 |
| Macholan2003 | 84 | Čudnite Mostove | Macholán et al. (2003) | Bulgaria | 41.820 | 24.590 | 0.333 |
| Macholan2003 | 85 | Stojkite | Macholán et al. (2003) | Bulgaria | 41.660 | 24.620 | 0.188 |
| Macholan2003 | 86 | Iskra, Rodopi | Macholán et al. (2003) | Bulgaria | 41.990 | 25.150 | 0 |
| Macholan2003 | 87 | Reselec | Macholán et al. (2003) | Bulgaria | 43.220 | 24.080 | 0.5 |
| Macholan2003 | 88 | General Toševo | Macholán et al. (2003) | Bulgaria | 43.700 | 28.030 | 0.708 |
| Macholan2003 | 89 | Vlaherna | Macholán et al. (2003) | Greece | 39.160 | 20.990 | 0 |
| Macholan2003 | 90 | Filippiada | Macholán et al. (2003) | Greece | 39.200 | 20.880 | 0 |
| Macholan2003 | 91 | Perama | Macholán et al. (2003) | Greece | 39.700 | 20.850 | 0.333 |
| Macholan2003 | 92 | Amphithea (Strouni) | Macholán et al. (2003) | Greece | 39.690 | 20.890 | 0.167 |
| Macholan2003 | 93 | Eptachori | Macholán et al. (2003) | Greece | 40.230 | 21.010 | 0 |
| Macholan2003 | 94 | Kastoria | Macholán et al. (2003) | Greece | 40.520 | 21.270 | 0 |
| Macholan2003 | 95 | Katerini | Macholán et al. (2003) | Greece | 40.270 | 22.500 | 0.222 |
| Macholan2003 | 96 | Nea Zoi | Macholán et al. (2003) | Greece | 40.810 | 22.120 | 0 |
| Macholan2003 | 97 | Tsakoi | Macholán et al. (2003) | Greece | 40.980 | 22.060 | 0.167 |

| | | | | | | | |
|---|---|---|---|---|---|---|---|
| Macholan2003 | 98 | Metalliko | Macholán et al. (2003) | Greece | 40.990 | 22.830 | 0.143 |
| Macholan2003 | 99 | Eukarpia | Macholán et al. (2003) | Greece | 40.810 | 22.890 | 0 |
| Macholan2003 | 100 | Lagadas | Macholán et al. (2003) | Greece | 40.750 | 23.070 | 0.037 |
| Macholan2003 | 101 | Thessaloniki | Macholán et al. (2003) | Greece | 40.640 | 22.940 | 0.333 |
| Macholan2003 | 102 | Lagadikia | Macholán et al. (2003) | Greece | 40.630 | 23.250 | 0.048 |
| Macholan2003 | 103 | Nea Moudania | Macholán et al. (2003) | Greece | 40.240 | 23.280 | 0.083 |
| Macholan2003 | 104 | Moustheni | Macholán et al. (2003) | Greece | 40.860 | 24.120 | 0.333 |
| Macholan2003 | 105 | Porto Lagos | Macholán et al. (2003) | Greece | 41.010 | 25.120 | 0.056 |
| Macholan2003 | 106 | Alexandroupoli | Macholán et al. (2003) | Greece | 40.850 | 25.870 | 0.222 |
| Macholan2003 | 107 | Theologos | Macholán et al. (2003) | Greece | 40.660 | 24.690 | 0.167 |
| Macholan2003 | 108 | Panagia | Macholán et al. (2003) | Greece | 40.730 | 24.730 | 0.333 |
| Macholan2003 | 109 | Kamariotissa | Macholán et al. (2003) | Greece | 40.480 | 25.470 | 0.25 |
| Jutland | | 16326 | This study | Denmark | 55.815 | 9.321 | 0.69 |
| Jutland | | 16239 | This study | Denmark | 55.784 | 9.156 | 0.67 |
| Jutland | | 16382 | This study | Denmark | 55.814 | 9.351 | 0.8 |
| Jutland | | 16408 | This study | Denmark | 55.832 | 9.318 | 0.81 |
| Jutland | | 16470 | This study | Denmark | 55.816 | 9.422 | 0.81 |
| Jutland | | 16383 | This study | Denmark | 55.832 | 9.318 | 0.81 |
| Jutland | | 16350 | This study | Denmark | 55.784 | 9.156 | 0.67 |
| Jutland | | 16320 | This study | Denmark | 55.965 | 9.729 | 0.8 |
| Jutland | | 16468 | This study | Denmark | 55.647 | 8.795 | 0.19 |
| Jutland | | 16490 | This study | Denmark | 55.604 | 9.779 | 0.14 |
| Jutland | | 632 | This study | Denmark | 56.672 | 9.807 | 1 |
| Jutland | | 1023 | This study | Denmark | 55.819 | 9.131 | 0.91 |
| Jutland | | 1024 | This study | Denmark | 55.819 | 9.131 | 0.91 |
| Jutland | | 16324 | This study | Denmark | 55.814 | 9.351 | 0.8 |
| Jutland | | 16424 | This study | Denmark | 55.779 | 9.415 | 0.91 |
| Jutland | | 16431 | This study | Denmark | 55.932 | 10.240 | 0.93 |
| Jutland | | 17023 | This study | Denmark | 55.949 | 9.688 | 0.87 |
| Jutland | | 17024 | This study | Denmark | 55.949 | 9.688 | 0.87 |
| Jutland | | 17013 | This study | Denmark | 56.125 | 10.038 | 0.96 |
| Jutland | | 16301 | This study | Denmark | 55.816 | 9.422 | 0.81 |
| Jutland | | 16403 | This study | Denmark | 55.791 | 9.067 | 0.64 |
| Jutland | | 16489 | This study | Denmark | 55.874 | 9.524 | 0.81 |
| Jutland | | 16423 | This study | Denmark | 55.900 | 9.326 | 0.63 |
| Jutland | | 686 | This study | Denmark | 56.669 | 9.889 | 1 |
| Jutland | | 16297 | This study | Denmark | 55.791 | 9.067 | 0.64 |
| Jutland | | 16440 | This study | Denmark | 55.841 | 9.340 | 0.78 |
| Jutland | | 16443 | This study | Denmark | 55.738 | 9.446 | 0.58 |
| Jutland | | 16471 | This study | Denmark | 55.816 | 9.422 | 0.81 |
| Jutland | | 755 | This study | Denmark | 55.535 | 9.256 | 0.06 |
| Jutland | | 757 | This study | Denmark | 55.535 | 9.256 | 0.06 |
| Jutland | | 753 | This study | Denmark | 55.535 | 9.256 | 0.06 |
| Jutland | | 1026 | This study | Denmark | 55.535 | 9.256 | 0.06 |
| Jutland | | 16474 | This study | Denmark | 55.575 | 9.503 | 0.14 |
| Jutland | | 16462 | This study | Denmark | 55.686 | 9.324 | 0.34 |
| Jutland | | 17000 | This study | Denmark | 55.490 | 9.256 | 0.05 |
| Jutland | | 16994 | This study | Denmark | 55.490 | 9.256 | 0.05 |
| Jutland | | 16410 | This study | Denmark | 55.728 | 9.417 | 0.47 |
| Jutland | | 16974 | This study | Denmark | 55.309 | 9.349 | 0.01 |
| Jutland | | 16496 | This study | Denmark | 55.591 | 9.154 | 0.21 |
| Jutland | | 16500 | This study | Denmark | 55.761 | 9.365 | 0.8 |
| Jutland | | 16307 | This study | Denmark | 55.829 | 9.466 | 0.76 |
| Jutland | | 16402 | This study | Denmark | 55.829 | 9.466 | 0.76 |
| Jutland | | 16445 | This study | Denmark | 55.591 | 9.154 | 0.21 |

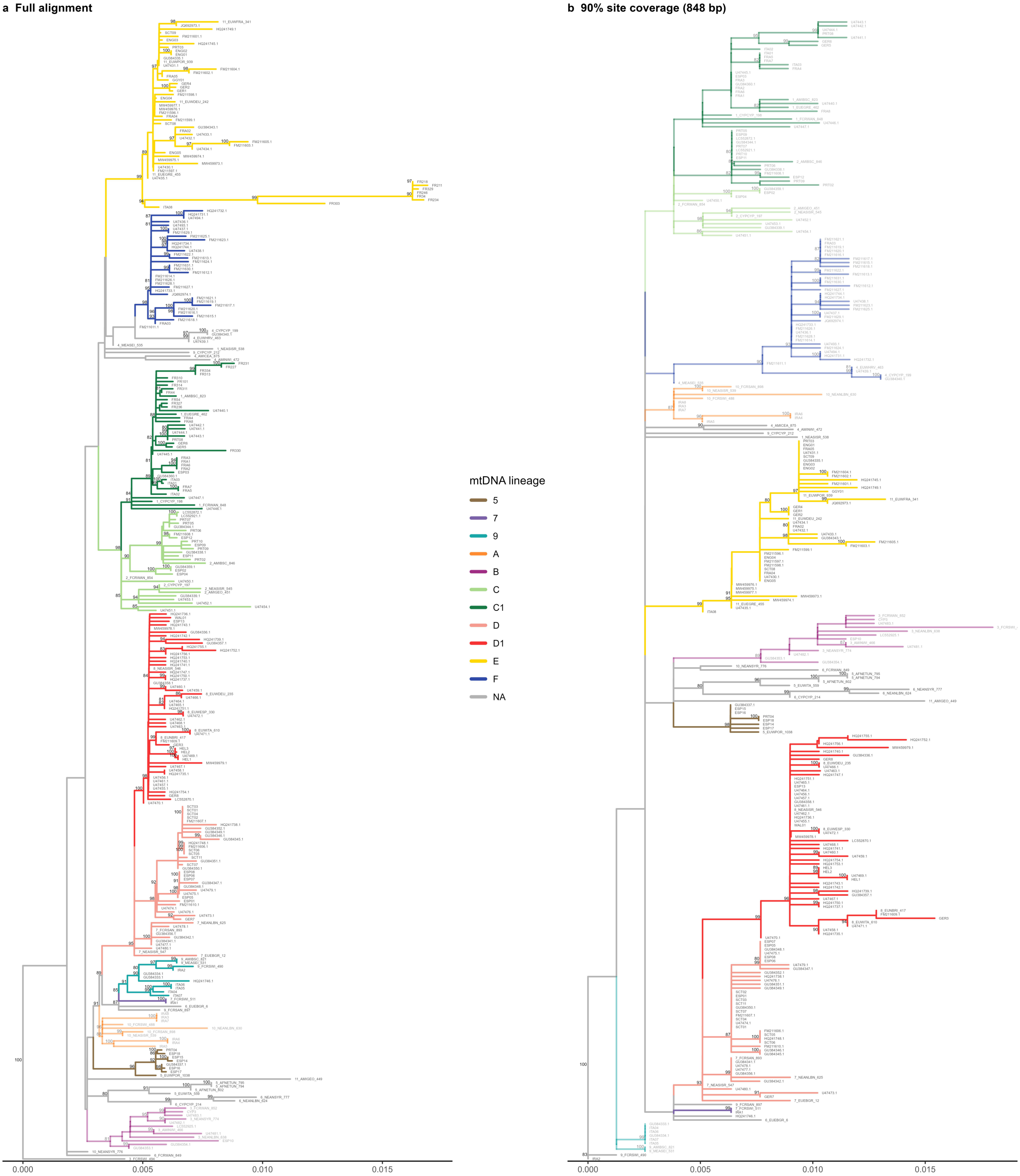


**Figure S1. Comparison of *Mus musculus domesticus* mitochondrial phylogenies inferred from full and reduced-coverage alignments.** Maximum-likelihood phylogenies of *Mus musculus domesticus* inferred from (a) the full mitochondrial alignment (N = 355) and (b) an alignment restricted to sites with ≥90% sequence coverage (848 bp; N = 335). Trees were rooted with *Mus spretus* (not shown). Branch colors indicate previously described mitochondrial haplogroups (A-F, including C1 and D1) and supported subclades associated with numeric haplogroups 5, 7, and 9. Color opacity reflects ultrafast bootstrap (UFBoot) support for the selected clade: solid colors indicate UFBoot ≥90%, whereas semi-transparent colors indicate UFBoot <90%. Numbers at internal nodes indicate UFBoot support ≥80%. Grey branches represent sequences outside the selected clade boundaries. Branch lengths represent substitutions per site.

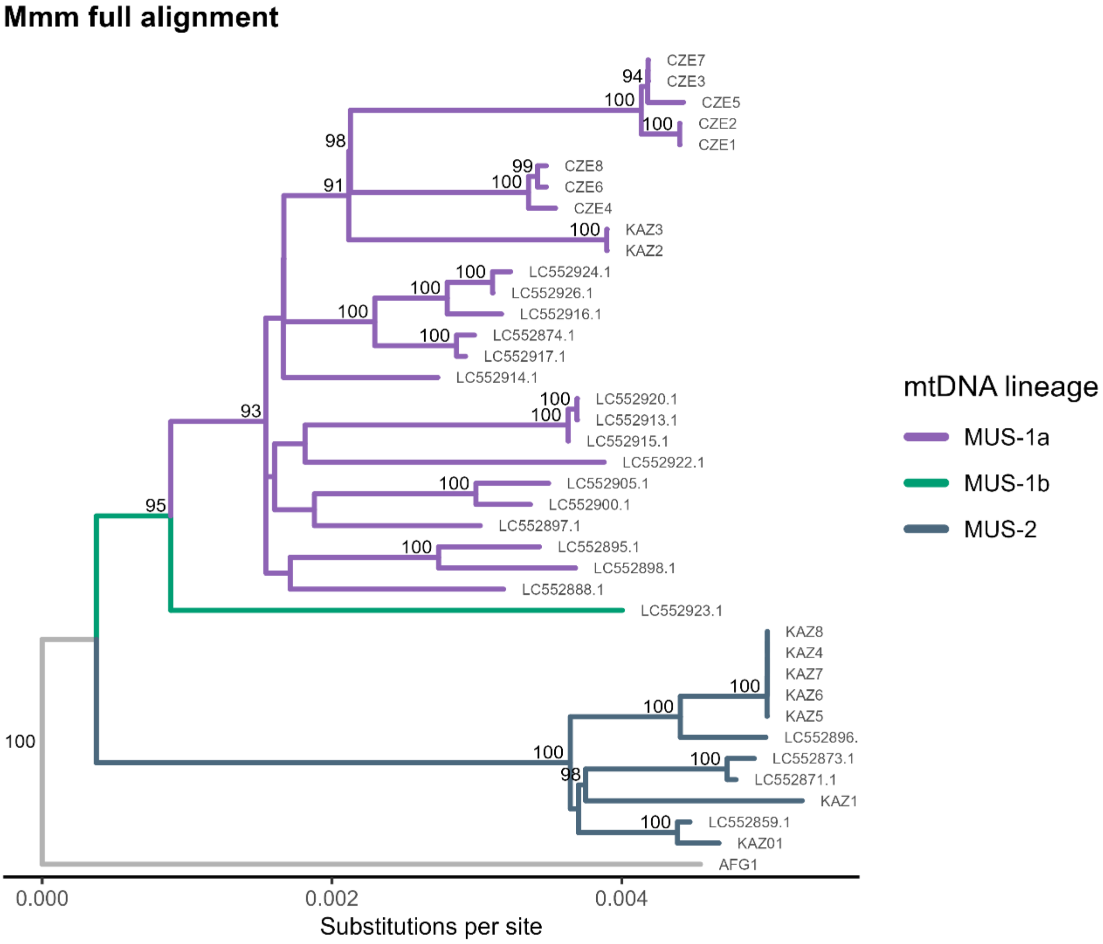


**Figure S2. Mus musculus musculus mitochondrial phylogeny inferred from full coverage alignment.** Maximum-likelihood phylogenies of *Mus musculus musculus* inferred from the full mitochondrial alignment (16,294 bp, N=39) rooted with *Mus spretus* (not shown). Branches are colored according to mitochondrial lineage assignments from Li et al. (2020). Node labels indicate ultrafast bootstrap support (UFBoot ≥90). Unassigned samples are in grey.

**Figure S3. Bayesian mitochondrial phylogeny and historical timeline of Mus musculus musculus.** Maximum clade credibility (MCC) tree reconstructed from 39 complete mitochondrial genomes under a constant-size coalescent model and a strict molecular clock of a) 0.23 substitutions/site/Myr and b) 0.11 substitutions/site/Myr. Colored bars identify major mitochondrial haplogroups. Node labels indicate median time to the most recent common ancestor (TMRCA, kya), with horizontal grey bars showing 95% highest posterior density (HPD) intervals. In a) shaded vertical bands indicate major climatic and historical periods. Dates are expressed in calendar years (BCE/CE) and/or thousands of years before present (BP, with 2000 CE as the reference year).

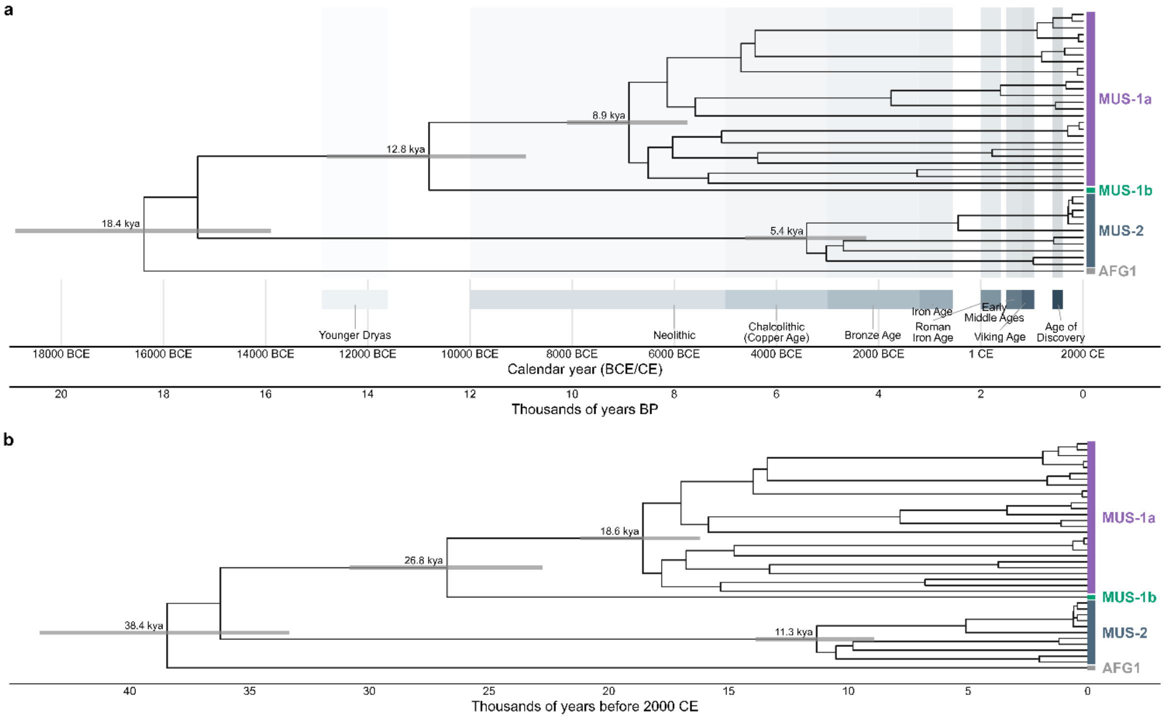

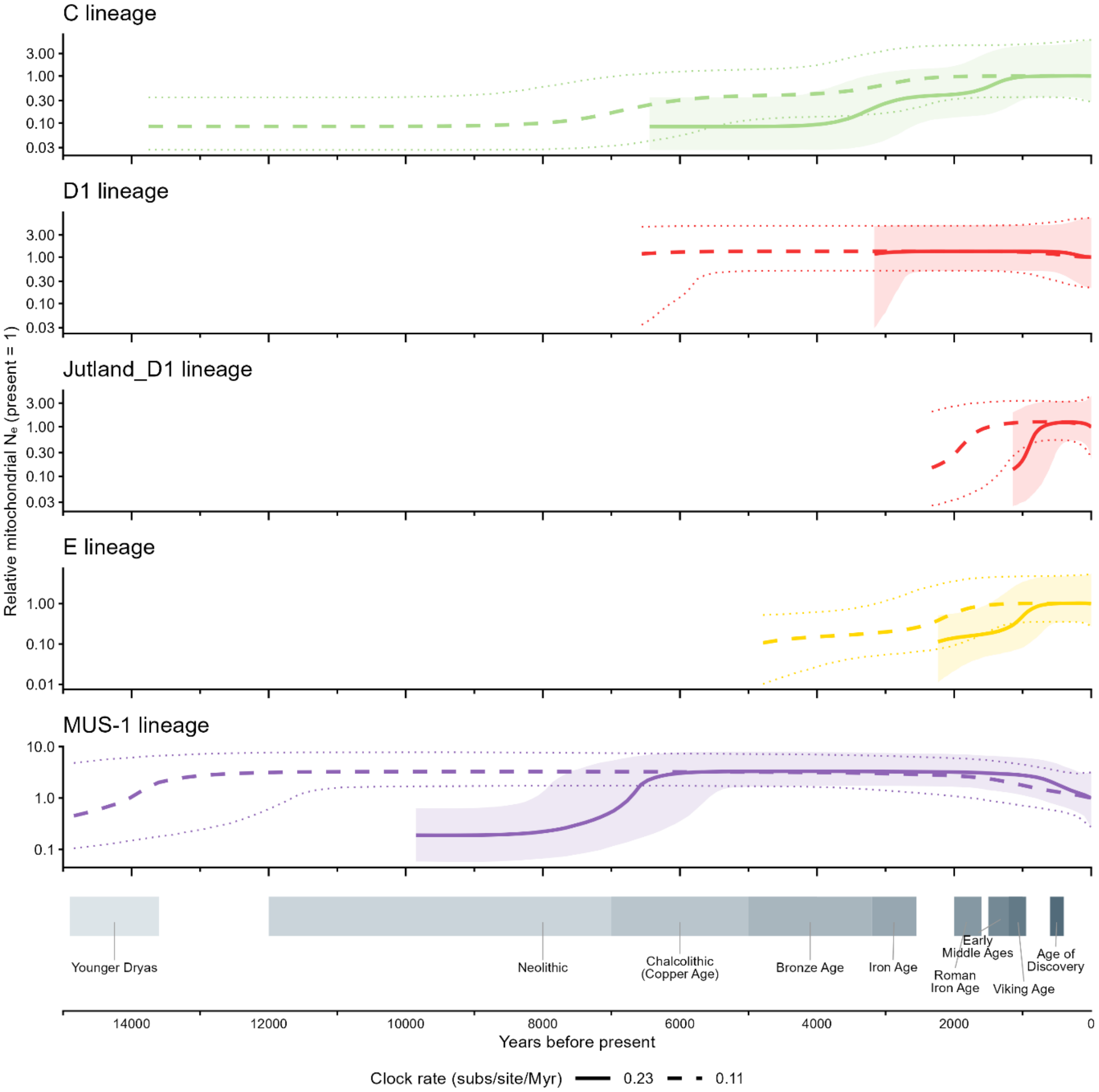


**Figure S4. Bayesian skyline reconstructions of mtDNA demographic histories for Mmd and Mmm lineages.** Changes in relative mitochondrial effective population size ($N_e$) inferred for Mmd lineages C, D1, E, and Mmm lineage MUS-1. Solid and dashed lines represent posterior median estimates under mitochondrial clock rates of 0.23 and 0.11 substitutions/site/Myr, respectively. Shaded regions indicate 95% highest posterior density (HPD) intervals for the 0.23 substitutions/site/Myr clock, while dotted lines indicate 95% HPD intervals for the 0.11 substitutions/site/Myr clock. Effective population sizes are normalized to their present-day median estimates ($N_e = 1$).
